# Cell-type transcriptional identity is weakly conserved across more than 500 million years of sponge evolution

**DOI:** 10.64898/2026.12.22.776130

**Authors:** Filippo Nicolini, Christopher Kay, Clifton Lewis, Maria Eleonora Rossi, Matthew Goulty, Ruman Khalid, Carlos Rivera Rivera, Ana Riesgo, Philip C. J. Donoghue, Jordi Solana, Vengamanaidu Modepalli, Davide Pisani, Roberto Feuda

**Affiliations:** Division of Genetics and Genome Biology, School of Biological and Biomedical Sciences, University of Leicester, Leicester, UK; School of Biological Sciences, University of Bristol, Bristol, UK; Centre for Chromosome Biology (CCB), School of Biological & Chemical Sciences, University of Galway, Galway, Ireland; Department of Biology, KU Leuven, Leuven, Belgium; Division of Cancer Sciences, University of Manchester, Manchester, UK; Department of Biodiversity and Evolutionary Biology, Museo Nacional de Ciencias Naturales (CSIC), Madrid, Spain; Living Systems Institute, University of Exeter, Exeter, UK. Department of Biosciences, University of Exeter, Exeter, UK; Department of Biological, Geological, and Environmental Sciences, University of Bologna, Bologna, Italy

**Keywords:** Archaeocytes, choanocytes, comparative genomics, Porifera, SAMap, sclerocytes, single-cell RNA-Seq

## Abstract

Tracing how animal cell types originate, diversify, and remain conserved over deep evolutionary timescales is key to understanding the emergence of metazoan cellular diversity. Sponges are one of the oldest animal phyla, with the four extant sponge lineages (Homoscleromorpha, Calcarea, Hexactinellida, and Demospongiae) having diverged in the Ediacaran. Despite this deep divergence, morphologically similar cell types, such as choanocytes, pinacocytes, archaeocytes and sclerocytes, are found across most sponge species. Yet whether these cell types share conserved transcriptional profiles remains unknown, as single-cell data are available only for Demospongiae. Here, we generated the first single-cell atlas for the calcarean sponge *Sycon ciliatum*, resolving its major cell types and performed a cross-species comparison with demosponge atlases, and performed a phylogenetic study of sponge gene-family evolution across 39 poriferan species. Cross-species mapping revealed weak transcriptional similarity between calcarean and demosponge cell types, and we identify extensive lineage-specific gene families turnover across Porifera. While the gene repertoires underlying cell types are broadly similar, we found the evolution of cell types to be governed by both rewiring of existing programmes and the addition of recently-duplicated paralogues. Our results suggest that sponge cell types diversified through extensive remodelling and redeployment of ancient molecular repertoires, providing a mechanism by which differentiated cellular functions can persist while their underlying genomic programmes change.

## Introduction

The evolution of cell types is a rapidly expanding field (**Marioni & Arendt, 2017; Tanay & Sebé-Pedrós, 2021; Pomaville et al., 2024**), and a central question is how tightly the homology and transcriptional profiles of cell types are linked. Two complementary scenarios can help address the issue. In the first, cell types are evolutionary units characterised by heritable regulatory programmes (**Arendt et al., 2016**), so that homologous cell types retain shared transcriptional signatures and their transcriptional similarity reflects their diversification from common ancestors (**Arendt et al., 2016**). In this view, cell-type innovation matches genomic innovation, for example through the emergence of new gene families and expanded regulatory repertoires (**Arendt, 2008; Arendt et al., 2016; Pomaville et al., 2024**). In the second, homologous cell types persist in function and morphology while their gene regulatory networks are progressively rewired, in a process resembling developmental systems drift, where homologous characters between taxa diverge in their morphogenetic and/or regulatory programmes (**True & Haag, 2001**). Both scenarios have gained support in recent years. For example, shifts in paralogue expression following gene duplication underpin cell diversification in vertebrates (**Tosches et al., 2018; Shafer et al., 2021; Chen et al., 2025**), whereas regulatory programmes can evolve at different rates among homologous cell types, even in closely related species (**Stolfi et al., 2014; Large et al., 2025**). However, the mechanisms underlying long-term cell-type evolution remain largely understudied, as much of the effort has been dedicated to lineages that diversified relatively recently, rather than changes over deeper evolutionary timescales (**Tarashansky et al., 2021; Rosen et al., 2024; Aleotti et al., 2025; Goulty et al., 2025; Large et al., 2025; Lewis et al., 2025**).

In this respect, sponges (phylum Porifera), which represent one of the earliest-diverging phyla of animals, are key to understanding the evolution of animal cell types and how cell-type identities are shaped over deep evolutionary time (**Simpson, 1984; Leys & Hill, 2012; Sogabe et al., 2016; Sebé-Pedrós et al., 2018; Musser et al., 2021; Ereskovsky et al., 2025; Leys et al., 2025**). Reflecting the long evolutionary history of the phylum, sponge cell types vary in how confidently their homology can be traced across the phylogeny. Choanocytes and pinacocytes are recognised in all lineages on the basis of conserved morphological and physiological features (**Simpson, 1984; Leys & Hill, 2012; Sebé-Pedrós et al., 2018; Funayama, 2018; Musser et al., 2021; Riesgo & Solana, 2021; Ereskovsky et al., 2025**), whereas the homology of other cell types remains uncertain. Archaeocytes, for instance, are extensively reported in Demospongiae, and similar amoeboid cells with unclear homology to archaeocytes occur in Hexactinellida and Homoscleromorpha; instead, archaeocyte-like cells appear completely absent from Calcarea (**Ereskovsky et al., 2025**). Similarly, considering that sclerocytes from different sponge classes use independently evolved biomineralisation toolkits to build spicules, these cell types are likely not homologues, despite sharing the same name (**Voigt et al., 2017; Leys, 2003; Maldonado et al., 2020; Francis et al., 2023; Santini et al., 2023; Shimizu et al., 2024; Rossi, Keating, et al., 2026; Rossi, Kenny, et al., 2026**). This scenario is further complicated by the high cell-state plasticity of sponges. For example, choanocytes and archaeocytes are both regarded as totipotent stem cells, given their ability to transdifferentiate into other cell types, including gametes (**Simpson, 1984; Leys & Hill, 2012; Funayama, 2018; Ereskovsky et al., 2025; Lorente-Sorolla & Riesgo, 2026**). Such flexibility in cell fate commitment likely underpins the striking regeneration abilities of sponges, and suggests that sponge cell types may be less discretely defined than those of other animals (**Funayama, 2018; Riesgo & Solana, 2021; Ereskovsky et al., 2025**). At present, it is also unclear to what extent the cell-type homology in sponges is reflected at their molecular level, as few comparative works exist (**Sebé-Pedrós et al., 2018; Musser et al., 2021**). In recent years, however, our understanding has been advanced by scRNA-seq comparative studies in two demosponge species, *Spongilla lacustris* and *Amphimedon queenslandica* (**Sebé-Pedrós et al., 2018; Musser et al., 2021**), which revealed both conserved and previously unknown cell types within the group. Yet no scRNA-seq data have been published for the other main sponge lineages, and no extensive analysis of gene family repertoires is available for Porifera. Therefore, phylum-wide inferences about cell-type evolution and its relationship to genomic change, are not possible. Since Calcarea and Demospongiae diverged in the Ediacaran (**Sperling et al., 2009; Dohrmann et al., 2017; Rossi, Keating, et al., 2026**), accumulating over half a billion years of independent evolutionary history, comparing their single-cell atlases would directly test whether sponge cell types have preserved their molecular identities or have substantially diverged across the earliest split in crown-group Porifera.

Here, we produced the first whole-body scRNA-seq atlas of the Calcarea sponge *Sycon ciliatum* and compared it with published scRNA-seq data from Demospongiae, to uncover both conserved and lineage-specific features of cell-type evolution. We framed these differences within a comparative phylogenomic framework spanning the taxonomic diversity of the phylum, to see how genomes and cell types in sponges have been shaped since their last common ancestor. To our best knowledge, this work represents the first attempt to link genome and cell evolutionary patterns over such a deep divergence time, and the first to do so in sponges.

## Results

### A single-cell atlas of *Sycon ciliatum* resolves its major cell types and a continuum of choanocyte-associated states

Adult *S. ciliatum* were mechanically dissociated and fixed using a modified ACME protocol (**García-Castro et al., 2021**), double stained with DRAQ5 and concanavalin A conjugated to Alexa Fluor 488, and FACS-sorted to isolate high-quality single cells prior to library preparation on the 10X Genomics Chromium platform (3′ v3.1 chemistry) across four biological replicates (**Figure 1A**; **Data S1–2**; **Table S1**; **Figure S1**). After quality filtering, the dataset comprised 14,406 cells across four sequencing libraries, with minimal doublet rates (**Figure S2**). Batch effects between libraries were corrected using Harmony-based integration (**Figure S2A–B**; **Table S2**; **Korsunsky et al., 2019**), with cell-cycle scoring showing no significant impact of the dataset variance before and after regression (**Figure S3**). Clustering of the integrated dataset resolved 33 transcriptionally distinct clusters, with variable numbers of shared markers (**Figure 1B–D**; **Figure S4**; **Data S3**). Cells from the four libraries are homogeneously distributed across most clusters with few exceptions, such as clusters 17, 24, and 27, which are composed almost entirely of cells from individual libraries (**Figure S2B–C**). Clusters 17, 24, and 27 were later annotated as oocytes and early embryos (see below), so their library specificity likely reflects differences in reproductive state among the sampled individuals rather than residual technical batch effects. Hereafter, we refer to cluster marker genes as to genes with log2FC > 1 and adjusted p < 0.05.

**Figure 1.**
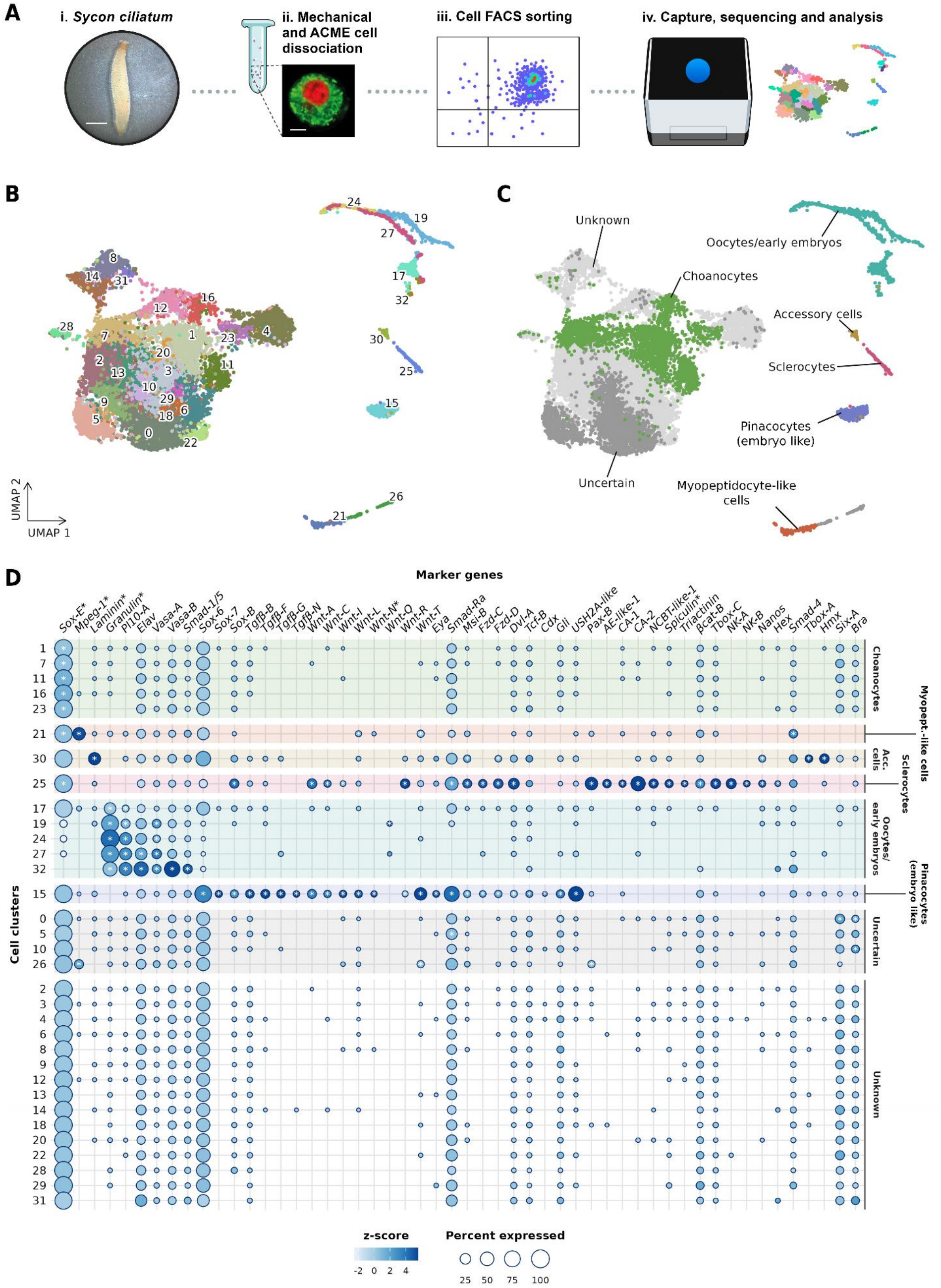
The annotated single-cell atlas of the calcarean sponge *Sycon ciliatum*. **(A)** Summary of the workflow used to isolate single cells from *Sycon ciliatum* and then generate the single-cell RNAseq dataset. **(i)** Adult specimens of *Sycon ciliatum* were used as input material: in the picture, the osculum is located on top, while the foot on the bottom (scale bar: 1 cm). **(ii–iii)** Single cells were isolated using a combination of mechanical and ACME dissociation. They were subsequently stained with DRAQ5 (nuclei; red) and concanavalin-A (cytoplasm; green) to check their quality and FACS sorting (scale bar: 2 μm). **(iv)** Capture was performed on a 10X Genomics Chromium machine. **(B)** UMAP projection of the four integrated single-cell RNAseq libraries, with cells color coded by clusters. Cluster numbers are reported. **(C)** UMAP projection of the four integrated single-cell RNAseq libraries, with cells color coded by major cell types. **(D)** Transcription levels of known *S. ciliatum* marker genes. Cell clusters are divided into major cell types as in panel C. Asterisks within dots indicate genes that are differentially transcribed (adjusted *p* < 0.05) as per Seurat’s ‘FindAllMarkers’ function. Asterisks next to gene names (*Sox-E*, *Mpeg-1*, *Laminin*, *Granulin*, *Wnt-N*, *Spiculin*) indicate markers assessed with mRNA *in situ* HCR (Figure 2). Gene IDs can be found in **Table S3**.

Using a conservative annotation strategy based on the transcriptional information available for *S. ciliatum* (**Table S3**; **Fortunato et al., 2012; Fortunato, Adamski, et al., 2014; Fortunato, Leininger, et al., 2014; Leininger et al., 2014; Voigt et al., 2017**) we annotated: clusters 1, 7, 11, 16, and 23, as choanocytes, based on the expression of *Sox-E* (**Fortunato et al., 2012**); clusters 17, 19, 24, 27 and 32 as oocytes/early embryos, based on the transcription of markers such as *Pl10-A*, *Vasa-A*, and *Vasa-B* (**Leininger et al., 2014**); cluster 15 as pinacocytes based on the transcription of markers such as *USH2A*-like (**Pan et al., 2026**), but also with a possible component of embryo-like cells, based on the expression of *Sox-B*, *Tgfβ-F*, *Wnt-N*, and *Eya* (embryo specific markers; **Fortunato et al., 2012; Fortunato, Leininger, et al., 2014; Leininger et al., 2014**); cluster 25 as sclerocytes, based on the markers *Spiculin*, *Triactinin*, *AE-like*, *CA-1*, and *CA-2* (**Voigt et al., 2017**); cluster 30 as accessory cells, based on the marker *Tbox-A* (**Figure 1D**, **Table S4**; **Leininger et al., 2014**). To confirm inferred identities, each annotated major cell-type was then validated through HCR of highly transcribed gene markers on adult sponge tissues (**Figure 1D**; **Figure 2**; **Figure S5**).

**Figure 2.**
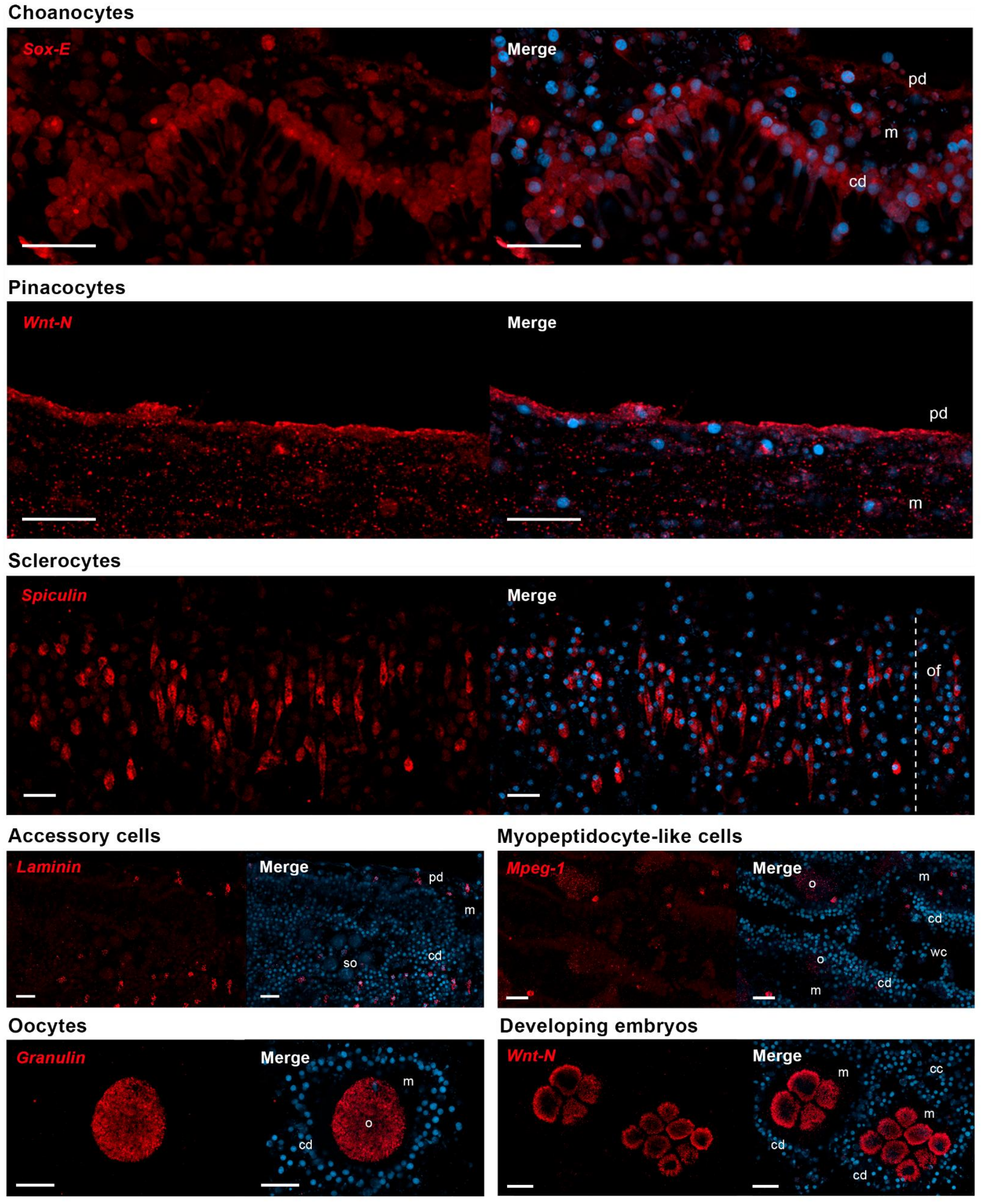
HCR validation of *Sycon ciliatum* major cell types. Confocal images showing major cell types as marked by selected genes. Genes are shown in red and DAPI is shown in blue. All images are maximum projections of confocal z-stacks, except for those of sclerocytes that are single optical planes. HCR probe set specifications can be found in **Table S10**. Scale bars: 20 µm. Legend: cd, choanoderm; m, mesoglea; o, oocyte; of, oscular fringe; pd, pinacoderm; so, small oocyte; wc, water canal. Expression data for assessed genes can be found in Figure 1D.

Our analysis identified four clusters (cluster 0, 5, 10, and 26; named “uncertain”) with low expression of known markers, and fifteen clusters with unknown identity. Both groups appear to be poorly differentiated from each other as well as from choanocytes, when considering upregulated markers (**Figure S6**). We refer to this collection of cell clusters (choanocytes + uncertain + unknown) as the ‘low-resolution group’. Because highly variable gene selection and dimensionality reduction on the full dataset are dominated by the most transcriptionally distinct populations, subtle structure among less distinct cells can be masked. To test whether this was the case, we reclustered the low-resolution group independently, recomputing highly variable genes, principal components, and the neighbourhood graph. Even so, these cells did not partition into clusters with more distinct marker genes (**Figure S6**). This indicates that clusters in the low-resolution group may intrinsically lack discrete transcriptional signatures (see below), consistent with the cells representing continuous or transitional states, or cell types that cannot be separated at the current sequencing depth. This aligns with choanocytes in *S. ciliatum* being known to be highly plastic cell types (as they have the capacity to de-differentiate and commit to other cell fates, including gametes (**Funayama, 2018; Ereskovsky et al., 2025; Lorente-Sorolla & Riesgo, 2026**) and with a great diversity of functions and differentiation trajectories (e.g., see **Gatenby & Goodrich, 1920; Eerkes-Medrano & Leys, 2006; Ereskovsky, 2010**). To test this hypothesis, we performed an RNA velocity analysis (**Figure 3C**). Cells of the low-resolution group show high velocity length (which reflects a large magnitude of predicted transcriptional change) and high velocity confidence (which indicate that each cell’s velocity vector is consistent with those of its neighbours; **Gorin et al., 2022**). Together, these features suggest that the low-resolution group is composed of cells undergoing active transcriptional change along coherent developmental trajectories, consistent with dynamic transcriptional states, potentially including undifferentiated or differentiating cells, which may contribute to their limited transcriptional separation. In contrast, cells annotated as oocytes and early embryos (clusters 17, 19, 24, 27, and 32) show low velocity length and confidence (**Figure 3D**), suggesting largely static transcriptional profiles. Although this may partly reflect less reliable velocity estimates for these populations, it is also expected biologically: oocytes and cleaving embryos rely predominantly on stored maternal transcripts, which are already spliced, and zygotic transcription is minimal before zygotic genome activation. Importantly, the lack of known markers to distinguish subpopulation of cells in the low-resolution group does not imply that these clusters lack distinctive molecular features. Indeed, several show high expression of genes with unknown identity (**Figure S6**), therefore with a potentially sponge-specific function. Whether such expression patterns reflect specialised choanocyte subpopulations, distinct cell states or other previously uncharacterised cell types remains unclear. Nevertheless, these observations highlight the importance of further investigating the characteristic of the low-resolution group and of *S. ciliatum* cell types, to fully unravel their biological function.

**Figure 3.**
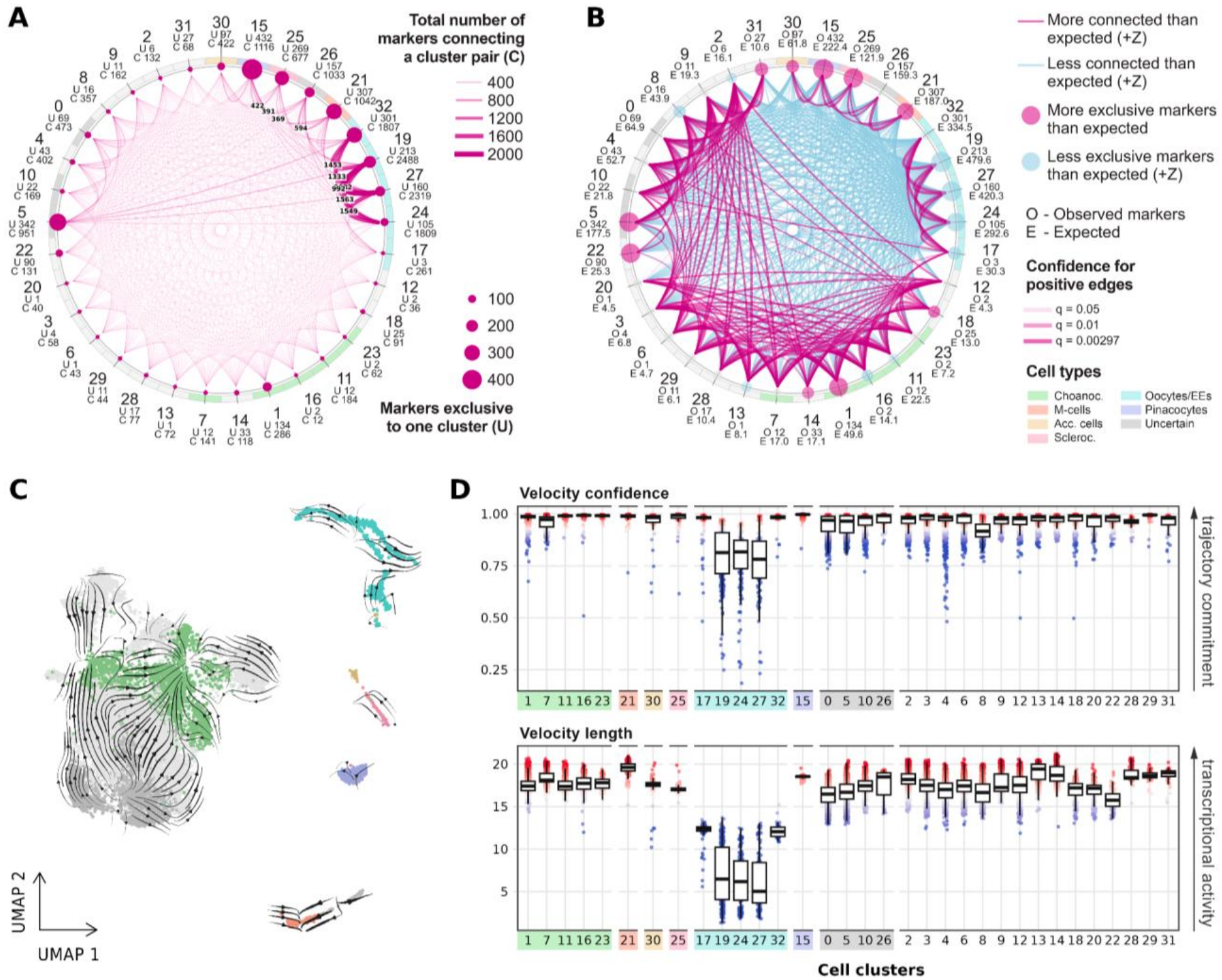
Molecular diversity of *Sycon ciliatum* cell clusters. **(A)** Patterns of marker co-expression in *Sycon ciliatum*. Marker genes were plotted to their clusters of expression, markers uniquely expressed (U) to a cluster contribute to the circle near the cell cluster label. Markers expressed to more than one cell-type are shown by edges connecting cell clusters. For example a marker expressed in clusters 3, 5 and 6 would contribute 1 to the edge linking clusters 3-6, 3-5, 5-6, the summed weight “C” is shown for each cluster, specific edge weights are picked out numerically. **(B)** Cell clusters which have more markers have proportionately larger connected edge weights, when this is corrected against permutations of similarly sized and expression breadth networks connections above and below expectation can be plotted as z scores. This clarifies the relationships of obvious cluster pairings in A, and highlights cluster sharing networks in cell types with few markers. **(C)** RNA velocity inference showing the developmental trajectories embedded onto the UMAP projection as found in Figure 1C. **(D)** Distributions of velocity confidence (i.e., how consistently a cell’s velocity vector aligns with those of its neighbors; top plot) and length (i.e., the magnitude of cells’ transcriptional change; bottom plot) scores per cell cluster. Color gradients of points have been computed on the basis of the 5% and 95% percentile of each dataset (blue and red, respectively), following the scvelo.pl.scatter function (‘perc flag’). *S. ciliatum* clusters in all panels are color-coded as in Figure 1C**–D**. Choanoc.: choanocytes; M-cells: myopeptidocyte-like cells; Acc. cells: accessory cells; Scleroc.: sclerocytes; Oocytes/EEs: oocytes/early embryos.

Further support for our annotation of major cell groups comes from gene co-expression modules identified with hdWGCNA (**Figure S7**; **Morabito et al., 2023**). Module 5 comprises genes enriched for meiotic processes, development, cell migration, and actin filament organization, and is associated with cell clusters annotated as oocytes and early embryos (clusters 17, 19, 24, 27, and 32; **Data S4**); Module 4 comprises genes enriched for mineralized tissue development, pH regulation, and ion transmembrane transport, and is accordingly associated with sclerocytes (cluster 25); notably, modules 1 and 2 are instead associated with the broader cell-type of choanocytes and are transcribed mainly in clusters of the low-resolution group, showing GO terms enriched for collagen metabolism, cell membrane organization and epithelium development. This suggests that, although these cells cannot be resolved into discrete types, they share a choanocyte-like transcriptional programme, consistent with their interpretation as cells differentiating along the choanocyte lineage.

Taken together, these analyses show that our atlas resolves some of the major cell types of *S. ciliatum* (choanocytes, pinacocytes, sclerocytes, accessory cells, oocytes and developing embryos), in agreement with a cell-type classification supported by known marker genes, HCR validation, and independent co-expression modules (**Table S4**). At the same time, the presence of a substantial fraction of cells from the low-resolution group that could not be separated into discrete types—even when analysed in isolation—may reflect sponge biology, rather than a technical limitation. Based on the transcriptional programmes, the developmental trajectories, and the known plasticity of choanocytes, we propose that the low-resolution group represents a continuum of choanocyte-associated transitional states, and that a large part of the *S. ciliatum* body is maintained in a dynamic, rather than terminally differentiated, cellular state.

### *Sycon ciliatum* cell clusters are defined by differing combinations of unique and shared marker genes

To assess differences in the transcriptional identity of cell clusters in *S. ciliatum*, we compared the numbers of unique and shared marker genes across clusters (**Figure 3A–B**). Unique markers were defined as genes expressed in only one cluster, while shared markers were expressed in two or more clusters. Overall, the number of shared markers is high and exceeds the number of markers restricted to individual clusters. Myopeptidocyte-like cells (cluster 21; identified through a SAMap integration with other single-cell sponge atlases [see below]) are among the cell types with the largest repertoires of both cluster-specific and shared marker genes (307 unique and 1042 shared), while choanocytes (including the low-resolution group) have more modest repertoires (with around 450 marker genes), with very few cluster-exclusive markers.

The numbers of shared and cluster-specific marker genes are positively correlated across clusters (Pearson r = 0.67, *p* < 0.001; Spearman ρ = 0.83, *p* < 0.001), with the Pearson correlation increasing to r = 0.91 when embryo-associated clusters were excluded (**Data S5**). Several clusters deviated significantly from this pattern (**Figure 3B**) by containing either more or fewer cluster-specific markers than expected. Clusters with an excess of cluster-specific markers included cluster 15 (pinacocytes), cluster 21 (myopeptidocyte-like cells), cluster 25 (sclerocytes) and cluster 30 (accessory cells). Conversely, clusters with fewer cluster-specific markers than expected included all embryo-associated clusters (17, 19, 24, 27 and 32) and clusters from the low-resolution group.

However, differences in marker repertoire size may themselves influence the extent of marker sharing among clusters, as clusters with larger repertoires have more opportunities to share markers with other clusters. To account for this, we compared the observed marker-sharing networks with randomised networks that preserved both the number of markers associated with each cluster and the number of clusters associated with each marker gene. This allowed us to assess whether the observed connectivity patterns could be explained by differences in marker repertoire size and breadth, or whether particular pairs of clusters shared more or fewer markers than expected given these properties (**Figure 3B**). We found substantial deviations from random expectations, with 163 of 528 pairwise cluster connections showing greater marker sharing than expected and 241 showing less (BH *q* < 0.05). All pairwise connections among embryo-associated clusters showed significantly greater marker sharing than expected. Despite their relatively small repertoires of cluster-specific markers and extensive marker sharing with one another, these clusters nevertheless resolved as distinguishable transcriptional states.

### Cross-species cell-type mapping reveals weak transcriptional conservation among sponge cell types

To investigate the relationships between *S. ciliatum* cell types and those of other sponges, we compared *S. ciliatum* clusters with published cell atlases of two Demospongiae, *Spongilla lacustris* (**Musser et al., 2021**) and *Amphimedon queenslandica* (**Sebé-Pedrós, Chomsky, et al., 2018**), using SAMap (**Figure S8–9**; **Tarashansky et al., 2021**). Since the original *S. lacustris* single-cell atlas was computed on a de-novo transcriptome assembly (**Musser et al., 2021**), we remapped it to the recently published chromosome-scale genome assembly (**Figure S8**; **Leys et al., 2025**). SAMap aligns cells across species based on the expression of homologous genes, including paralogues, and summarises these cell-level matches using scores (ranging between 0 and 1) calculated on a defined cell grouping. High mapping scores indicate similar transcriptional profiles, which may be a proxy of cell-type homology. Despite mapping scores being generally low (**Figure 4A**; **Table S4**), we identified some closely aligning clusters between *S. ciliatum* and Demospongiae. Most of the S. ciliatum clusters (0 to 14, 16, 19, 24, 27, and 32; that is, choanocytes and oocytes/early embryos) map to demosponge archaeocytes and/or choanocytes, suggesting a shared transcriptional program among these cell types. Genes linking these cell types are related to pluripotency, morphogenesis and stem-related characteristics (**Data S4**). Similarly, cell clusters with undetermined identity, map to demosponge archaeocytes and/or choanocytes, with similar gene enrichment profiles (**Data S4**). *S. ciliatum* cluster 25, annotated as sclerocytes, map to *S. lacustris* pinacocytes rather than sclerocytes, reflecting the independent evolution of biomineralisation in the two lineages and the presence of different biomineralisation molecular toolkits (**Leys, 2003; Voigt et al., 2017; Maldonado et al., 2020; Francis et al., 2023; Santini et al., 2023; Shimizu et al., 2024; Rossi, Keating, et al., 2026; Rossi, Kenny, et al., 2026**). Similarly, *S. ciliatum* cluster 15, annotated as pinacocytes (with a component of embryo-like signature) map strongly to *A. queenslandica* pinacocytes and *S. lacustris* metabolocytes, while clusters 21 and 28 map to uncharacterised *S. lacustris* clusters.

**Figure 4.**
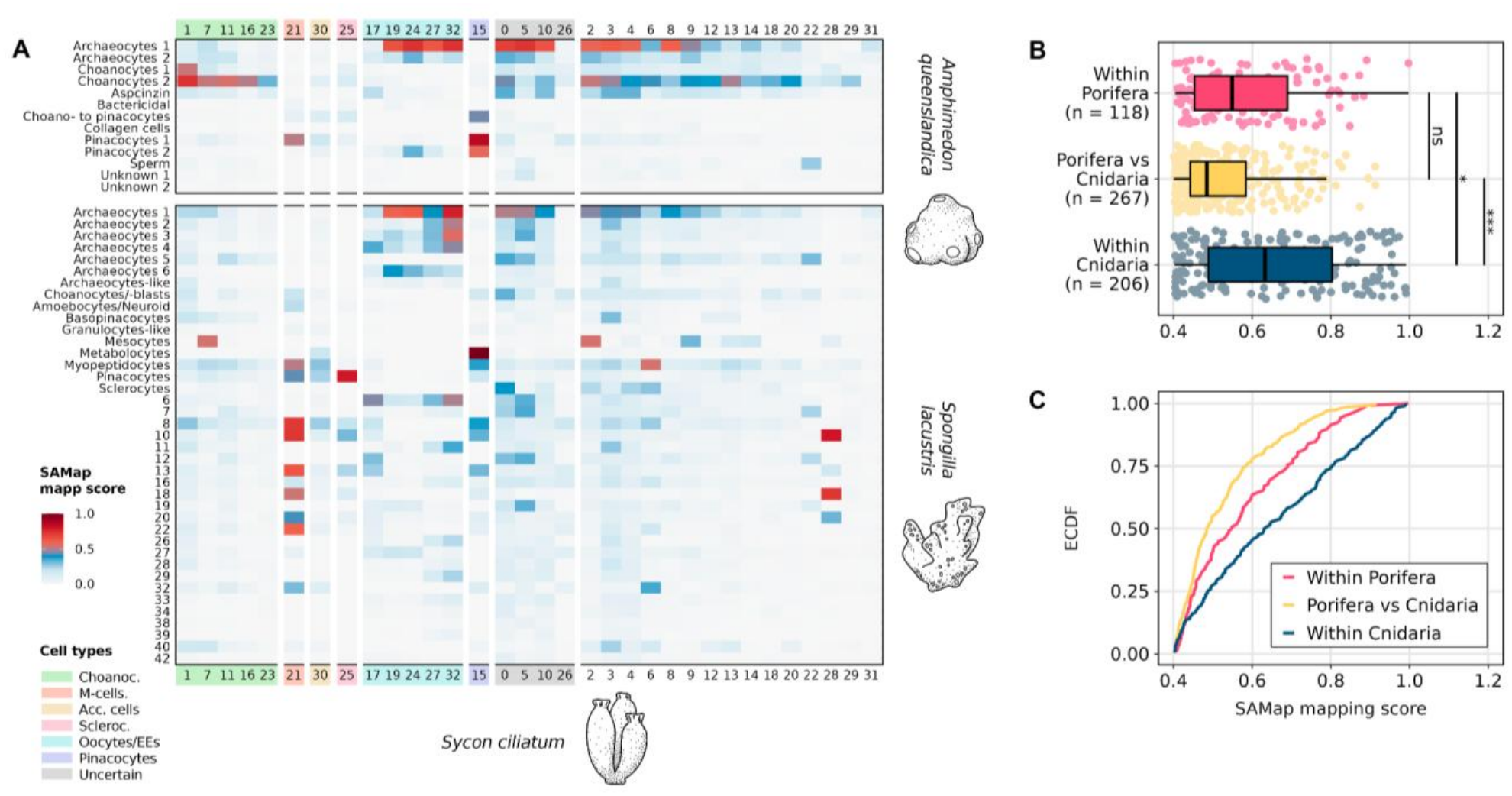
*Sycon ciliatum* cell cluster similarity with Demospongiae. **(A)** SAMap mapping statistics between the Calcarea *Sycon ciliatum* single-cell atlas (this work) and the Demospongiae *Spongilla lacustris* (**Musser et al., 2021**) and *Amphimedon queenslandica* (**Sebé-Pedrós et al., 2018**). The single-cell atlas of *S. lacustris* has been recomputed by mapping reads to the newly released reference genome (**Leys et al., 2025**; see main text). Cell cluster identity for demosponges was assessed based on published datasets and marker genes. Mapping scores were computed on Seurat clusters. *S. ciliatum* clusters are ordered and color-coded as in Figure 1C**–D**. Choanoc.: choanocytes; M-cells: myopeptidocyte-like cells; Acc. cells: accessory cells; Scleroc.: sclerocytes; Oocytes/EEs: oocytes/early embryos. **(B)** Number of SAMap mapping pairs when integrating single-cell datasets of Porifera (*S. ciliatum*, *S. lacustris*, and *A. queenslandica*), of Cnidaria (*Hydra vulgaris* [**Siebert et al., 2019**], *Nematostella vectensis* [**Sebé-Pedrós et al., 2018**], *Stylophora pistillata* [**Levy et al., 2021**], and *Xenia* sp. [**Hu et al., 2020**]) and of both Porifera and Cnidaria. Significance levels with false-discovery rate correction of *p*-values are reported as follows: *p* ≥ 0.01: ‘ns’; *p* < 0.01: ‘*’; *p* < 0.0001: ‘***’. **(C)** Empirical cumulative distribution function (ECDF) of SAMap mapping scores for the three groups as in panel B. Mapping scores in panels B and C were computed on the Leiden clusters as returned by SAMap on the integrated manifold, in order to avoid a-priori assumptions on cell cluster identities. Scores less than 0.4 were filtered out.

Overall, the distributions of mapping scores (> 0.4) do not differ significantly among the three species pairs (mixed-effects model, *p* > 0.05; **Figure S10**). Notably, scores between the two Demospongiae are no higher than those between either Demospongiae and *S. ciliatum*, suggesting that sponge cell types are intrinsically difficult to match across species. This may reflect genuine divergence of cell-type expression programmes, potentially associated with the deep evolutionary divergence among these lineages and extensive lineage-specific gene family expansions, as well as technical differences between datasets (e.g., MARS-seq for *A. queenslandica* versus droplet-based methods for *S. lacustris* and *S. ciliatum*). To test whether divergence time alone explains this pattern, we compared the sponge mapping scores with those among four cnidarian single-cell atlases, namely *Hydra vulgaris* (**Siebert et al., 2019**), *Nematostella vectensis* (**Sebé-Pedrós, Saudemont, et al., 2018**), *Stylophora pistillata* (**Levy et al., 2021**), and *Xenia* sp. (**Hu et al., 2020**). These include lineages that diverged over a comparable timescale to that of sponges (i.e., over half a billion years for Medusozoa and Anthozoa; [**Park et al., 2012; McFadden et al., 2021; Rossi, Keating, et al., 2026**]). After integrating all the datasets into a single SAMap manifold, we found that mapping scores are significantly higher within Cnidaria than both within Porifera (mixed-effects model, BH-adjusted *p* = 0.0086; two-sample Kolmogorov–Smirnov test on ECDFs, *p* = 0.002) and between the two phyla (mixed-effects model, BH-adjusted *p* < 0.001; two-sample Kolmogorov-Smirnov test on ECDFs, *p* < 0.001; **Table S**). In contrast, mapping scores within Porifera do not differ significantly from those between the phyla (**Figure 4B–C**). Thus, despite comparable clade ages, cnidarian cell types are transcriptionally more similar to each other than sponge cell types are, with cell types from different sponge classes being, on average, no more similar to each other than to those of cnidarians.

### Extensive lineage-specific gene family turnover shaped sponge genome evolution

One possible explanation for the low transcriptional similarity among sponge cell types is extensive lineage-specific rewiring of gene content and regulatory networks, which would reduce the pool of shared homologous genes available for cross-species comparison. To explore this possibility, we reconstructed gene-family gains, losses and duplications of gene families across 116 opisthokont species, including 39 poriferan high quality genomes and 7 non-metazoan opisthokont outgroups. We first inferred a species phylogeny from conserved BUSCO orthologues (**Waterhouse et al., 2018**) using a concatenated ML approach implemented in IQ-TREE 3 (**Wong et al., 2026**). This species tree provided the phylogenetic framework for two complementary ancestral gene-family reconstruction approaches: Count (**Csűrös, 2026**), which estimates ancestral gene family content from the number of gene copies per species under a phylogenetic birth–death model; and AleRax (**Morel et al., 2024**), reconciles gene trees with the species tree. Both approaches were used to infer ancestral gene-family repertoires across the sampled evolutionary lineages, but because the two methods rely on different information and are affected by different sources of error (gene copy counts versus gene tree reconstruction), we focused on patterns supported by both. We independently estimated the gene family repertoire of the Last Metazoan Common Ancestor (LMCA) at 6,177 families with Count and 7,905 with AleRax (**Figure 5**; **Table S6**). These estimates fall within the range reported by previous studies (6,331 as per **Paps and Holland 2018**; 7,000–8,000 as per **Simakov and Kawashima 2017**; and 8,418 as per **Richter et al., 2018**). Both methods inferred a substantially smaller repertoire for the common ancestor of metazoans and choanoflagellates (Count, 4,105; AleRax, 4,490), corresponding to a substantial gene family gain along the metazoan stem, consistent with previous estimates of substantial gene family gains for this branch (1,944 as per **Richter et al., 2018**). In contrast, comparatively little change was inferred between LMCA and the Last Poriferan Common Ancestor (LPCA; Count: 6,581 gene families, with a net gain of 404; AleRax: 8,506, with a net gain of 601).

**Figure 5.**
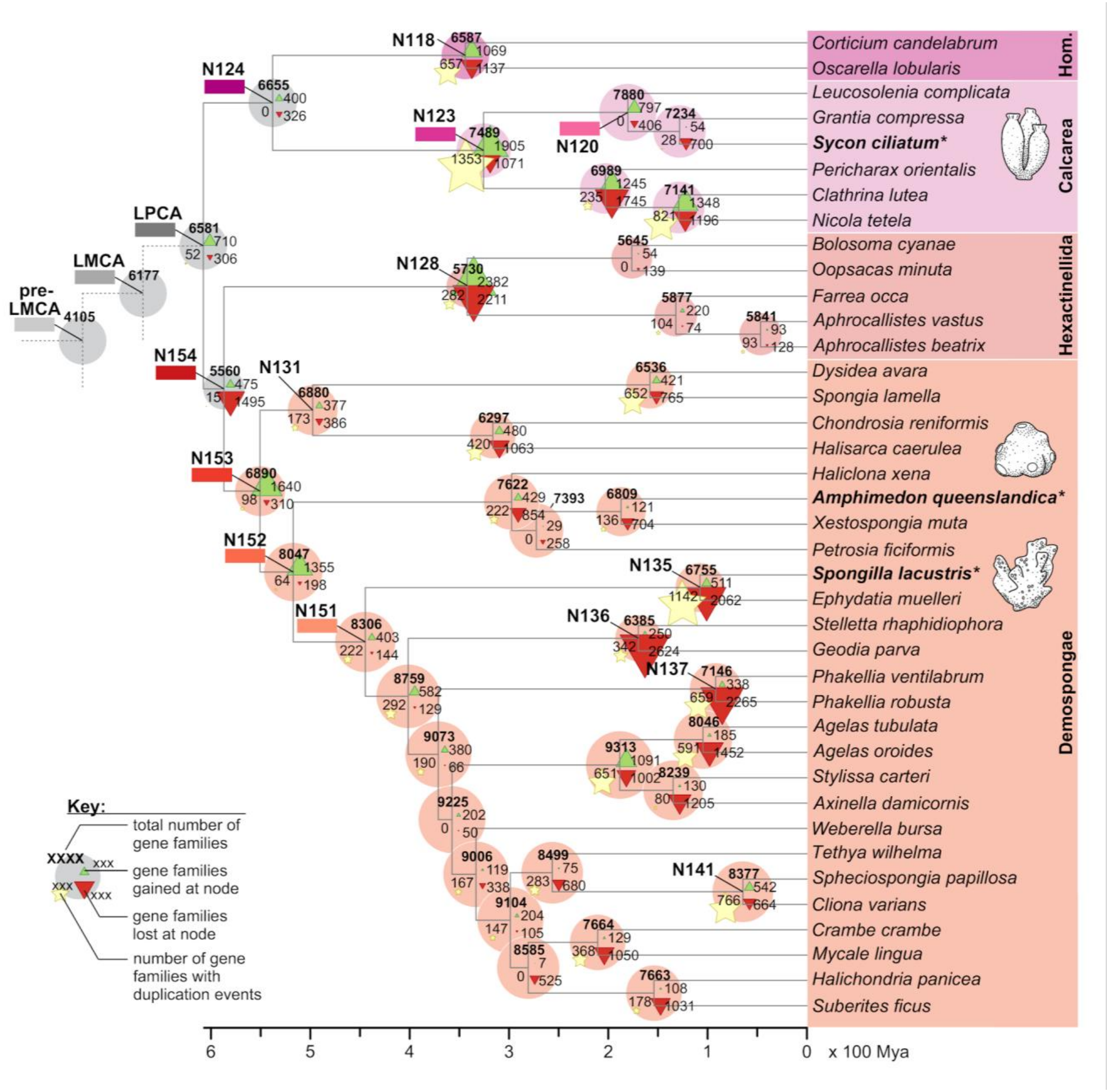
Ancestral gene family repertoire evolution across Porifera. Phylogram showing reconstructed ancestral gene family repertoires across Porifera. Ancestral repertoire size is represented by scaled circles, with the inferred number of gene families shown in bold. Gene family losses and gains along each branch are represented by scaled red and green triangles, respectively, while size scaled stars indicate the number of gene families undergoing duplication events. Substantial gene family turnover is inferred along branches leading to Homoscleromorpha, Calcarea and Hexactinellida, whereas the branch leading to the last common ancestor of Demospongiae is characterised by substantial net gene family gain. Ancestral states are plotted against a common timescale in hundred of millions of years (x100 Ma). Branch-length-normalised rates of gene family gain and loss are presented in **Figure S11**. Species with a single cell atlas that have been analysed in this work are marked with an asterisk.

Within Porifera (**Figure 5**; **Table S6**), the branch leading to the common ancestor of Demospongiae and Hexactinellida (N154; **Figure 5**; **Table S6**) exhibits the second highest inferred rate of gene family loss among the internal branches examined (Count: 1,495; AleRax: 1,489; branch-length normalised rates shown in **Figure S11**). In contrast, the branch leading to the common ancestor of Homoscleromorpha and Calcarea (N124; **Figure 5**; **Table S6**) exhibits substantially fewer loss events under Count (326; corresponding to a rate close to the poriferan average), but a higher number under AleRax (1,125). The descendant branches leading to the homoscleromorph (N118; **Figure 5**; **Table S6**) and calcarean (N123; **Figure 5**; **Table S6**) last common ancestors are characterised by substantial gene family loss by both methods (Count: 1,071 and 1,137; AleRax: 1,190 and 1,962, respectively), and considerable gene family gain (Count: 1,905 and 1,069, respectively; AleRax: 1,081 for the calcarean lineage). As a consequence of this turnover, both methods inferred that the calcarean last common ancestor possesses a larger homology group repertoire than LPCA (Count: 7,489; AleRax: 7,661), while the homoscleromorph last common ancestor underwent comparatively little net change. Both methods inferred a high rate of gene duplication in the Calcarea last common ancestor, (Count: 1,352; AleRax: 1,362), and modest duplication in the homoscleromorph last common ancestor under Count (657).

The branch leading to the last common ancestor of Hexactinellida is characterised by a substantial gene family turnover, with both extensive gene family loss (N128; Count: 2,211; AleRax: 3,246; **Figure 5**; **Table S6**) and considerable gene family gain (Count: 2,382; AleRax: 1,543). Despite this innovation, both methods inferred that the hexactinellid common ancestor possessed a smaller gene family repertoire than LPCA (Count: 5,731; AleRax: 5,666). This pattern is consistent with previous reports of genome reduction accompanied by the emergence of hexactinellid-specific gene families (**Santini et al., 2023**). Following this period of genomic change, subsequent evolution within crown Hexactinellida was characterised by comparatively low rates of homology group gain and loss.

The branch leading to the last common ancestor of Demospongiae (N153; **Figure 5**; **Table S6**) is unique among the nodes leading to major sponge lineage crown groups, as it is characterized by substantial net gene family gain (Count: 1,640; AleRax: 1,226). Accordingly, when the number of gene families gained along this branch is considered against its time-resolved length, this branch has the highest rate of gene family gain in our phylogeny. These gains lead to the demosponge ancestral gene family repertoire size to be similar in size to that of the last poriferan ancestor. Within Demospongiae, the node uniting Verongimorpha and Keratosa (N131; **Figure 5**; **Table S6**) shows a modest gain of gene families, while the node uniting Haplosclerida to other Demospongiae (N152; **Figure 5**; **Table S6**) show higher numbers (Count: 1,355; AleRax: 1,155). However, demosponge gene family repertoires are not static: on one hand, substantial gene family loss is found in several descendant lineages, such as Tetractinellida (N136; Count: 2,624; AleRax: 2955; **Figure 5**; **Table S6**), Bubarida (N137; Count: 2,265; AleRax: 2631; **Figure 5**; **Table S6**), and Spongillida (N135; Count: 2,062; AleRax: 2,607; **Figure 5**; **Table S6**); and on the other hand, gene duplications as measured by Count, while being modest on the internal nodes within demosponge backbone, are larger in some specific descendant lineages, such as Spongillida (N135, 1,142; **Figure 5**; **Table S6**), Bubarida (N137, 659; **Figure 5**; **Table S6**), and Clionaidae (N141, 766; **Figure 5**; **Table S6**).

Together, these results show that the calcarean lineage leading to *S. ciliatum* and the demosponge lineage leading to *S. lacustris* have each experienced extensive gene family turnover, including substantial gene duplication and loss. These evolutionary dynamics complicate the identification of orthologous relationships between the two species, potentially limiting the ability to identify corresponding genes underlying homologous cell types.

### The evolution of gene family repertoires involved in patterning cell types show lineage-specific dynamics

Having established that sponge lineages underwent extensive and independent gene family turnover, we next asked whether this turnover affected the gene families that pattern cell types. Specifically, we focused on patterns between *S. ciliatum* and *S. lacustris* as found both in individual datasets and in the SAMap integrated single-cell atlases. For clarity purposes, we decided to present results in the main text only for individual datasets, while those computed on the SAMap integrated atlases can be viewed in **Supplementary Data**. For the gene-family repertoire analyses presented here, we restricted the comparison to *S. ciliatum* and *S. lacustris*, and excluded the *A. queenslandica* atlas because of its relatively low number of sequenced cells and the use of a different cell-capture and tagging technology.

We first classified the gene families by broad cellular function using their GO annotation (**Table S7**; **Data S6**). Genes associated with “cell adhesion” (GO:0007155), “establishment or maintenance of cell polarity” (GO:0007163), “cell-cell signalling” (GO:0007267) and “epigenetic regulation of gene expression” (GO:0040029), showed no significant difference in gene family number between Calcarea and Demospongiae. In contrast, Calcarea had significantly more gene copies associated with “DNA-binding transcription factor activity” (GO:0003700) than Demospongiae (global Kruskal–Wallis test followed by BH-adjusted Dunn test, *q* = 0.03). Calcarea also had significantly more gene families associated with “post-transcriptional regulation of gene expression” (GO:0010608) than Demospongiae (*q* = 0.03). Ancestral state reconstructions placed these expansions on the calcarean stem lineage. Hexactinellida show significantly reduced gene and gene family number compared to Calcarea and Demospongiae, for GOs associated with DNA-binding transcription factor activity. Homoscleromorpha shows no distinctive changes relative to the other lineages.

To examine these results in more detail, we analysed ∼130 protein domains associated with these functional processes (**Table S8**; **Data S7**), which we grouped into eight categories: cell signalling, epigenetic regulation, extracellular matrix, kinases, mRNA turnover, phosphatases, transcription factors (TFs), and ubiquitination. We performed homology searches against the complete proteomes of our species, and where significant differences were found in counts between sponge groups, we looked at reconciled gene trees to understand the nature of expansions. Consistent with the GO term results, we found significant expansions (*q* < 0.05) of multiple TF families in Calcarea and one in Demospongiae. Nonetheless, these represent a small fraction of the TF families detected in Porifera (15 out of 53, on a total of 70 investigated domains). Basic leucine-zipper, Ets, HLH, HMG-box, Homeobox, IRF, MH-1, Nrf-1, P53, RHD, Runt, SRF, STAT, and TEA TF families are expanded in Calcarea. Where we were able to investigate these expansions (not all gene families have resolved gene trees), their expansion always begins on the calcarean stem lineage. Specifically, some are expanded by copy number in existing gene families (e.g., Basic leucine-zipper, Nrf1, and TEA), while others by the origin of new gene families containing the domain (e.g., IRF, HMG-box) or both (e.g., Ets, HLH, MH1, P53). In Demospongiae, we found one expanded family of TFs, BTB-domain, which underwent expansion after the last common ancestor of Demospongiae. For TF families present in both Calcarea and Demospongiae, expansions are modest, with counts rarely exceeding three times the median values, with the only exception being represented by the Homeobox expansion in Calcarea (7-fold). Similarly, we only found three cases where a domain was lost in either lineage. By contrast, we found 13 TF families in Hexactinellida that are significantly reduced relative to at least two other major lineages of sponges, consistent with the substantial reduction in their overall genomic repertoire.

For cell signalling, we found significant increases (*q* < 0.05) in Frizzled, G-alpha and Wnt gene families in Calcarea, all involving an increase in both copy number and family number, with expansions beginning on the calcarean stem lineage. In Demospongiae, we found an increase in DSL domain-containing proteins after the demosponge last common ancestor. Hexactinellida show widespread decreases in protein domains associated with this category, and 8 of 12 of the investigated domains have significant decreases relative to at least two other sponge groups.

In Calcarea and Demospongiae, we also found increases in genes associated with epigenetic regulation, extracellular matrix, and mRNA turnover categories. Where expansions could be resolved using reconciled gene trees, they mapped to the root in Calcarea and were spread across the tree in Demospongiae. For domains associated with kinases, phosphatases, and ubiquitination, we found no significant differences between Calcarea and Demospongiae, although Hexactinellida showed a significant reduction in all of these categories except ubiquitination.

Across our investigated categories, although gene family expansions and contractions were observed, the changes tended to be isolated to specific gene families, and modest in the degree of change. Overall, there is no evident concerted increase of families belonging to a functional category in either Calcarea and Demospongiae, but there is a clear pattern of sudden expansions associated to the root in Calcarea, and gradual expansions in the demosponge branch. For most investigated categories, we found reductions in Hexactinellida, with the most widespread reductions in cell signalling.

Having established that gene families making up the pool of cell marker genes are not conspicuously different between *S. ciliatum* and *S. lacustris* with respect to repertoire size, we next examined the cellular deployment of cell cluster marker genes. We identified marker genes containing domains associated with TFs, kinases, phosphatases, cell-signalling proteins, ubiquitin-system components, and extracellular-matrix proteins (**Table S8**), and constructed marker-sharing matrix for each group (**Data S8**). Kinases and TFs form the two largest populations, comprising 302 and 131 marker genes respectively, and were the only gene sets large enough for further comparison. The percentage of genes that are expressed only in one cell cluster for both kinase and TF markers (36.8% and 39.7%, respectively) is similar to the percentage for all S. ciliatum markers (36.6%). Accordingly, the number of shared markers among developmentally related cell states are comparable. To determine whether such similarities differed from those expected given their family size and expression breadth, we generated a null distribution by repeatedly sampling marker gene groups matched for both properties. Neither family differed significantly from matched expectations: kinase markers show an observed Spearman ρ of 0.740 compared with a null mean of 0.715 (permutation *p* = 0.382), while TF markers show an observed ρ of 0.636 compared with a null mean of 0.601 (*p* = 0.368). Consequently, although TFs and kinases are central to signalling and transcriptional control, their marker deployment does not differ from that of other genes, suggesting that, whatever their role in specifying cell identity, they are not used in a distinctive way.

### Cell cluster defining genes resolved by gene family age

To investigate how the evolutionary age of gene families contributes to the transcriptional identity of cell types, we classified marker genes according to the inferred evolutionary origin of their corresponding gene families. Here, we refer to ‘gene-family age’ as to the earliest node in the species tree where the gene family is inferred to have originated. Gene-family origins were independently inferred using two complementary approaches: (i) node assignment from reconciled gene trees, based on the taxonomic distribution of species represented at the deepest branches of each tree; and (ii) ancestral gene-family presence/absence ML reconstructions using Count, which estimates the likelihood of gene-family presence at ancestral nodes. Gene families were then assigned to evolutionary-age categories corresponding to the phylogenetic interval or ancestral node at which they originated (**Figure 6**; **Data S9**). For downstream analyses, we considered three broad evolutionary-age groups: (i) pre-LMCA, comprising gene families that originated before the LMCA, and therefore predate the emergence of animals; (ii) LMCA–LPCA, comprising families inferred to have originated between the LMCA and the LPCA; and (iii) post-LPCA, comprising families that originated after the divergence of the major poriferan lineages, along the subsequent branches leading to the calcarean or demosponge lineages. Genes for which family origin could not be confidently resolved were not included in the corresponding age-based comparisons.

**Figure 6.**
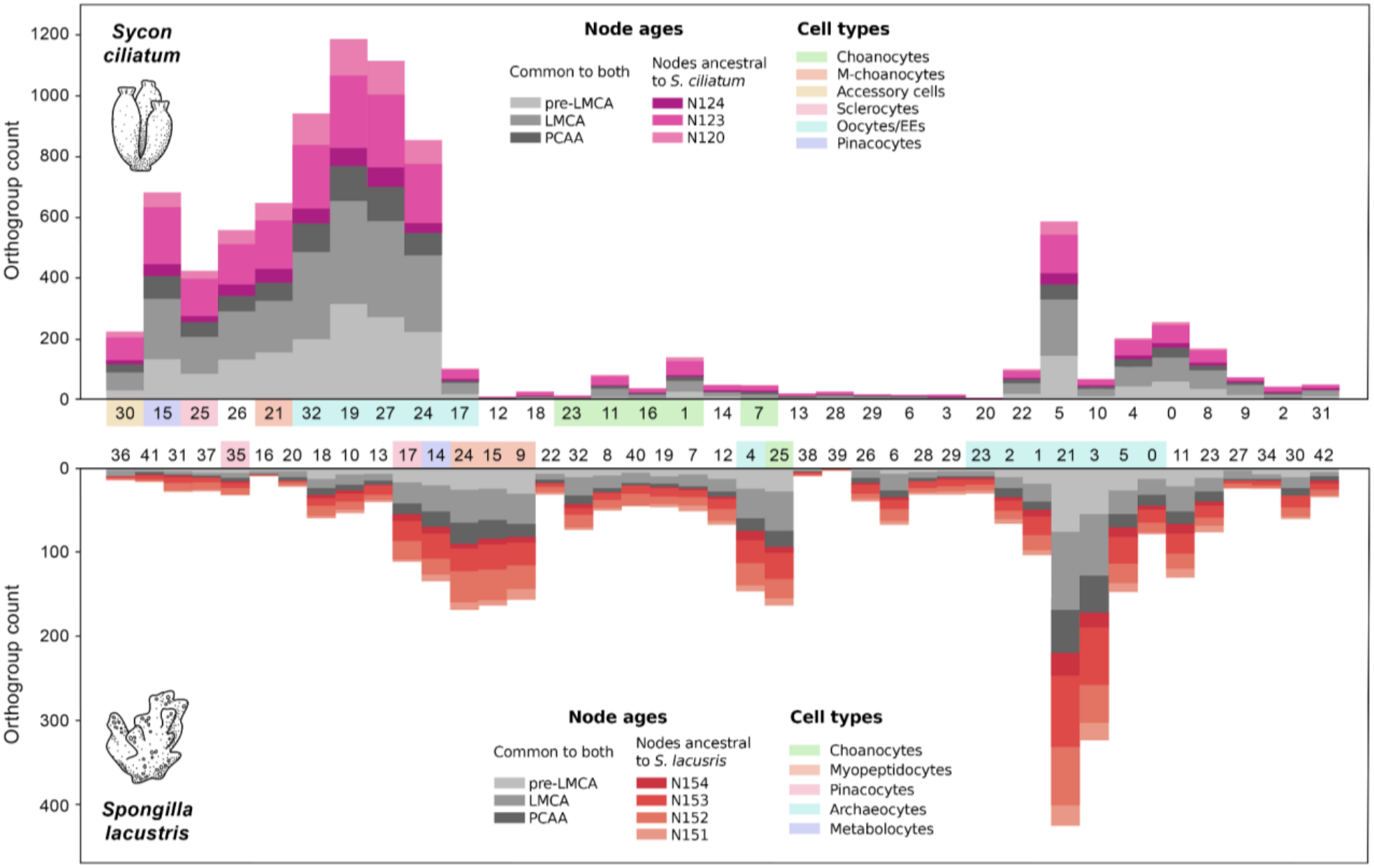
Gene family age of *Sycon ciliatum* and *Spongilla lacustris* cell cluster markers. Stacked bars show the number of orthogroups associated with marker expression in each cell cluster, resolved according to the inferred evolutionary origin of the gene family. *S. ciliatum* clusters are shown in the upper panel, while *S. lacustris* clusters in the lower panel. Grey categories represent gene families originating before the last metazoan common ancestor (pre-LMCA), at the LMCA, or at the last poriferan common ancestor (LPCA). Progressively coloured categories represent gene families originating subsequently along the lineage leading to each focal species. Orthogroups associated with multiple clusters contribute once to each assigned cluster. Cluster numbers are color coded by the inferred cell-type as in previous figures. Color codes for *S. lacustris* cell types are reported only for major cell types according to SAMap similarity as reported in Figure 4. M-cells: myopeptidocyte-like cells; Oocytes/EEs: oocytes/early embryos.

All sufficiently sampled *S. ciliatum* cell clusters (> 50 cluster-annotated representatives) were defined by a mixture of ancestral and more recently originated gene families. In these clusters, the majority of origin-resolved markers belonged to gene families originating before the LPCA, with families originating after the LPCA comprising the next largest contribution. By contrast, families originating specifically at the LPCA represented a relatively minor fraction. The absolute contributions of these evolutionary-age categories were strongly positively correlated across sufficiently sampled clusters (pre-LMCA, LMCA–LPCA and post-LPCA; Pearson r > 0.95; Spearman rank correlations, all *p* < 0.001; **Figure S12A**), with similar relationships apparent when all *S. ciliatum* clusters and the available S. lacustris data were considered. Nevertheless, the proportions between these populations also showed significant variation (*S. ciliatum* clusters χ² = 51.2, df = 32, *p* = 0.017; **Figure S12B**). Thus, cell clusters with large marker repertoires were not generated preferentially through recruitment of gene families from a specific evolutionary-age category; instead, larger repertoires incorporated increased numbers of both ancient and more recently originated gene families, although the proportions of each could vary.

We next asked whether gene families of different evolutionary ages showed similar patterns of deployment across cell clusters, by comparing the number of shared marker genes and sorting them into the three age categories (pre-LMCA, LMCA–LPCA, and post-LPCA; **Figure S12C–D**). These groups contain 876, 1,576 and 1,451 marker genes, respectively, representing 11.0%, 19.7% and 18.2% of the total 7,994 *S. ciliatum* marker genes. Marker breadth show no difference among groups with distinct evolutionary ages: pre-LMCA, LMCA–LPCA, and post-LPCA orthogroups marked a mean of 2.75, 2.83 and 2.78 cell clusters, respectively (median = 2 for all three populations; Kruskal–Wallis H = 0.30, *p* = 0.86). Similarly, approximately one-third of families in each category are restricted to expression in a single cell cluster (32.4%, 33.1% and 32.5%), comparable to the 36.6% of genes restricted to a single cluster across the complete S. ciliatum marker repertoire. Thus, the evolutionary age of a gene family was not systematically related to the breadth of cellular expression.

We next examined whether marker genes from gene families of different evolutionary ages show similar patterns of cell cluster sharing. Marker genes from the pre-LMCA group showed a positive correlation with the marker-sharing pattern of the remaining marker genes (Spearman ρ = 0.72). However, this correlation was significantly lower than expected for random marker-gene sets matched for family size and marker breadth (mean expected ρ ≈ 0.79; permutation p ≈ 0.002). This indicates that, although ancient gene families substantially contribute to the cell cluster marker repertoires, pre-LMCA genes show a distinct pattern of deployment among cell clusters. In contrast, marker genes classified as LMCA–LPCA or post-LPCA showed stronger correlations with the remaining marker-sharing pattern (ρ ≈ 0.86 and 0.83, respectively). Neither correlation differed significantly from the corresponding matched expectation.

### Gene copy-number evolution is associated with patterns of cell-cluster expression

Because older gene families have had a longer evolutionary history over which gene duplication and subsequent functional diversification could occur, their evolutionary histories may differ substantially from those of more recently emerged families (**Lynch & Conery, 2000; Conant & Wolfe, 2008; Innan & Kondrashov, 2010**). To investigate how differences in gene-family age and duplication history relate to patterns of gene family evolution, we compared orthogroups according to their paralogy history.

Using reconciled gene trees, we defined a series of evolutionary gene family groups spanning different histories of conservation and copy-number change (**Table S9**; **Data S10**). First, we identified conserved gene families that are retained as single copies in *S. ciliatum*, *S. lacustris*, and the cnidarians *Nematostella vectensis* and *Hydra vulgaris* (metazoan 1:1:1:1; n = 266). We then classified poriferan-ancestral gene families according to their copy-number relationship between *S. ciliatum* and *S. lacustris*: families retained as single copies in both lineages (1:1; n = 402), families expanded specifically in *S. lacustris* (1:many; n = 475), families expanded specifically in *S. ciliatum* (many:1; n = 75), and families expanded in both lineages (many:many; n = 107). Finally, we identified recent paralog groups (n = 1,017) resulting from duplications within the calcarean lineage leading to *S. ciliatum*, comprising 2,631 genes. Unlike the poriferan-ancestral populations, these recent paralog groups were defined by the phylogenetic position of the duplication rather than by gene-family age, and could therefore include both ancient families and younger families originating after the poriferan root. For example, both a pre-LMCA and a calcarean-specific gene family could have been assigned to this group if they experienced a duplication within the calcarean lineage. Equivalent recent paralog populations were identified independently in *S. lacustris*, following the same approach but checking for duplications in the demosponge lineage leading to *S. lacustris*. Together, these groups of genes allowed us to distinguish long-term conservation of gene copy number, lineage-specific expansion of ancestral gene families, and recent gene duplication.

The proportion of *S. ciliatum* genes recovered as cluster markers (as defined earlier, that is, genes with log2FC > 1 and adjusted *p* < 0.05) varied only modestly, ranging from 58.2% to 65.0% (**Table S9**), suggesting that neither recent duplication nor the long-term maintenance of the single-copy status influenced their inclusion within the marker repertoire. Among genes recovered as markers, expression breadth was similarly stable. The proportion of markers exclusive to a single cell cluster ranged from 34.8% to 41.3% across the different copy-number gene groups, comparable to 36.6% across the complete *S. ciliatum* marker repertoire (**Figure S13**). Deeply conserved single-copy genes were not detectably broader or narrower in their cellular expression, nor were duplicated genes individually more broadly or narrowly expressed, whether representing copy-number expansion within poriferan-ancestral gene families or recent duplication within Calcarea.

Gene duplication creates multiple copies whose expression may be retained in the same cell types or distributed across different cell types. We therefore asked whether paralogous genes collectively marked a broader or narrower range of cell clusters than expected based on the individual expression breadth of their constituent genes. As combining multiple genes may increase the number of marked cell clusters, we compared the observed union of clusters marked by each paralog family with unions obtained from randomly assembled marker-gene sets matched for both the number of genes and the expression breadth of each constituent gene. Gene families present at the LPCA and with lineage-specific copy-number expansions in *S. ciliatum* and *S. lacustris* sponge lineages, have combined expression breadths indistinguishable from those of randomly selected marker genes (**Table S9**; **Figure S13**). By contrast, recent *S. ciliatum* paralogues collectively occupy fewer cell clusters than expected (486 informative families; observed mean breadth = 5.06, expected = 5.35; global Kruskal-Wallis, with BH-adjusted Dunn *q* = 2.28 × 10⁻⁴), indicating that their cellular distributions overlap more strongly than those of unrelated genes with equivalent expression breadths. Recent *S. lacustris* paralogues show a modest but significant pattern in the opposite direction, collectively occupying more clusters than expected (170 families; observed mean breadth = 6.48, expected = 6.32; *q* = 1.10 × 10⁻⁴; **Table S9**).

Applying the marker-sharing network analysis described above to each evolutionary group, we tested whether genes with different copy-number histories recapitulated the relationships observed across the wider marker repertoire. Most copy-number populations showed levels of network similarity indistinguishable from matched expectations. The exception was the deeply conserved metazoan 1:1:1:1 population, whose marker-sharing network was less congruent with the remaining *S. ciliatum* marker repertoire than expected (observed ρ = 0.508; null mean ρ = 0.615; *q* = 0.012). Thus, despite showing similar expression breadths at the level of individual genes, deeply conserved single-copy genes differed in how their expression was distributed across cell clusters.

We investigated whether the cluster expression overlap among recent *S. ciliatum* paralogues was distributed uniformly or concentrated within particular cell types. To do this, we compared the cluster associations of the 486 recent paralog families containing at least two marker genes against breadth-matched random marker-gene sets. Recent paralog expression overlap was structured across cell clusters rather than uniform (**Figure 7**). Particularly strong conservation of co-deployment (co-expression) within the same cluster/cell-type group was observed in choanocytes, pinacocyte and sclerocyte clusters, for which within-cluster paralog associations were substantially more frequent than expected (pinacocytes [cluster 15]: 134 observed versus 48.9 expected, q = 0.0024; sclerocyte [cluster 25]: 53 versus 18.5, *q* = 0.0024). Accessory cells (cluster 30) also showed more within-cluster paralogue associations than expected. Conversely, several relationships among the otherwise strongly interconnected embryo-associated clusters (19, 24, 27 and 32) were less than expected. This indicates that conservation of expression in *S. ciliatum* paralogues varies according to cell type. In contrast, no *S. lacustris* cell cluster showed significantly more or fewer within-cluster paralogue associations than expected (**Figure 7**).

**Figure 7.**
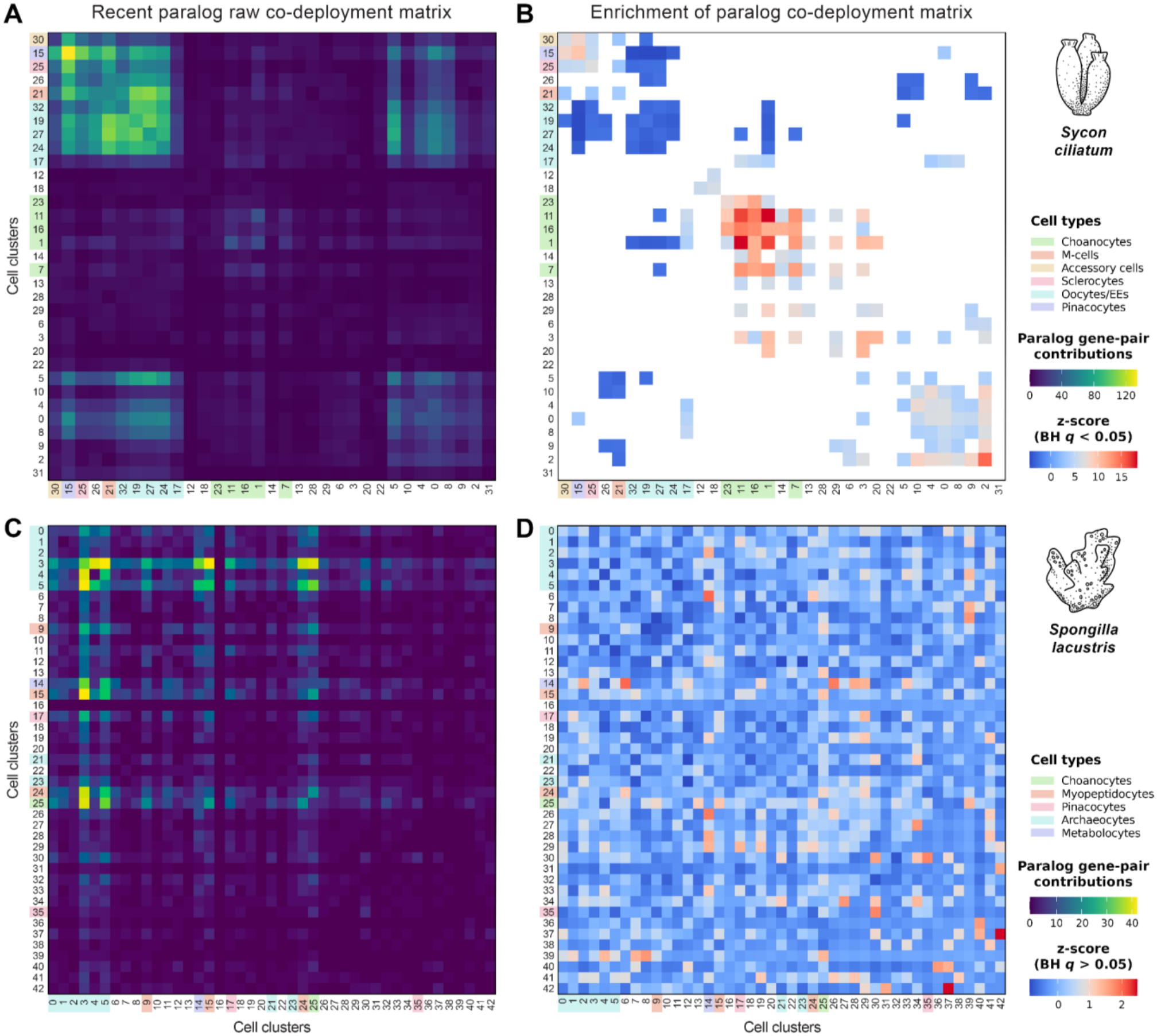
Cell cluster deployment conservation of recent paralogues. Relationships of recent paralogues to their cell clusters of deployment are shown for both *S. ciliatum* (A–B) and *S. lacustris* (C–D). Each comparison is shown as either raw counts of paralog contribution (A, C) or z scores (B, D). For *S. ciliatum*, only significant z scores are shown (BH *q* < 0.05; B), while for *S. lacustris* all values are (none is significant). Cluster numbers are color coded by the inferred cell-type as in previous figures. Color codes for *S. lacustris* cell types are reported only for major cell types according to SAMap similarity as reported in Figure 4. M-cells: myopeptidocyte-like cells; Oocytes/EEs: oocytes/early embryos.

Functional annotation of the paralogues co-deployed within individual clusters showed that they tend to encode functions characteristic of those cell types. In pinacocytes (cluster 15), enriched paralog associations included genes encoding GPCRs related to metabotropic glutamate receptors, Frizzled-family receptors, the developmental guidance receptor Plexin, and the extracellular-matrix protein Hemicentin. In sclerocytes (cluster 25), enriched paralogues included gene families associated with cell adhesion and biomineralisation, including integrins, a sialophosphoprotein-like protein and voltage-dependent calcium channels. Although this sample group is small, it suggests that in *S. ciliatum*, recent duplication has contributed multiple related gene copies to the programmes and functions which already define these cell types, without an increase in the expression breadth of the paralogues.

## Discussion

### High plasticity characterises cell transcriptional identities in *Sycon ciliatum*

Sponges are one of the earliest diverging animal phyla and lack key metazoan features, such as organs or even proper muscles and nervous systems (**Koutsouveli et al., 2020; Fierro-Constaín et al., 2017; Funayama, 2018; Ereskovsky et al., 2021**). These characteristics, together with their outstanding regeneration capabilities, have made them an intriguing model to study the foundations and emergence of animal cell types (**Arendt et al., 2016; Funayama, 2018; Sebé-Pedrós et al., 2018; Ereskovsky et al., 2021, 2025; Musser et al., 2021**). However, molecular and omics studies, such as broad-scale genomics and scRNA-seq, have mostly been limited to the siliceous demosponge class (**Sebé-Pedrós et al., 2018; Musser et al., 2021; Leys et al., 2025; Rossi, Keating, et al., 2026**). Here, we present the first whole-body single-cell atlas of the calcarean sponge *Sycon ciliatum*, which resolves 33 clusters from 14,406 cells. A defined subset of cells could be assigned to the major cell types of calcarean sponges, including choanocytes, pinacocytes, sclerocytes, oocytes and developing embryos, which were annotated based on known marker genes (**Figure 1**; **Fortunato et al., 2012; Leininger et al., 2014; Voigt et al., 2017**). Complementary evidence from *in situ* HCR (**Figure 2**), marker gene analysis (**Figure 3A–B**), RNA velocity (**Figure 3C–D**), and gene co-expression analysis (**Figure S6**), supported this annotation, providing a reliable molecular scenario for the identification and study of cell types in *S. ciliatum*.

A large proportion of clusters (24 out of 33) in our single cell atlas constitutes what we termed the ‘low-resolution group’, that comprises choanocytes and clusters of unresolved identity, possibly including also differentiating and progenitor cells. These clusters are transcriptionally similar, and possess a higher number of shared marker genes than expected by chance alone (**Figure 3A–B**; **Figures S4–S5**). The low transcriptional differentiation of the low-resolution group is also supported by high values of RNA velocity length and confidence, which overall suggest high rates of transcriptional change and active cell differentiation (**Figure 3C–D**). Additionally, hdWGCNA modules point towards a shared transcriptional profile within the low-resolution group (**Figure S7**), containing genes enriched for cell adhesion, membrane organisation and epithelium development (**Data S4**). Notably, most of the marker genes lack an annotation and have not been assigned a name (**Figure S4, S6**), yet others may suggest possible functions, such as *MacPf*, *Cystatin-1/-2/-3*, and *Intelectin-1* (*Itln-1*), which are all associated with innate immunity and/or pathogen recognition. The molecular signature of the low-resolution group is in line with current knowledge about calcarean biology. In this sponge lineage, choanocytes represent a highly plastic and diversified cell group, with a putatively comparable diversity in their cell progenitors, choanoblasts: on one side, choanocytes can de-differentiate and give rise to other cell types (including gametes), therefore retaining high levels of totipotency (**Eerkes-Medrano & Leys, 2006; Funayama, 2018; Ereskovsky et al., 2021; Lorente-Sorolla & Riesgo, 2026**); on the other, they exhibit a wide variety of morphological and physiological features, for example depending on their location in the choanochambers or their association with oocytes (e.g., see **Gatenby & Goodrich, 1920; Eerkes-Medrano & Leys, 2006; Ereskovsky, 2010**). The differentiating potential of choanocytes is further highlighted by the transcriptional similarity with demosponge archaeocytes, as found by the SAMap cross-species comparison (**Figure 4A**). Archaeocytes are motile cells residing in the mesohyl of Demospongiae, and are well known for their high differentiating potential (**Sogabe et al., 2016; Sebé-Pedrós et al., 2018; Sogabe et al., 2019; Musser et al., 2021**). Despite archaeocytes being absent in Calcarea, our analysis suggests that their transcriptional program seems shared by calcarean choanocytes, consistent with the hypothesis that stem-like potential is linked to the recruitment of similar transcriptional programs across evolutionarily distinct cell types, either by convergence or descendence from a common ancestor (**Alié et al., 2015; Gao et al., 2024**). Further evidence for shared transcriptional programs associated with developmental plasticity comes from *S. ciliatum* oocytes and early embryos (further discussed below), which also map to demosponge archaeocytes (**Figure 4A**). This similarity may reflect shared molecular features associated with cellular plasticity, as supported by the expression of certain genes, such as Sox genes and *Vasa* (**Fortunato et al., 2012; Fortunato, Leininger, et al., 2014**).

In contrast to choanocytes and the low-resolution group, cell clusters annotated as sclerocytes (cluster 25), accessory cells (cluster 30), and oocytes/early embryos (clusters 17, 19, 24, 27, and 32), show a high transcriptional differentiation, each expressing signature marker genes (e.g., *Spiculin*, *Triactinin*, and *CA-1/-2* for sclerocytes; *Pl-10A*, *Elav*, *Piwi-1/-2*, and *Vasa-A/-B* for oocytes and early embryos; **Figure 1D**) and defined co-expression networks (**Figure S6**). Furthermore, oocytes and early embryos show low values of RNA velocity metrics, in line with high prevalence of maternal transcripts over zygotically-activated genes. Nonetheless, cell subtypes, such as founder and thickener cells for sclerocytes, embryonic macromeres and micromeres for embryos, could not be further resolved. Despite being morphologically distinct, these cell subtypes can be currently identified at the molecular level only on the basis of few gene markers, usually one or two (**Fortunato et al., 2012; Fortunato, Leininger, et al., 2014; Fortunato, Adamski, et al., 2014; Leininger et al., 2014; Voigt et al., 2017**). For example, the combinatorial expression of *Triactinin*, *Spiculin*, and *CA-1/2*, can be used to distinguish between founder and thickener sclerocytes (**Voigt et al., 2017**), but in our atlas they are all expressed within one cell cluster and prevent annotation at higher resolutions (**Figure 1D**). This, together with the rarity of such cell subtypes in the context of a full body cell atlas, represents a well-recognised limitation for scRNA-seq assays, which may fail to accurately capture the full cellular diversity (**Kiselev et al., 2019; Denisenko et al., 2020**).

Our single-cell atlas provides molecular grounds to further investigate the origin of biomineralisation in sponges. Several lines of evidence, including ancestral state reconstruction of skeletal elements (**Dohrmann et al., 2017; Rossi, Keating, et al., 2026; Rossi, Kenny, et al., 2026**) and comparative genomics (**Riesgo et al., 2015; Voigt et al., 2017; Rossi, Keating, et al., 2026**), suggest that both biosilicification and biocalcification evolved multiple times in sponges, and that the last Porifera common ancestor did not have a mineralized skeleton (**Rossi, Keating, et al., 2026**). Here, we confirm this scenario, as we could not find any parallel in the transcriptional identity of sclerocytes (**Figure 4A**). Instead, calcarean and demosponge sclerocytes seem to have independently emerged, consistently with the hypothesis that biomineralisation emerged multiple times independently in sponges. Unfortunately, the *A. queenslandica* single-cell atlas does not have any sclerocyte cluster or related molecular signature, thus preventing any further analysis of sclerocyte diversity. Producing new single cell atlases for other biosilicifying and biocalcifying sponges will help to understand the origin and evolution of mineralizing cell types in this phylum, as well as contrasts and parallels of their molecular toolkits.

The identity of cluster 15 remains ambiguous. **Pan et al., (2026)** recently identified pinacocytes in the calcarean sponge *Sycon capricorn* based on the expression of selected marker genes, which were validated through *in situ* hybridization. Of these, one (*USH2A*-like.0031340, corresponding to *S. ciliatum* g8720) was also expressed in our single-cell dataset in cluster 15 (**Figure 1D**), coherently with genes of the Wnt and Tgfβ complements. This result points towards a clear pinacocyte identity for cluster 15, and the potential homology of calcarean and demosponge pinacocytes (**Figure 4A**). However, the signature expression of Wnt and Tgfβ genes, together with that of Sox and Fzd genes, *Eya*, *Gli*, and *Cdx* homologues, among others (**Figure 1D**), has been strongly associated with embryonic-like transcriptional programs in *S. ciliatum* (**Figure 2**; **Leininger et al., 2014**). Therefore, it is not possible to exclude from cluster 15 any contribution from embryonic cells, and we decided to keep the “embryo like” specification in the cluster name (**Figure 1**). Deeper scRNA-seq sequencing for calcarean sponges are required to fully characterise the transcriptional differences in these two major cell types.

Overall, the difficulty of tracing cell identity extends beyond our *S. ciliatum* cell atlas. SAMap mapping score distributions were not significantly different when comparing Calcarea with Demospongiae than when comparing the two demosponge species with each other (**Figure S10**). Additionally, cnidarian atlases of comparable age mapped significantly better to each other than sponge atlases (**Figure 4B–C**), suggesting that divergence time alone is not sufficient to explain the pattern. Technical artifacts among datasets probably contribute to these differences, but based on our results we propose that sponge cell-type transcriptional identity is intrinsically plastic and has undergone extensive reshaping over evolutionary time, likely linked to genomic changes, as discussed below. This would clearly hamper our ability to trace homology among sponge cell types.

### Extensive turnovers underlie genome evolution in Porifera

To trace the molecular and evolutionary background of these cell-specific expression patterns, we conducted an extensive comparative genomics analysis across the four major extant sponge lineages (Homoscleromorpha, Calcarea, Hexactinellida, and Demospongiae), focusing on changes in gene family repertoires. The emergence and loss of genes are linked causally to cell-type and genome evolution in Metazoa (**Arendt, 2008; Arendt et al., 2016; Guijarro-Clarke et al., 2020; Pomaville et al., 2024**) because they result in the emergence of new regulatory relationships. Consistently with this, our analyses reveal marked differences in gene-family repertoire in correspondence with the branches leading to Calcarea, Demospongiae and Hexactinellida. Conversely, comparatively little net change is found along the homoscleromorph lineage, which therefore seems to retain a gene-family repertoire more similar to that of the LPCA, although additional taxon sampling for the clade would be necessary to fully confirm this result.

Beyond the initial divergence of the major sponge lineages, gene-family turnover was unevenly distributed across their internal branches (**Figure 5**; **Table S6**). Both Calcarea and Demospongiae show repeated episodes of substantial change, with large gains and losses (for example, developmental genes; **Fortunato, Adamski, et al., 2015**) concentrated on specific internal branches. In Demospongiae, an initial expansion of the ancestral repertoire was followed by substantial lineage-specific losses within Tetractinellida, Bubarida and Spongillida. Similarly, Calcarea underwent substantial gain and duplication early in its evolution, followed by further lineage-specific changes. Nonetheless, repertoires of cell adhesion, polarity and cell–cell signalling genes did not differ between Calcarea and Demospongiae, in line with the broad conservation of the epithelial toolkit across sponge classes (**Riesgo et al., 2014; Belahbib et al., 2018**). By contrast, Hexactinellida show comparatively little change in gene family composition following the pronounced reduction of their last common ancestor. The reduction is mainly associated with signalling and transcription factor gene families, which has been linked to the emergence of the syncytial tissue organisation of these sponges (**Santini et al., 2023**).

Together, these patterns suggest that long-term sponge genome evolution has been characterised by alternating periods of stasis and concentrated gene-family turnover, rather than by uniform accumulation of genomic changes through time, which is in line with previous findings that sponge genomes are more diverse and dynamic than previously thought (**Riesgo et al., 2014; Guzman & Conaco, 2016; Kenny et al., 2020; Santini et al., 2023**). Among the functional categories examined, major differences were evident in genes associated with transcriptional and signalling regulation. Calcarea showed expansions of transcription factor families, post-transcriptional regulators, and components of Wnt/Frizzled signalling, whereas Hexactinellida exhibited reductions in these gene families, consistent with the broader contraction of their genomic repertoire. In Demospongiae, by contrast, expansions included BTB-domain proteins (which are commonly involved in transcriptional regulation and ubiquitin-related protein degradation), and DSL-domain proteins (which include for examples ligands involved in Notch-mediated cell–cell signalling). Conversely, genes for cell adhesion, polarity, signalling and epigenetic regulation do not markedly differ in copy or family number between Calcarea and Demospongiae, and domain-level expansions were isolated and limited. Our analyses thus suggest that genome evolution in most sponge lineages was driven by lineage-specific dynamics. This further underlines the importance of extensive taxon sampling (especially for early diverging phyla) when inferring the ancestral gene content of the LMCA, as pervasive lineage-specific duplications and losses are major forces driving animal genome evolution (**Albalat & Cañestro, 2016; Richter et al., 2018; Guijarro-Clarke et al., 2020; Fernández & Gabaldón, 2020**), including sponges (this work; **Srivastava et al., 2010; Simakov et al., 2022**).

### Different redeployment processes contribute to the transcriptional identities of cell types in *Sycon ciliatum*

The weak transcriptional conservation among sponge cell types (including choanocytes and pinacocytes; **Figure 4**; **Table S4–5**) does not appear to reflect similar differences in the size of the functional gene repertoires. This suggests that genes within cell types may have been re-deployed in the evolutionary lineages leading to Calcarea and Demospongiae. In *S. ciliatum*, for example, developmental-related cell clusters (e.g., oocyte and embryo-associated clusters, and those of the low-resolution group) are largely distinguished by shared programmes, whereas differentiated cell clusters (such as pinacocytes, myopeptidocyte-like cells, sclerocytes, and accessory cells) have large repertoires of specific markers. This scenario suggests that diversification of cell types in sponges, rather than requiring each cellular state to possess a largely distinct molecular repertoire, may occur through changes in how common transcriptional components are combined and deployed. Similar patterns, where progenitor (undifferentiated) cells exhibit transcriptional profiles specific to each of their daughters (multilineage priming), has also been described for example in *Caenorhabditis elegans* and in vertebrates (e.g., **Laslo et al., 2006; Brunskill et al., 2014; Briggs et al., 2018; Packer et al., 2019**). The extensive sharing of transcriptional components among developmentally related cell populations in sponges may thus reflect a broader feature of cell differentiation, in which initially overlapping gene-expression programmes become progressively refined into more specialised cellular identities.

Cell identities also combine gene families of different ages in both *S. ciliatum* and *S. lacustris*, but mostly of families predating the LPCA, even when considering marker genes in the integrated manifold (**Figure 6**). Gene-family age shows no relationship with the expression breadth of individual markers (**Figure S12**; **Data S9**), and all clusters combine both ancient and more recently originated gene families. Previous works have shown that, over long evolutionary distances, combinations of both ancient and lineage-specific genetic components contribute to cell transcriptional identities (**Sebé-Pedrós et al., 2018; Cazet et al., 2023; Damatac et al., 2025**), with younger genes often more associated with derived cell types than with more ancient ones (**Sebé-Pedrós et al., 2018; Cazet et al., 2023; Ma & Zheng, 2023; Damatac et al., 2025**). This is true also in sponges, where for example choanocytes express more Porifera-specific genes, while sperm and archaeocytes express more pan-eukaryotic genes (**Sebé-Pedrós et al., 2018**). Altogether, this pattern suggests that both ancient and more recent families can be used to define cell types, following a putative two-fold scenario where gene family age is correlated to cell-type age in eukaryotes, but not in metazoans. This remains a hypothesis and rests on evidence from sponges, but it provides a tempting research line to further investigate in other phyla, leveraging the growing number of omics resources.

Recent duplications in *S. ciliatum* (i.e., genes that originated at some point in the evolutionary lineage going from the LPCA to this species) appear to act unevenly across cell types. Related copies are preferentially co-deployed in some differentiated cells (e.g., pinacocytes, sclerocytes, accessory cells, and some choanocytes), but not among embryo-associated populations (**Figure 7**). As observed for the patterns of marker sharing (**Figure 3A–B**; **Data S5**), this suggests again an opposite pattern distinguishing adult (differentiated) from developmental-related cells. Stronger constraints on duplicates may act in early developmental programmes (**Piasecka et al., 2013**), where dosage-sensitive and broadly deployed genes are expected to dominate (**Roux & Robinson-Rechavi, 2008; Liu & Robinson-Rechavi, 2018**), and the tendency of recently-duplicated genes to acquire cell-restricted expression in differentiated tissues (**Piasecka et al., 2013; Guschanski et al., 2017**). Of note, the same pattern is not retrieved in *S. lacustris*, where no significant differences in paralogue usage among cell types is retrieved (**Figure 7**). While this could be due to the absence of embryonic cell types, it may also reflect different mechanisms acting on the evolution of cell types between Calcarea and Demospongiae.

## Conclusions

This study presents the first whole-body single-cell atlas of the calcarean sponge *Sycon ciliatum* and places it within a phylum-wide comparative genomic framework. Together, these analyses show that sponge cell-type identity is difficult to trace over deep evolutionary time, and that this difficulty is consistent with the dynamic evolution of sponge genomes. The atlas resolves the major cell types of *S. ciliatum* (including choanocytes, pinacocytes, sclerocytes, oocytes, and early embryos), while also retrieving a large proportion of poorly defined cell states, possibly representing totipotent choanocytes at different differentiation stages. The majority of cells therefore appear to be maintained in a dynamic and plastic state, reflecting the high regeneration potential in Calcarea. The plasticity of the *S. ciliatum* cell types is also shown by the weak conservation of their transcriptional programmes when compared to the two Demospongiae *Spongilla lacustris* and *Amphimedon queenslandica*. Cnidarian lineages of comparable age mapped significantly better to one another than sponge lineages did, so the low cell similarity can not be explained by divergence time alone, but possibly by an extensive rewiring of the transcriptional signatures throughout evolution.

The comparative genomics of 39 poriferans supports this view. Gene-family evolution in sponges has been marked by alternating periods of stasis and concentrated turnover rather than gradual change, and lineage-specific dynamics predominates over pervasive changes. Consequently, sponge cell types appear to be built from combinations of cluster-specific and shared markers, drawn from gene families of different evolutionary ages, and with varying patterns of paralogue deployment, especially in differentiated cell states. Cell-type diversification in sponges may therefore proceed by recombining and rewiring common transcriptional components, rather than by recruiting distinct gene sets for each cell state.

Overall, our observations are difficult to reconcile with a model in which homologous cell types retain conserved transcriptional signatures. They are rather more consistent with a process resembling developmental systems drift, where cellular functions and morphologies persist over evolutionary time while the underlying programmes are rewired. In sponges, this is illustrated by choanocytes and pinacocytes, which are recognised across lineages by their morphology and physiology but show limited transcriptional correspondence between Calcarea and Demospongiae. Such rewiring does not necessarily involve the full replacement of molecular repertoires, as it may also arise from changes in gene combinations and deployment, alongside gene loss and the incorporation of duplicated copies. For animal cell-type evolution more broadly, this implies that transcriptional similarity alone may miss homologous relationships over long timescales, and that weak similarity should not be taken as sufficient evidence against homology.

## Materials and Methods

All reagents, and kits used are listed in **Table S1**, all programs (and their versions) and custom scripts are expanded upon in **Table S2**. Detailed protocols for bench work procedure and detailed bioinformatics pipelines are provided in **Document S1 — Supplementary Information**.

### Single cell mRNA sequencing and analysis

#### Single cell isolation and RNA sequencing

Adult specimens of *S. ciliatum* were collected in Plymouth, Devon (UK). Four biological replicates were processed, each corresponding to a different individual. After careful washing with artificial sea water, specimens were cut into small fragments and passed through a 40 µm cell strainer to remove spicules. Obtained cells were resuspended in freshly-prepared ACME solution and processed with the standard ACME protocol (**García-Castro et al., 2021**), with few modifications to prevent mRNA degradation. Single cells were stained with both DRAQ5 and concanavalin A conjugated with Alexa Fluor 488 to mark nuclei and cytoplasm, respectively, then sorted using a BD FACS Aria II SORP Cell Sorter at the University of Bristol. Confocal microscopy was used to confirm the specificity and integrity of the staining, through a Zeiss LSM 980 Airyscan2 system. Sorted cells were processed with the 10X Genomics Chromium Next GEM Single Cell 3’ Reagent Kit v3.1 to obtain cDNA libraries. Approximately 8,000 cells per sample were used to generate single-cell Gel Beads in Emulsion (GEMs), targeting roughly 5,000 GEMs per sample. RNA-seq libraries were prepared following the manufacturer’s guidelines and were subsequently sequenced externally by Novogene Europe on the Illumina NovaSeq X Plus platform, utilising 150 bp paired-end reads.

#### Analysis of *Sycon ciliatum* scRNA-seq data

Raw single-cell RNAseq reads were processed with Cell Ranger (v9.0.0; **Zheng et al., 2017; García-Castro et al., 2021**) following the standard software pipeline with default parameters, and mapped to the annotated Sycon ciliatum genome with extended 3’ UTRs (see the dedicated section below). The resulting Cell Ranger matrices were analysed with Seurat (v4.4; **Hao et al., 2021**). SCTransform (**Hafemeister and Satija, 2019**) was used to scale and normalise each sample count. A PCA was run using variable genes identified by SCTransform, followed by a Harmony correction (**Korsunsky et al., 2019**) to remove the batch effect between the libraries. Cells were clustered and a UMAP calculated based on the top 30 PCs and a clustering resolution of 1.2, following the Seurat standard pipeline. Doublet rates for each cluster was estimated with ‘scDblFinder’ (v1.28.1; **Germain et al., 2022**), while cell cycle phases were scored for each cell following the Seurat vignette (accessed on December 2025; https://satijalab.org/seurat/archive/v4.3/cell_cycle_vignette). The ‘FindAllMarkers’ function was used to identify the positive markers for all the clusters generated. Clusters were then annotated by combining evidence from transcription levels of *S. ciliatum* known markers (**Table S3**) and integration with other available sponge scRNA-seq dataset (see below). Modules of co-transcribed genes were identified with the standard pipeline of the high-dimensional weightened gene co-transcription network analysis (hdWGCNA; v0.4.12), after construction of metacells on the unintegrated raw count matrices. Dynamics of RNA velocity were analysed with scVelo (v0.2.5; **Bergen et al., 2020**), following a standard pipeline. The ratio of spliced/unspliced transcripts was estimated with ‘velocyto.py’, and the scVelo AnnData object was produced by integrating the spliced and unspliced count matrices with the Seurat-derived AnnData object. The transcriptional state of each gene per cell and latent times were computed by applying the dynamical model with default parameters, followed by RNA velocity estimations.

#### mRNA *in situ* hybridization chain reaction (HCR)

Samples were collected from the same locations as before and carefully washed to remove debris from the spongocoel and the radial canals. Cleaned samples were either dissected into transverse cross-section chunks or left intact depending on their size, then immediately fixed in 4% paraformaldehyde overnight at 4°C. HCR was performed following **Voigt et al., 2025** and Molecular Instruments’s standard protocols, with minor modifications. All HCR reagents were manufactured by Molecular Instruments. Probe and amplifier lists can be found in **Table S10**. Processed samples were imaged on a Zeiss LSM 980 Airyscan 2 confocal laser scanning microscope and processed with Fiji v2.16.0.

#### SAMap integration

The comparative single-cell analysis was run with SAMap (v3.0.1; **Tarashansky et al., 2021**). We retrieved the single-cell atlases of the two demosponge species *Spongilla lacustris* (**Musser et al., 2021**) and Amphimedon queenslandica (**Sebé-Pedrós, Chomsky, et al., 2018**). The *S. lacustris* scRNA-seq reads were re-mapped against the newly sequenced genome assembly (GCA_949361645.1; **Leys et al., 2025**). The scRNA-seq count matrix for adult *A. queenslandica*, as well as cell meta-data (including metacell assignment), were obtained from the source publication (dataset GSM3021561 on GEO NCBI). An all-versus-all blastp between the proteomes of the three species was run using Diamond (v2.1.11; **Buchfink, Reuter and Drost, 2021**). Integration with SAMap was performed both with pairs of species and with all the three species together. Both mapping scores and connecting gene pairs were extracted from the integrated manifolds and averaged on the top 100 highest-scoring cells per cluster. The same pipeline was also applied to integrate the three Porifera species with four additional Cnidaria single-cell atlases, belonging to the classes Hydrozoa (*Hydra vulgaris* [**Siebert et al., 2019**]), Hexacorallia (*Nematostella vectensis* [**Sebé-Pedrós, Saudemont, et al., 2018**], *Stylophora pistillata* [**Levy et al., 2021**]), and Octocorallia (*Xenia* sp. [**Hu et al., 2020**]). UMI count matrices for cnidarians were obtained from the original publications and processed to remove only low quality cells (**Table S5**). Mapping scores were extracted as before from the resulting integrated SAMap manifold and classified into three categories: (i) mapping scores between Porifera Leiden clusters (within-Porifera mapping scores); (ii) mapping scores between Cnidaria Leiden clusters (within-Cnidaria mapping scores); and (iii) mapping score between Porifera and Cnidaria Leiden clusters (Porifera-vs-Cnidaria mapping scores). The three distributions were then compared through a linear mixed-effects model as implemented in the ‘lme4’ R package (v2.0-6; **Bates et al., 2015**), with mapping score categories as a fixed effect and mapping cell pairs as crossed random intercepts, to account for non-independence of repeated cell-type comparisons. Similarly, empirical cumulative distribution functions (ECDFs) were produced with an in-house script. *p*-values were corrected for multiple tests with the BH method.

All the GO term enrichments for gene sets in any of the analyses related to the single-cell atlas, were performed with the R package ‘topGO’ using Fisher’s exact test (**Alexa and Rahnenführer, 2024**) and the ‘elim’ algorithm (**Alexa et al., 2006**). GO terms were annotated via eggNOG-mapper v3.0.0 (**Cantalapiedra et al., 2021**) using orthology assignments from the eggNOG 7 database (**Hernández-Plaza et al., 2026**) for all the genes showing expression in at least one cell of the single-cell atlas (gene universe).

### Comparative genomics

#### Annotation of *Sycon ciliatum* genome

The chromosome-scale genome assembly of *Sycon ciliatum* (ocSycCili1.1; GenBank GCA_964019385.1) was used as reference to map scRNA-seq reads. To annotate the genome, we used the soft-masked poriferan genomes and gene models generated by the Aquatic Symbiosis Genomics (ASG) consortium. After *de novo* repeat annotation and masking with RepeatModeler2 (**Flynn et al., 2020**) and RepeatMasker, respectively, gene models were predicted with BRAKER3 (**Gabriel et al., 2024**). Both transcript and protein evidence was incorporated by combining: (i) RNA-seq reads from the NCBI Sequence Read Archive using VARUS (**Stanke et al., 2019**); (ii) protein sequences as found in UniProt (restricted to Porifera; accessed on 30/01/2024); (iii) first-round BRAKER predictions from the other ASG poriferan genomes; (iv) the predicted proteomes of the hexactinellid *Aphrocallistes vastus* (**Francis et al., 2023**) and the homoscleromorph *Oscarella lobularis* (**Vernale et al., 2021**). The resulting annotation contained 13,846 genes encoding 16,223 transcripts. Since the BRAKER3 models did not include UTRs and the 10X Genomics 3′ libraries are strongly biased towards the 3′ ends of transcripts, we extended the 3′ UTRs using publicly available bulk RNA-seq data. We downloaded paired-end RNA-seq runs with the SRA Toolkit and aligned them to the soft-masked genome with STAR (v2.7.11a; **Dobin et al., 2013**). Only runs with at least 60% uniquely mapped reads were merged into a single alignment and used to add or extend 3′ UTRs using peaks2utr (**Haese-Hill, Crouch and Otto, 2023**). Gene model annotation (including preferred gene names, KEGG terms, and Pfam domains) were assigned with: (i) eggNOG-mapper (v2.1.12 ; **Cantalapiedra et al., 2021**) against the eggNOG 5.0 database (**Huerta-Cepas et al., 2019**); (ii) DIAMOND blastp (**Buchfink, Reuter and Drost, 2021**) against UniProtKB/Swiss-Prot (accessed on March 2024) and the previously published *S. ciliatum* proteome (**Fortunato et al., 2014**); (iii) hmmsearch from HMMER v3.4 (**Eddy, 2011**) against Pfam-A (**Mistry et al., 2021**).

#### Source data and proteome prediction

A comprehensive taxon set of 116 species representing metazoan diversity and relevant unicellular outgroups was compiled from NCBI Datasets (**O’Leary et al., 2024**), EukProt (**Richter et al., 2022**), and other publicly available repositories (**Tessler et al., 2022**). The resulting dataset included 59 Bilateria, 6 Cnidaria, 39 Porifera, and 5 Placozoa, alongside 7 non-metazoan opisthokonts. Pre-existing proteomes were utilized where possible; for remaining taxa, proteomes were predicted using AUGUSTUS v3.5.0 (**Stanke et al., 2006**) by applying the most appropriate taxonomically matched training model. Data sources, lineage information, and prediction status for all species are detailed in **Table S11** and **Data S11**.

#### Construction of a time resolved poriferan species tree

Conserved single-copy orthologs of the BUSCO database (**Manni et al., 2021**) were used to construct a concatenated multi-gene alignment. Proteomes were first screened with BUSCO v6.0.0 using the metazoa_odb12 lineage dataset, genes classified as single-copy, fragmented, or multi-copy (where duplicate sequences collapsed to a single representative following exact sequence dereplication) were retained for each species, (**Data S12**). Each BUSCO ortholog was then aligned independently with MAFFT v7.52 (**Katoh et al., 2019**) using the L-INS-i algorithm, individual alignments were concatenated into a partitioned alignment after inserting gap-only sequences for absent taxa. Prior to phylogenetic inference, a guide tree was constructed that enforced the monophyly of the major eukaryotic groups and a published topology of Demospongiae (**Figure S14**; **Data S12**; **Rossi et al., 2026**). Maximum-likelihood (ML) phylogenetic inference was then performed with IQ-TREE v3.0.1 (**Wong et al., 2026**), using ModelFinder Plus (**Kalyaanamoorthy et al., 2017**) to select the best-fitting substitution model for each gene partition and the ‘merge’ algorithm to combine partitions with similar evolutionary properties (**Data S13**). The resulting species tree, together with clade-specific subsets derived from it, were used for the species tree in further analyses. The complete species tree is provided in **Figure S15**.

The poriferan clade was extracted from the inferred species tree and calibrated using divergence-time constraints derived from a previously published poriferan phylogeny (**Rossi et al., 2026**). The concatenated alignment used to infer the species tree was restricted to the taxa in this subset and converted to PHYLIP format compatible for analysis with MCMCTree v4.10.0 (**dos Reis and Yang 2019**; **Data S14**). Divergence times were estimated in MCMCTree using four independent runs under an LG+G4 substitution model. The substitution model was selected based on ModelFinder Plus, restricted to models compatible with MCMCTree. Each chain was run with a burn-in of 10,000 generations, followed by sampling every fifth generation until 50,000 samples had been collected. The independent runs showed concordant estimates of node ages, after combining runs the effective sample sizes (ESS) for node ages exceeded 200 for all except two near terminal nodes, which had ESS values of 170.5 and 95.1, respectively. Figures showing the tree calibration placement (**Figure S16**), chain convergence (**Figure S17**), and node ESS (**Figure S18**), and 95% confidence interval for node ages (**Figure S19**) are found in the **Document S1 — Supplementary Information**.

#### Single gene tree generation, reconciliation and ortholog extraction

Orthogroups were inferred from predicted proteomes using OrthoFinder v3.0.1 (**Emms and Kelly 2019**), with pairwise sequence similarity searches performed using Diamond v2.1.24.178 (**Buchfink et al., 2015; Emms and Kelly 2019**) and orthogroup clustering conducted with the Markov Cluster Algorithm (MCL v22-282) using an inflation parameter of 1.1 (**Data S15**). ML gene trees for each orthogroup were inferred with IQ-TREE v3.0.1 using ModelFinder Plus for substitution model selection. Gene trees were subsequently reconciled against the inferred species tree using AleRax v1.4.0 (**Morel et al., 2024**). Following reconciliation, a taxon occupancy filter was applied to remove sparse orthogroups and those considered unlikely to provide robust evolutionary inferences (**Data S16**). The remaining high-quality orthogroups (**Data S17**) were subjected to a joint AleRax reconciliation analysis (**Data S18**) and reformatted for analysis with Count v25 (**Csűrös, 2026**) to estimate gene gain, loss, and duplication events across the species tree (**Data S18–S19**).

#### GO term and protein domain analyses

GO enrichments for the comparative genomics analyses were restricted to orthogroups represented by passing, resolved gene trees. Protein sequences were functionally annotated using eggNOG-mapper (v7; **Hernández-Plaza et al., 2026**). To investigate expansion and contraction of gene-family repertoires containing specific protein domains we use three measures, the per species results of a protein domain HMM search (HMMER v3.3.2; **Eddy, 2011**) which gives the presence and number of that domain in the species proteome, we then repeat this search under the same settings in the subset of passing reconciled gene trees to probe the number of families containing the domain, and their respective copy number at both species tree tips and ancestral states. The latter two measures only capture the fraction of proteome hits which lie in well resolved single gene trees, but are able to provide additional information to the ancestral states of these gene families; the total proteome search helps inform us to counts of superfamilies which would not ordinarily resolve well as single gene trees. For the annotation of gene regulatory networks, we use all passing proteins from the proteome HMM search where passing proteins intersect with our list of cluster marker genes. Protein domain and GO annotation investigations are summarised in **Tables S8–9** and **Data S6–7**.

#### Estimating orthogroup age and paralogy

For orthogroup age analyses we use passing reconciled gene trees, and estimate the presence or absence of an orthogroup at an ancestral state with a majority rule in Count using the per species model derived from the passing reconciled orthogroups. For each node under the species tree we then compared lists of present orthogroups to infer the point at which new gene families emerged (**Data S9**). For the detection of recent paralogues and linked orthologs we instead chose to rely on the AleRax reconciled gene trees as they topologically code information about paralogy that is not captured by copy number sums in Count (**Data S20**). Reconciled gene trees were traversed from the root to tips to identify important internal nodes using a ruleset based on the group membership of tip species. Individual resolved single gene trees were then tabulated with the nodes that they contain, and under each node the representative sequences of our species of interest. Finally this information was integrated with the population of expressed marker genes (**Data S21**). Interpretation of this dataset was used to generate our candidate recent paralogues, and our deeper orthogroup pairs.

#### Marker-gene expression networks

Marker genes were used to construct cluster-association networks describing patterns of marker sharing among cell clusters. Genes identified as markers of multiple clusters contributed an edge between each pair of associated clusters, with cluster-to-cluster edge weights representing the number of shared marker genes. Genes restricted to a single cluster were recorded separately as cluster-specific markers. Raw networks were visualised as circos plots (**Figure 3**; **Data S5**). To account for differences in cluster marker repertoire size and individual gene marker breadth, expected connectivity was estimated from 1,000 randomised networks that preserved the number of marker genes associated with each cluster and the number of clusters associated with each marker gene. Observed connections were compared with these expectations using z scores, with positive and negative values indicating greater or lower marker sharing than expected, respectively, empirical P values were corrected for multiple testing using the Benjamini-Hochberg procedure.

To test whether defined gene populations followed the broader marker-network architecture, marker genes were partitioned into a test population and the mutually exclusive remaining marker population as the background, and independent cluster-association networks were constructed for each. Network congruence was measured as the Spearman correlation between corresponding pairwise cluster connections. Statistical significance was evaluated through 1,000 breadth-matched permutations, in each iteration, marker genes were sampled into pseudo-test populations matching the original size and marker breadth distribution of the test population, with all remaining genes serving as the background. This provided an empirical expectation for network congruence while controlling for differences in marker breadth and population size. Individual cluster connections showing greater or lower representation in the test population than expected were identified from the same permutation framework, with empirical *p* values corrected using the Benjamini-Hochberg procedure. Full details of network construction, randomisation, normalisation and differential-edge statistics are provided in the **Document S1 — Supplementary Information**.

## Data availability statement

Codes and scripts for the single cell analysis are available in a dedicated GitHub repository (https://github.com/filonico/sycon_singlecell_analysis), while codes for the comparative genomics analyses are available in **Document S1 — Supplementary Information** and **Supplementary Data**.

Raw scRNA-seq reads will be made publicly available on NCBI upon publication. **Supplementary Data** will be made publicly available in a public repository upon publication.

## Authors’ CRediT contribution

**F.N.**: Formal analysis, Investigation, Data curation, Visualization, Writing – original draft. **C.K.**: Formal analysis, Investigation, Data curation, Visualization, Writing – original draft. **C.L.**: Formal analysis, Investigation, Data curation, Visualization, Writing – review & editing. **M.E.R.**: Conceptualization, Investigation, Data curation, Writing – review & editing. **M.G.**: Formal analysis, Writing – review & editing. **R.K.**: Investigation, Writing – review & editing. **C.R.R.**: Formal analysis, Writing – review & editing. **A.R.**: Supervision, Writing – review & editing. **P.C.J.D.**: Supervision, Writing – review & editing. **J.S.**: Investigation, Writing – review & editing. **V.M.**: Investigation, Writing – review & editing. **D.P.**: Conceptualization, Resources, Project administration, Supervision, Writing – review & editing. **R.F.**: Conceptualization, Resources, Project administration, Supervision, Writing – review & editing.

## Supplementary Information

**Document S1 — Supplementary Information**. Supplementary methods; Figures S1–S19; Tables S1–S11.

## Supplementary Data

**Data S1**. FACS sorting data.

**Data S2**. Library sequencing report.

**Data S3**. Single cell data.

**Data S4**. Enriched GO terms.

**Data S5**. Cluster marker expression uniqueness.

**Data S6**. Gene family repertoire evolution by GO annotation.

**Data S7**. Gene family repertoire evolution by protein domains.

**Data S8**. Gene regulatory networks.

**Data S9**. Inference of gene-family evolutionary age.

**Data S10**. Co-expression patterns of Sycon paralogues.

**Data S11**. Prepared proteomes.

**Data S12**. BUSCO and species tree concatenate construction.

**Data S13**. IQTREE species tree construction.

**Data S14**. MCMCTREE time resolved phylogeny.

**Data S15**. Orthofinder orthogroups and gene trees.

**Data S16**. Filtered orthogroups.

**Data S17**. Filtered orthogroup protein sequences.

**Data S18**. Filtered orthogroup AleRax reconciled gene trees.

**Data S19**. Count AleRax reconstructed ancestral states.

**Data S20**. Filtered orthogroup visualised node calls.

**Data S21**. Filtered orthogroup annotations.

