## Supplementary material for "Cell-type transcriptional identity is weakly conserved across more than 500 million years of sponge evolution": Document S1

### Document S1 – Supplementary Information

Codes and scripts for the single cell analysis are available in a dedicated GitHub repository (https://github.com/filonico/sycon_singlecell_analysis).

#### Supplementary Methods

##### Single cell RNA-sequencing

###### Isolation of single cells

Adult specimens of *S. ciliatum* were collected in Plymouth, Devon (UK). Each individual was washed in a petri dish under a dissection microscope by pipetting artificial sea water (ASW) on the pinacoderm to remove debris and epibionts. Animals were then cut longitudinally to inspect the spongocoel and washed again. Individuals were moved to a clean petri dish, cut into small fragments and put in a 40 µm cell strainer to scrape off spicules from the body walls. Mechanically processed cells were separated from ASW by centrifugation at 600 rcf for 3 minutes in a 15 ml Falcon tube, before resuspension in 10 ml of freshly-prepared ACME solution. The ACME standard protocol (**García-Castro et al. 2021**) was modified to prevent further RNA degradation: firstly, (i) we heat-treated the BSA used in cell buffers (1x PBS 1% BSA) at 60 °C for 30 min; then, to remove RNases, (ii) we added RNase Inhibitor 5 U/ml for quick wash steps and 20 U/ml for storage. For high-quality cell collection, we employed a dual-staining approach: concanavalin A (ConA) 2 µl/ml was used to label the cytoplasm, while DRAQ5 1 µl/ml served as a nuclear counterstain. Cells were sorted using a BD FACS Aria II SORP Cell Sorter equipped with a 100 µm diameter nozzle and cooled to 4 °C to reduce potential heat stress and improve cell viability. The sorting precision was set to “Purify” with a drop-envelope of 1-2. Single-cell suspensions were sorted into a 2-way tube holder, and the gates were established using unstained and single-stained control samples to exclude auto-fluorescent cells. Before the run, the FACS chamber was cleaned with bleach to reduce the risk of contamination. The gates were set to collect ConA+ and DRAQ5+ cells, which represented the high quality cells. FACS data are provided in **Data S1**. Confocal microscopy was used to confirm the specificity and integrity of the staining, through a Zeiss LSM 980 Airyscan2 system at 63x magnification.

###### 10X Genomics Library Preparation and single-cell RNA-sequencing

Sorted cells stored in DMSO were first centrifuged at 4 °C at 1,000 rcf for 3 min and resuspended in 1x PBS supplemented with 0.04% BSA and washed twice. Four biological replicates were processed.

Library preparation was conducted using the 10X Genomics Chromium Next GEM Single Cell 3' Reagent Kit v3.1. Prior to library construction, cell concentration was assessed using a Luna FX7 Cell Counter and adjusted to approximately 500–1500 cells/µl. Approximately 8,000 cells per sample were used to generate single-cell Gel Beads in Emulsion (GEMs), targeting roughly 5,000 GEMs per sample. GEM emulsions were created using the 10X Chromium Controller, followed by cDNA synthesis and library preparation according to the manufacturer's protocol. Both cDNA amplification and library amplification during the PCR indexing stage (using the Dual Index Kit TT Set A, Cat. No. 1000215) were performed for 12 cycles. Quantification of cDNA was carried out with Qubit dsDNA HS assays and D5000 HS ScreenTape on an Agilent Technologies TapeStation 4200, while library quantification utilised Qubit dsDNA HS assays and D1000 ScreenTape on the same platform (**Figure S1**). RNA-seq libraries were prepared following the manufacturer's guidelines and were subsequently sequenced externally by Novogene on the Illumina NovaSeq X Plus platform, utilising 150 bp paired-end reads. Library sequencing QC reports are provided in **Data S2**.

#### Read mapping and single cell data processing

Raw single-cell RNAseq reads were processed with Cell Ranger (v9.0.0; **García-Castro et al. 2021; Zheng et al. 2017**) following the standard software pipeline with default parameters. Briefly, individual sequencing libraries were demultiplexed using Cell Ranger ‘makefastq’ while the reference genome was prepared with Cell Ranger ‘makegtf’ followed by Cell Ranger ‘mkref’. Reads from each library were then mapped individually using Cell Ranger ‘count’ to the annotated *S. ciliatum* genome (see dedicated section below). The resulting Cell Ranger matrices were analysed with Seurat (v4.4; **Hao et al. 2021**). Low quality cells (1500 < nFeature < 10000; nCount > 200) were filtered out, and SCTransform (**Hafemeister and Satija 2019**) was used to scale and normalise each sample count. A PCA was run using variable genes identified by SCTransform, followed by a Harmony correction (**Korsunsky et al. 2019**) for the PCs to remove the batch effect between the libraries. Cells were clustered and a UMAP calculated based on the top 30 PCs and a clustering resolution of 1.2, following the Seurat standard pipeline. Doublet rate was estimated using ‘scDblFinder’ (**Germain et al. 2002**) with default parameters, using computed Seurat clusters and samples as cell grouping variables.

#### Cell cycle scoring

Considering that *S. ciliatum* adult individuals retain gametes and developing early embryos into the mesohyl (i.e., in the body space between the outer pinacoderm and the inner choanoderm), as confirmed by also the cell atlas annotation, we checked whether clustering was affected by the presence of actively dividing cells. We therefore scored and regressed the transcription levels of genes associated with distinct cell cycle phases. Specifically, cell-cycle genes in *S. ciliatum* were identified based on orthologues from *Homo sapiens*, *Drosophila melanogaster*, and *Caenorhabditis elegans* (list of genes obtained from https://github.com/hbc/tinyatlas/tree/master/cell_cycle on 23/01/2025) and orthogroup clustering as inferred by OrthoFinder (v3.0.1b1; **Emms and Kelly 2019**). Cell scoring and regression were performed according to the corresponding vignette of the Seurat package.

#### hdWGCNA analysis

Modules of co-transcribed genes were identified with high-dimensional weighted gene co-transcription network analysis (hdWGCNA; **Morabito et al. 2023**) on unintegrated raw count matrices. We first constructed metacells by aggregating cells within each combination of replicate and Seurat cluster, excluding groups containing fewer than 10 cells (min_cell = 10) and requiring a minimum of 10 cells per metacell (k = 10). We then conducted the hdWGCNA analysis following a standard pipeline on variable features as previously computed by Seurat. A GO-term enrichment analysis was run on genes defining each co-transcription module, following the pipeline detailed below.

#### RNA velocity estimation

Dynamics of RNA velocity were analysed with scVelo (v0.2.5; **Bergen et al. 2020**). The ratio of spliced/unspliced transcripts was estimated with ‘velocyto.py’, and the scVelo AnnData object was produced by integrating the spliced and unspliced count matrices with the Seurat-derived AnnData object. Developmental trajectories were then inferred following the standard scVelo pipeline. Briefly, reads were first filtered to retain genes with a minimum number of counts of 3 (in both unspliced and spliced variants; min_shared_counts = 3) and then normalized and log-transformed. The top 10,000 highly variable genes were selected for downstream processing (n_top_genes = 10000). Mean and uncentered variance gene transcription (i.e., cell moments) were computed for each cell on the first 100 principal components and 30 nearest neighboring cells (n_pcs = 100, n_neighbors = 30). The transcriptional state of each gene per cell and latent times, were then computed by applying the dynamical model with default parameters, followed by RNA velocity estimations.

#### mRNA *in situ* hybridization chain reaction (HCR)

Upon collection, samples for HCR were left in aerated ASW overnight, in order to allow a better cleaning of the spongocoel and the radial canals from debris. Larger samples were dissected into transverse cross-section chunks and rapidly immersed in a fixative solution (100 mM MOPS, pH 7.5; 0.5 M NaCl; 2 mM MgSO4; 4% paraformaldehyde, 0.05% glutaraldehyde; Fortunato et al. 2012), while smaller samples were fixed in their entirety. Fixation proceeded at 4 °C overnight. Fixed samples were dehydrated in a graded series of methanol (25%, 50%, and 75% in 1x PBS) for 30 minutes each, and then stored in pure methanol at −20 °C until usage. For fixation, dehydration, and storage, the volume of solutions used was no less than three times the volume of the samples.

For HCR, fixed sample chunks were manually dissected in methanol to obtain thin transverse sections or specific animal parts (e.g., the oscular region) just before usage. HCR was then performed following **Voigt et al. 2025** with modifications. Sections were rehydrated with a graded series of ice-cold methanol (75%, 50%, and 25% in 1x PBS with 0.1% Tween-20 [PBST]) at 4 °C for 5 minutes each, and then washed thrice with PBST for 10 minutes at room temperature (RT). Samples were briefly permeabilized with 7.5 µg/mL proteinase K for 15 minutes at 37 °C under gentle rocking, followed by post-fixation with fixative solution at RT for 30 minutes. HCR was carried out with reagents manufactured by Molecular Instruments and following standard protocols. Probe and amplifier lists can be found in **Table S10**. Processed samples were incubated for 30 minutes with 1:500 DAPI solution in PBS and then mounted on glass slides with anti-fade mounting medium (90% glycerol; 0.1% of 20% n-propyl gallate in PBS). Images were acquired on a Zeiss LSM 980 Airyscan 2 confocal laser scanning microscope and processed with Fiji v2.16.0 to produce maximum projections of z-stacks.

#### Mapping of the *Spongilla lacustris* single cell atlas to the genome

Reads (BioProject PRJNA556727) were downloaded from NCBI using the ‘fastq-dump’ utility (v2.10.0) from the NCBI ‘sra-tool’ package. R2 reads were merged into a single fastq file and mapped against the reference genome using STAR with the default parameters. The obtained bam files were then used in combination with the *S. lacustris* genome annotation file (GCA_949361645.1; **Leys et al. 2025**) to run peaks2utr and extend gene models on the 3’ end, as previously detailed for *S. ciliatum*. The 3’-extended gff file was converted to gtf using the AGAT toolkit (v0.8.0; **Dainat et al. 2020**), and then used to map individual single-cell RNAseq libraries to the genome using Cell Ranger as before. A merged count matrix was obtained using Cell Ranger ‘aggr’ and analysed with a Seurat pipeline. No batch effect correction was necessary. Cells were filtered to remove low-quality cells (200 < nFeature < 2500; 200 < nCount_min < 10000). The UMAP reduction was calculated on the first top 30 PCs, while clusters were computed with a resolution of 1 (**Figure S8**). Cluster identity was assessed based on marker genes as per **Musser et al. (2021)**.

#### SAMap integration

To run SAMap (v3.0.1; **Tarashansky et al. 2021**), we first retrieved the available single-cell atlases of the two demosponge species: *Spongilla lacustris* (**Musser et al. 2021**) and *Amphimedon queenslandica* (**Sebé-Pedrós, Chomsky, et al. 2018**). The *S. lacustris* scRNA-seq reads were re-mapped against the new genome assembly as detailed before and then processed with a standard Seurat pipeline: after filtering out low quality cells (200 < nFeature_RNA < 2500; 200 < nCount_RNA < < 10.000), the count matrix was transformed with SCTransform and cells clustered using the first 30 principal components. No integration of libraries was needed, as noted already in the original publication (**Musser et al. 2021**). The scRNA-seq count matrix for adult *A. queenslandica*, as well as cell meta-data (including metacell assignment), was obtained from the source publication (dataset GSM3021561 on GEO NCBI). Low-quality cells had already been filtered out from source data, so no preprocessing was applied (**Figure S9**). Metacells were annotated after **Sebé-Pedrós, Chomsky, et al. (2018)**. Gene sequence identifiers for *S. lacustris* and *A. queenslandica* were modified with in-house scripts to match identifiers of the scRNA-seq datasets, and an all-versus-all blastp between the three species was run using Diamond (v2.1.11; **Buchfink, Reuter and Drost, 2021**) with an e-value threshold of 1e-6. SAMap was used to integrate the three sponge single-cell atlases, using blastp results and raw counts matrices. Batch effect on the *S. ciliatum* raw count matrix was corrected as before using Harmony, following the implementation in the SAM algorithm (**Tarashansky et al. 2019**). The resolution parameter for the Leiden clustering was set to 3 (default), and the number of SAMap alignment iterations to 6 to ensure convergence. Integration was performed both with pairs of species and with all the three species together, thus producing a single joint manifold. In the latter case, the ‘pairwise’ mode was used (default). After integration, mapping scores were calculated for cell precomputed clusters with the SAMap function ‘get_mapping_scores’, while gene pairs connecting cell clusters were extracted with the ‘GenePairFinder.find_all’ function. Both mapping scores and connecting gene pairs were extracted and averaged on the top 100 highest-scoring cells per cluster. Mapping scores and gene pairs were also obtained with the same parameters on the Leiden clusters as returned by SAMap on the integrated manifold. This allowed us to obtain cell clusters that are homogeneous among the various species and independent of pre-computed major cell identities.

### Comparative genomics

#### Annotation of the *Sycon ciliatum* reference genome

We used the chromosome-scale genome assembly of *Sycon ciliatum* (ocSycCili1.1; GenBank GCA_964019385.1) from the Wellcome Sanger Institute Tree of Life programme as the reference for read mapping and gene annotation. The assembly is 539.6 Mb long in 618 scaffolds. BUSCO v3 (**Waterhouse et al., 2018**) found it 68.5% complete against the metazoa_odb10 lineage (n = 954) and 78.8% complete against eukaryota_odb10 (n = 255).

We used the soft-masked genome and the gene models generated by the Aquatic Symbiosis Genomics (ASG) consortium for its Porifera genomes. Repeats were first identified de novo with RepeatModeler2 (**Flynn et al., 2020**) using the LTR structural prediction (`-LTRStruct`). The genome was then soft-masked with RepeatMasker (`-xsmall`; **Smit, Hubley and Green, 2013**) using the species-specific repeat library. Gene models were predicted with BRAKER3 (**Gabriel et al., 2024**) in ETP mode, with metazoa_odb10 as the BUSCO lineage. As transcript evidence, RNA-seq reads were selected from the Sequence Read Archive with VARUS (**Stanke et al., 2019**) and aligned with HISAT2

(**Kim et al., 2019**). The protein evidence combined four sources: (i) all Porifera proteins in UniProt (accessed on 30/01/2024); (ii) first-round BRAKER predictions from the other ASG poriferan genomes; (iii) and the proteomes of the hexactinellid *Aphrocallistes vastus* (**Francis et al., 2023**) and the homoscleromorph *Oscarella lobularis* (**Vernale et al., 2021**). The resulting annotation contained 13,846 genes encoding 16,223 transcripts.

The BRAKER3 models did not include UTRs. Because 10x Genomics 3′ libraries are strongly biased towards the 3′ ends of transcripts, many reads would fall outside the annotated gene bodies and go uncounted. We therefore extended the 3′ UTRs using publicly available bulk RNA-seq data. We downloaded paired-end RNA-seq runs with the SRA Toolkit and assessed their quality with FastQC (**Andrews, 2010**) and MultiQC (**Ewels et al., 2016**). The runs were aligned to the soft-masked genome with STAR v2.7.11a (**Dobin et al., 2013**), and only runs with at least 60% uniquely mapped reads were kept. We merged the 55 retained alignments with SAMtools v1.17 (**Danecek et al., 2021**). We converted the BRAKER3 annotation from GTF to GFF3 with AGAT v1.2.0 (**Dainat, 2023**). We then added or extended 3′ UTRs with peaks2utr in `--extend-utr` mode (**Haese-Hill, Crouch and Otto, 2023**), which gave 12,376 of the 16,223 transcripts (76.3%) a 3′ UTR. We added gene and transcript identifiers into the attribute field with a custom Python script, and converted the annotation file back to GTF with AGAT. We built the reference for Cell Ranger v7.2.0 (10X Genomics) from this GTF and the soft-masked genome.

We assigned preferred gene names, KEGG terms and Pfam domains by orthology with eggNOG-mapper v2.1.12 (**Cantalapiedra et al., 2021**) against the eggNOG 5.0 database (Huerta-Cepas et al., 2019). It ran in Diamond mode with the options `--sensmode very-sensitive`, `--go_evidence all` and `--target_orthologs all`, and annotated 11,306 proteins (81.7%). We also searched the proteome with Diamond blastp in `--very-sensitive` mode (**Buchfink, Reuter and Drost, 2021**) against UniProtKB/Swiss-Prot (March 2024; 571,282 sequences) and against the previously published *S. ciliatum* proteome (**Fortunato et al., 2014**). In total, 9,925 proteins (71.7%) had a Swiss-Prot hit at an e-value of 1e-5 or lower. We identified protein domains with hmmsearch from HMMER v3.4 (**Eddy, 2011**) against Pfam-A (**Mistry et al., 2021**). At a full-sequence e-value below 1e-5, 10,622 proteins (76.7%) carried at least one Pfam-A domain. We identified candidate transcription factors with further hmmsearch runs against two collections of DNA-binding-domain profiles, `TFDB_All.hmm` and `PFAM_HMM_Najle23.hmm` (**Najle et al., 2023**). We predicted transmembrane helices and signal peptides with Phobius v1.01 (**Käll, Krogh and Sonnhammer, 2004**). 3,252 proteins (23.5%) had at least one transmembrane helix, and 2,676 (19.3%) had a signal peptide.

#### Source data and proteome prediction

The majority of species included in our dataset were represented by publicly available proteomes. For species lacking suitable protein predictions, proteomes were predicted using AUGUSTUS and are provided in **Data S11**. Genome and proteome retrieval and, where required, protein prediction were performed using a custom script, `NCBI_FISH.sh`. Briefly genome accessions were supplied as an input list recovered using the SRA Toolkit. To reduce prediction time, AUGUSTUS was executed using parallel-augustus, which distributes predictions across individual FASTA records and subdivides long genomic sequences into overlapping regions. AUGUSTUS model selection was performed by recovering the NCBI Taxonomy identifier for each genome and comparing its taxonomic lineage against available AUGUSTUS models; the model sharing the greatest number of taxonomic ranks with the target species was selected. Proteomes were subsequently converted to a consistent project-wide sequence-naming scheme using `build_pooled_proteome.sh`. Protein identifiers comprised the binomial species name followed by a unique numerical identifier, separated by underscores. Correspondence between project identifiers and the original protein resources is provided in translation_table.tsv.

#### Species tree generation

Prior to BUSCO analysis, exact duplicate protein sequences were removed with CD-HIT (`-c 1.0`), as identical duplicates do not disrupt concatenated species-tree alignment construction. Dereplicated proteomes were analysed with BUSCO using default parameters (`run_busco.sh`). BUSCO representation across species was tabulated using busco_matrix.sh, and the resulting occupancy matrix was used by `build_concat.sh` to construct the concatenated alignment described in the main Methods. IQ-TREE 3 was used to infer the species phylogeny. Constraint trees were used during final tree estimation (**Figure S14**). Unconstrained analyses recovered Porifera as monophyletic and broadly reproduced the topology of the final species tree, but several internal nodes within Demospongiae received low support. Because the phylogeny was subsequently time-calibrated using the topology and calibrations of (**Rossi et al. 2026**), the demosponge topology was constrained to match that study.

#### Time-resolved phylogeny

Prepared concatenated alignments and calibrated species trees were supplied to MCMCTree using `run_mcmctree.sh`. Four independent chains were run in parallel, after which their results were combined for assessment of convergence and generation of summary statistics and visualisations.

#### Orthogroup analysis

Although the primary focus of this study was the evolution of Porifera, estimation of the ancestral gene repertoire of the last poriferan common ancestor and identification of orthologous relationships across Metazoa required orthogroups containing non-poriferan species to be retained. From the complete dataset of 116 species, OrthoFinder inferred more than 500,000 orthogroups. To maintain computational tractability, subsequent analyses were restricted to initial orthogroups containing at least one poriferan sequence or a metazoan outgroup sequence. This retained the information necessary to estimate gene-family repertoires at the poriferan and metazoan ancestral nodes.

#### Taxon occupancy filter

Orthogroups were filtered for taxonomic occupancy before ancestral reconstruction to remove sparsely represented families while retaining well-supported lineage-restricted gene families (`tree_aware_orthogroup_metrics.py`; `classify_tree_aware_orthogroups.py`). Orthogroups were retained when either overall tip occupancy was ≥0.25 or occupancy within a retained phylogenetic split was ≥ 0.5. The latter criterion accounts for phylogenetically structured gene loss: absence from multiple descendant species following a loss in their common ancestor represents a single evolutionary loss rather than independent losses from every descendant tip. Orthogroups passing this filter were eligible for Count analyses. Reconciled gene trees were additionally screened for anomalous taxonomic distributions using inspect_taxonomic_anomalies.py. Two-species, two-tip orthogroups were retained for Count but excluded from AleRax reconciliation, which required at least three tips per orthogroup. Taxon-occupancy reports were generated for individual orthogroups using `render_tree_aware_orthogroups.py`, with the above filter metrics and representative passing and failing cases as well as the total set are available at **Data S15–17**.

#### Orthogroup analysis

Following taxon-occupancy and individual AleRax reconciliation quality filtering, 26,687 orthogroups were retained for direct comparison between Count and AleRax. These contained at least three sequences representing a minimum of two species. Count input tables were generated from the filtered orthogroups using `build_count_family_table.py`, while joint AleRax family files were generated using `build_joint_alerax_families.py`. AleRax event counts from individually reconciled gene trees were summarised using `alerax_sum_events.py` and mapped to the species-tree node scheme using `alerax_index_species_nodes.py`. Complete Count reconstructions and summarised AleRax outputs are provided in **Data S19**.

Count analyses were performed both using the complete filtered dataset and a Porifera-focused subset. The latter comprised 21,288 orthogroups following exclusion of families lacking poriferan representatives or failing the minimum species-representation criteria. Analyses using the complete species tree and the Porifera-only dataset produced similar ancestral repertoire estimates at internal poriferan nodes, but restricting Count to Porifera shifted inferred gene-family origins towards more recent nodes because deeper ancestral states were absent. Consequently, subsequent Count analyses used reconstructions performed across the complete species tree, from which poriferan nodes were subsequently extracted. AleRax analyses performed using joint and individual reconciliation produced equivalent results, supporting the use of individually reconciled gene trees in downstream orthogroup analyses. Summarised ancestral gene-family repertoires for key nodes and sensitivity analyses comparing alternative reconstruction datasets are provided in **Table S6**, and **Data S19**.

#### Identification of evolutionary nodes in reconciled gene trees

Evolutionary nodes of interest were identified within reconciled gene trees using `node_calling_pipeline.sh`. For each orthogroup, the topology of the reconciled gene tree was interrogated against the species represented among its descendant sequences to identify gene-tree nodes corresponding to a table of predefined node definitions (`targets.tsv`). Target nodes included the last metazoan common ancestor (LMCA), last poriferan common ancestor (LPCA), and selected ancestral nodes within Porifera, allowing gene-family histories to be related consistently to the corresponding nodes of the species tree. Node assignments and their supporting descendant sequences were recorded in `node_call_results.tsv`. The resulting calls retained the gene-tree node identifier, its parent node, support, number and identity of descendant species and sequences, representation of major taxonomic groups, and whether the predefined requirements for the target node were satisfied. For analyses requiring particular extant species, the node-calling output additionally recorded descendant genes from selected reference taxa, including *Sycon ciliatum*, *Spongilla lacustris*, *Nematostella vectensis* and *Hydra vulgaris*. This allowed reconciled gene-tree histories to be queried using explicit phylogenetic predicates rather than assigning evolutionary origin from orthogroup membership alone. The resulting `node_call_results.tsv` was subsequently used to identify orthologous relationships and to select lineage-specific gene-family histories, including the recent calcarean in-paralog families; these data are collected at **Data S20**.

#### Recovering near-tip gains and homology-group sizes

AleRax reconciliation was restricted to gene trees containing at least three tips and therefore did not capture gene-family gains represented by single-copy genes shared between only two species. This can underestimate gene-family repertoire size towards the tips of the species tree because losses remain represented while these recent gains are absent. Two-sequence orthogroups could, however, be analysed using Count. We therefore identified an additional 4,375 two-sequence orthogroups that passed the taxon-occupancy filter and analysed these separately using Count (`04_recover_two_species_orthogroups.py`). Ancestral states for these families were estimated under a Dollo parsimony model, and two-tip families requiring more than two loss events were rejected. Passing two-tip families were subsequently added to the main Count dataset when calculating gene-family repertoire sizes and gains towards terminal regions of the species tree. Because these families are phylogenetically restricted, their inclusion does not alter ancestral repertoire estimates at deeper nodes.

#### Protein domain analyses

Protein-domain analyses primarily used profile hidden Markov models (HMMs) obtained from PFAM, supplemented with custom HMMs representing transcription-factor families derived from AnimalTFDB4 (Shen et al. 2023). HMM searches were performed against the complete proteomes of all species. For the comparative analyses described here, individual domain hits were retained when the domain independent E-value (i-E-value) was $\leq 1 \times 10^{-10}$ and the aligned region covered ≥50% of the HMM. Domains were additionally assigned to broader functional categories used in subsequent analyses, including transcriptional regulation, protein kinases, protein phosphatases, cell signalling, epigenetic regulation, extracellular matrix, ubiquitination and post-transcriptional regulation (**Table S8**).

Protein-domain repertoires were quantified using three complementary measures: (i) ‘Proteome’ represents the total number of proteins containing a qualifying domain identified directly by HMM search of each complete proteome. For orthogroups represented among successfully filtered gene families; (ii) ‘Copies’ represents the number of domain-associated gene copies; (iii) ‘Families’ represents the number of distinct orthogroups containing that domain. Comparison of these measures allowed changes attributable to expansion within existing gene families to be distinguished from changes in the number of independently represented gene families. Because some particularly large and complex gene families were excluded during filtering or could not be successfully reconciled, proteome counts additionally provided an orthogroup- and reconciliation-independent measure against which expansion patterns recovered from the gene-family analysis could be assessed. Differences in proteome domain representation among the four major poriferan lineages (Calcarea, Homoscleromorpha, Hexactinellida and Demospongiae) were assessed independently for each domain using a Kruskal–Wallis test (`proteome_global_statistics.tsv`).

Pairwise differences between classes (i,e. sponge lineages) were evaluated using Dunn tests, with the six pairwise $p$-values for each domain corrected using the Benjamini–Hochberg procedure.

Cliff's δ was additionally calculated as a pairwise effect-size measure, with positive values indicating greater domain representation in the first class than the second. Domains showing lineage-associated differences in the complete-proteome analysis were subsequently examined by ‘Copies’ and ‘Families’ within the filtered orthogroup dataset.

To identify orthogroups associated with each selected domain, qualifying protein-domain annotations were mapped to orthogroups and queried using query_orthogroup_annotations.py. Orthogroups were retained where more than 50% of their constituent proteins carried the corresponding domain annotation (`--majority-only --majority-threshold 0.5`; strictly > 0.5). Species-specific copy-number matrices for these identified domain-associated orthogroups were generated using `build_count_family_table.py`. Thirty candidate domain populations were identified using this procedure; Homeobox and RHD were excluded from subsequent ancestral reconstruction because resolved gene trees were unavailable, leaving 28 domain populations for analysis. Ancestral species tree node Copies and Families were reconstructed using Count, and ancestral values and observed tip values are collated in `Count_HMM_size_matrix.tsv`. Lineage-level comparisons and visualisations were generated using `render_count_copy_and_og_stats.py`.

#### GO term analysis

GO annotations were evaluated at the orthogroup level within the filtered orthogroup dataset. Protein sequences were functionally annotated using eggNOG-mapper v7 (**Hernández-Plaza et al. 2026**), and protein-level GO annotations were mapped to orthogroups in the shared filtered orthogroup annotation resource. GO-associated orthogroups were retrieved using `query_orthogroup_annotations.py` and a majority-member rule, retaining an orthogroup when more than 50% of its annotated constituent proteins carried the corresponding GO term. Each qualifying orthogroup was therefore treated as a single gene family carrying that functional annotation. For each selected GO category, species-specific copy-number matrices were generated using `build_count_family_table.py` and ancestral gene-family repertoires were reconstructed using Count. As with the HMM analysis above, ‘Copies’ represents the summed number of genes belonging to GO-associated orthogroups represented at a species-tree tip or ancestral node, whereas ‘Families’ represents the number of distinct GO-associated orthogroups represented at that node. Analysis of orthogroups was performed with Count, reconstructed ancestral values were collated with observed tip values in `Count_GO_size_matrix.tsv`, and lineage-level comparisons and visualisations were generated using `render_count_copy_and_og_stats.py`. Statistical comparisons among poriferan lineages used Kruskal–Wallis tests followed by pairwise Dunn tests with Benjamini–Hochberg correction.

#### Inference of gene-family evolutionary age

Evolutionary ages of orthogroups were inferred from ancestral gene-family presence reconstructed using Count. For each numerical internal node of the species tree, an orthogroup was considered present when its reconstructed probability of presence was >0.5. Branch-specific gene-family origins were identified by comparing the orthogroup repertoire inferred at each node with that of its immediate ancestral parent: an orthogroup present at the descendant node but absent from its parent was assigned as originating on the intervening branch. These assignments represent inferred origins supported by the ancestral-presence reconstruction rather than absolute estimates of when gene families originated. For downstream analyses, branch-specific origins were grouped into evolutionary intervals relative to the principal ancestral nodes used throughout the study: families predating the last metazoan common ancestor (pre-LMCA), families inferred to originate at the LMCA, families arising between the LMCA and last poriferan common ancestor (LPCA), families associated with the LPCA, and successive lineage-specific intervals leading to Sycon ciliatum and Spongilla lacustris. The resulting orthogroup populations and their corresponding focal-species genes were compiled in `from_count_orthogroup_presence.tsv`. These evolutionary-age assignments are conditional on the species tree, taxon sampling, orthogroup filtering and Count model used in this study.

#### Integration of cell-cluster markers with orthogroup evolutionary histories

Evolutionary ages of orthogroups were inferred from ancestral gene-family presence reconstructed using Count. For each numerical internal node of the species tree, an orthogroup was considered present when its reconstructed probability of presence was >0.5. Branch-specific gene-family origins were then identified by comparing the orthogroup repertoire inferred at each node with that of its immediate ancestral parent: an orthogroup present at the descendant node but absent from its parent was assigned as originating on the intervening branch. These assignments therefore represent the earliest branch on which ancestral presence was supported by the Count reconstruction, rather than an absolute estimate of the time at which a gene family originated. For downstream analyses, branch-specific origins were grouped into evolutionary intervals relative to the principal ancestral nodes used throughout the study, including families predating the last metazoan common ancestor (pre-LMCA), families inferred to originate at the LMCA, families arising between the LMCA and last poriferan common ancestor (LPCA), families associated with the LPCA, and successive lineage-specific intervals leading to *Sycon ciliatum* and *Spongilla lacustris*. The resulting orthogroup populations and their corresponding focal-species genes were compiled in `from_count_orthogroup_presence.tsv`. Because these evolutionary-age assignments depend on ancestral-state reconstruction, they are conditional on the species tree, taxon sampling, orthogroup filtering and Count model used in this study.

#### Cell-cluster marker expression uniqueness and co-expression

To examine how marker-gene expression was distributed among cell clusters, marker tables (`joined_with_orthogroup_Seurat.tsv`) were converted into pairwise cluster-association networks (`plot_whole_marker_circos.py`). Marker genes associated with a single cluster were classified as cluster-specific, whereas markers associated with multiple clusters were treated as shared. For markers associated with more than two clusters, all pairwise combinations of represented clusters were counted independently; for example, a marker associated with clusters 3, 5 and 6 contributed to the 3–5, 3–6 and 5–6 relationships. Pairwise counts therefore describe the number of marker genes shared between each pair of clusters, whereas cluster-specific counts describe markers restricted to an individual cluster. These relationships were visualised as Circos networks, with connections between clusters scaled according to the number of shared marker genes and circles associated with individual clusters scaled according to the number of cluster-specific markers (`plot_whole_marker_circos.py`). The procedure was applied independently to the *S. ciliatum* and *S. lacustris* marker datasets. Correlations between the numbers of shared and cluster-specific marker genes were assessed across clusters using Pearson and Spearman correlations.

#### Marker-network congruence and matched repartition tests

To assess whether a defined marker-gene population followed the broader organisation of cell-cluster expression, we partitioned each species’ marker genes into a focal population and its mutually exclusive complement. We constructed a cluster-sharing network for each population: a gene identified as a marker of multiple clusters contributed one count to every unordered pair of those clusters (as above for Circos plots). Network congruence was measured as Spearman’s correlation between focal and complement edge-count vectors across all unique, off-diagonal cluster pairs, including pairs with zero counts (`analyse_marker_subset_network_gene_lists.py`).

We compared the observed correlation with 1,000 random repartitions of the complete marker-gene set for that species. In each repartition, genes were sampled without replacement into a pseudo-focal population matching both the number of focal marker genes and their exact distribution of individual marker breadth; all remaining marker genes formed the pseudo-complement. We reconstructed both networks and recalculated their correlation. The two-sided empirical P value was the proportion of null correlations at least as far from the null mean as the observed correlation, adding one to both numerator and denominator. A correlation below the matched expectation indicates that the focal population reproduces the broader pattern of cluster-pair sharing less closely than expected from its size and marker-breadth distribution. This framework was applied to marker populations defined by functional annotation, gene-family age and gene copy-number history, including recent paralogues. Each focal population was selected using the criteria described in its corresponding Supplementary Methods subsection; statistical correction was performed within the comparison set of each analysis.

#### Functional gene-family expression across cell clusters

To examine the contribution of particular functional gene families to cell-cluster marker repertoires, the integrated marker-gene datasets were subset using the protein-domain annotations described above. Gene families were grouped into broad functional categories associated with transcriptional regulation, protein kinases, protein phosphatases, cell signalling, epigenetic regulation, extracellular matrix, ubiquitination and post-transcriptional regulation. Marker genes assigned to each functional category were used to construct cluster-association networks using the same procedure described above, retaining both cluster-specific markers and all pairwise relationships among clusters sharing a marker gene. Functional-category networks were generated independently for each category.

#### Evolutionary age of cell-cluster marker genes

Cell-cluster marker genes were assigned to the evolutionary-age classes defined above by linking their orthogroup membership to the Count-derived age assignments (`from_count_orthogroup_presence.tsv`). For each cell cluster, the number and proportional contribution of marker genes assigned to each age class were calculated and visualised using `plot_stacked_bar_chart.py`. Cluster-association networks were additionally generated independently for each evolutionary-age class and species using the marker-sharing procedure described above. These networks allowed comparison of cluster-specific and shared marker patterns among gene families assigned to different evolutionary intervals.

#### Evolutionary populations defined by gene copy-number history

We used the filtered AleRax reconciled gene trees and associated node calls described above (`node_calling_pipeline.sh`; `node_call_results.tsv`) to define six evolutionary populations for comparison of gene copy-number history with cell-cluster marker expression. The first comprised gene families inferred to predate the last metazoan common ancestor and retained as single copies in *Sycon ciliatum*, *Spongilla lacustris*, *Nematostella vectensis* and *Hydra vulgaris* (Metazoan 1:1:1:1). We then identified families inferred to be present in the last poriferan common ancestor and classified their copy-number relationships between *S. ciliatum* and *S. lacustris* as 1:1, 1, many:1 or many. The first term refers to *S. ciliatum* and the second to *S. lacustris*; “many” denotes more than one copy in that species. The sixth population comprised recent paralog groups identified from duplication relationships within the lineage leading to the focal sponge species. Unlike the four poriferan-ancestral copy-number categories, this population was defined by the inferred position of duplication and was not restricted to gene families originating at the poriferan root. Recent paralog populations were assembled separately for *S. ciliatum* and *S. lacustris*. For each species, we linked the genes assigned to each population to its cell-cluster marker table (`joined_with_orthogroup_Seurat.tsv`). Marker recovery was calculated against the genes assigned to that population, whereas analyses of marker expression breadth included only genes recovered as markers. Analyses of the combined breadth of paralogues were further restricted to relationships containing at least two marker genes.

#### Individual and family-level cell-cluster expression breadth

For each species, individual marker breadth was defined as the number of cell clusters in which a gene was identified as a significant marker. Genes assigned to an evolutionary population but not recovered as markers contributed to the marker-recovery denominator; they were excluded from breadth calculations. For multi-copy relationships, we additionally measured the combined breadth of their marker paralogues. Relationships containing fewer than two marker genes were excluded from this family-level analysis. For each informative relationship, family union breadth was the number of distinct cell clusters marked by its constituent marker genes. A cluster marked by multiple paralogues from the same relationship was counted once in the union.

To determine whether paralogues collectively marked more or fewer clusters than expected from their individual breadths, we generated matched sets of marker genes from the same species. Each set contained the same number of genes as the focal relationship and matched the individual marker breadth of each constituent paralog. We calculated union breadth for each matched set and compared the observed value with the resulting null expectation (10,000 permutations per relationship. For each informative relationship, we calculated $\Delta$ breadth as its observed union breadth minus the mean union breadth of 10,000 matched resamples. We tested whether the distribution of relationship-level $\Delta$ breadth values differed from zero within each evolutionary population using a two-sided, one-sample Wilcoxon signed-rank test. Each relationship contributed one value, irrespective of its number of genes. We adjusted the resulting $p$ values together across the six testable population-by-species comparisons using the Benjamini–Hochberg procedure (`analyse_evolutionary_expression_breadth.py`; `evolutionary_breadth.family_union_null_population.tsv`).

#### Enrichment of recent-paralog associations within and between cell clusters

We tested whether the cluster overlapping expression of recent *S. ciliatum* paralogues differed from those expected for marker genes with the same individual expression breadths. This analysis used the recent-*Sycon* paralog relationships defined in the copy-number-history analysis above. Of 1,017 relationships, 486 contained at least two marker genes and contributed to the cluster-pair test (`evolutionary_breadth.genes.tsv`; `Sycon_recent_paralog_cluster_pairs.family_summary.tsv`). Within each informative relationship, we enumerated every unordered pair of distinct marker genes. Each gene pair contributed once to every distinct, unordered pair of clusters obtained by combining the two genes’ marker-cluster assignments. Contributions were summed across relationships to form the observed cluster-pair matrix. A diagonal entry represents two paralogues marking the same cluster; an off-diagonal entry represents paralogues marking different clusters. We then generated 10,000 matched matrices. For each relationship in each resample, we drew distinct marker genes from the species-specific empirical marker pool, matching the number of marker genes and the exact individual marker breadth of each constituent paralog. We then recalculated its gene-pair contributions and summed them across relationships. Sampling was without replacement within a matched relationship; the same marker gene could be sampled independently for another relationship. The null therefore retained the number of informative relationships, their marker-gene counts and each constituent gene’s breadth while allowing their cluster assignments to vary (`analyse_recent_paralog_cluster_pair_enrichment_sycon_order.py`). For each cluster pair, enrichment or depletion was assessed against its distribution across the 10,000 matched matrices. Upper-tail and lower-tail probabilities were determined for every cluster pair as the fraction of matched matrices yielding a count greater than or equal to, or less than or equal to, the observed count, respectively. Each fraction was derived using the formula (1 + number of qualifying resamples) / 10,001. Two-sided empirical $p$ values were defined as double the smaller of these two probabilities, bounded by a maximum value of one. Benjamini–Hochberg correction was applied across unique, testable cluster pairs in the matrix, including diagonal entries. A pair was testable when its observed count or null mean exceeded zero. We report observed and mean expected counts, their difference and adjusted q values for each pair. The corresponding z score describes the size of the departure relative to variation among matched matrices.

### Supplementary Figures

#### Figure S1

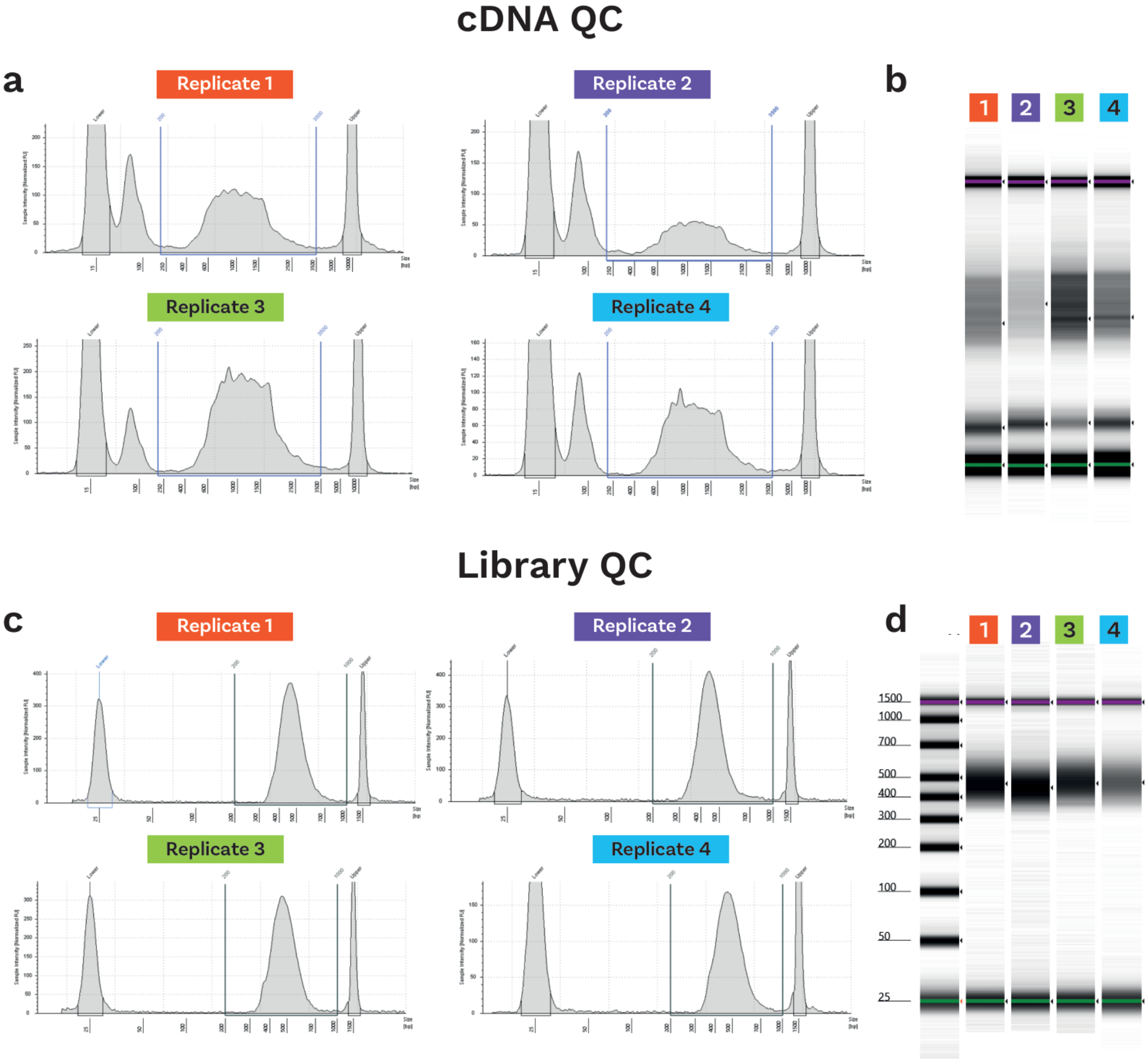


**Figure S1. cDNA and library QC**. **(a)** Electropherogram traces of amplified cDNA from the 10X single-cell RNA-seq capture (replicates 1–4; Agilent Technologies TapeStation 4200 assay). Each trace shows sample intensity (normalized fluorescence units) against fragment size (bp). Vertical lines mark the size range used for quantification. **(b)** Virtual gel image of the cDNA samples from (a), showing the cDNA smear in each lane, and the upper (purple) and lower (green) markers. **(c)** Electropherogram traces of single-cell RNA-seq libraries (replicates 1–4). Each trace shows sample intensity (normalized fluorescence units) against fragment size (bp). Vertical lines mark the size range used for quantification. **(d)** Virtual gel image of the libraries from (c) alongside a DNA size ladder (25–1,500 bp).

### Figure S2

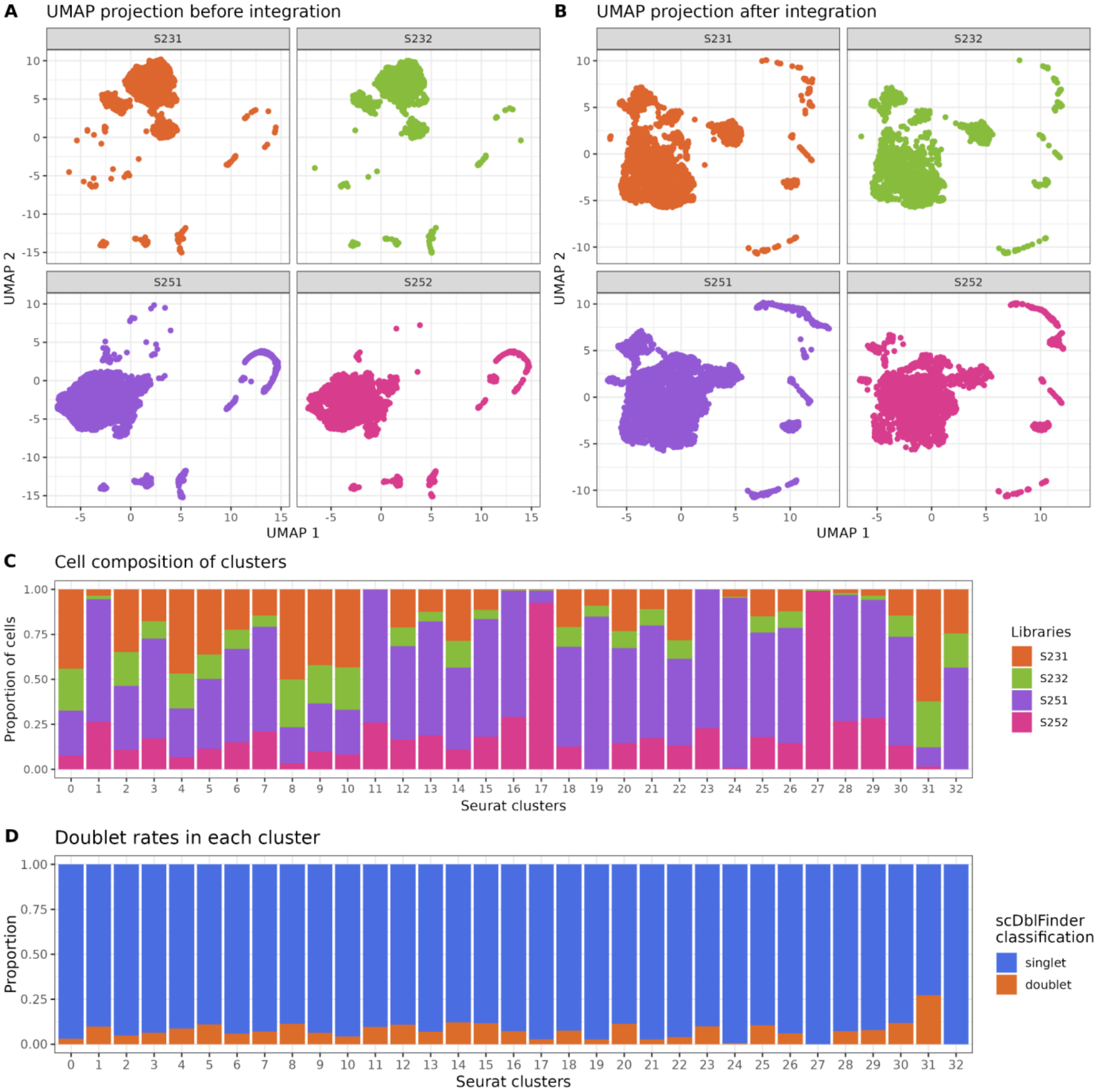


**Figure S2. Differences in cell composition between libraries, and doublet rates. (A)** UMAP projections of the four unintegrated single-cell RNAseq libraries, with individual cells color coded by clusters. **(B)** UMAP projections of the four Harmony-integrated single-cell RNAseq libraries, with individual cells color coded by clusters. **(C)** Library composition of each cell cluster after the Harmony integration. Most clusters are composed of cells originating from the four different libraries, while few (e.g., clusters 17, 24, and 27) are composed of cells mainly deriving from one library. **(D)** Doublet detection rates per cluster, as computed by ‘scDblFinder’.

### Figure S3

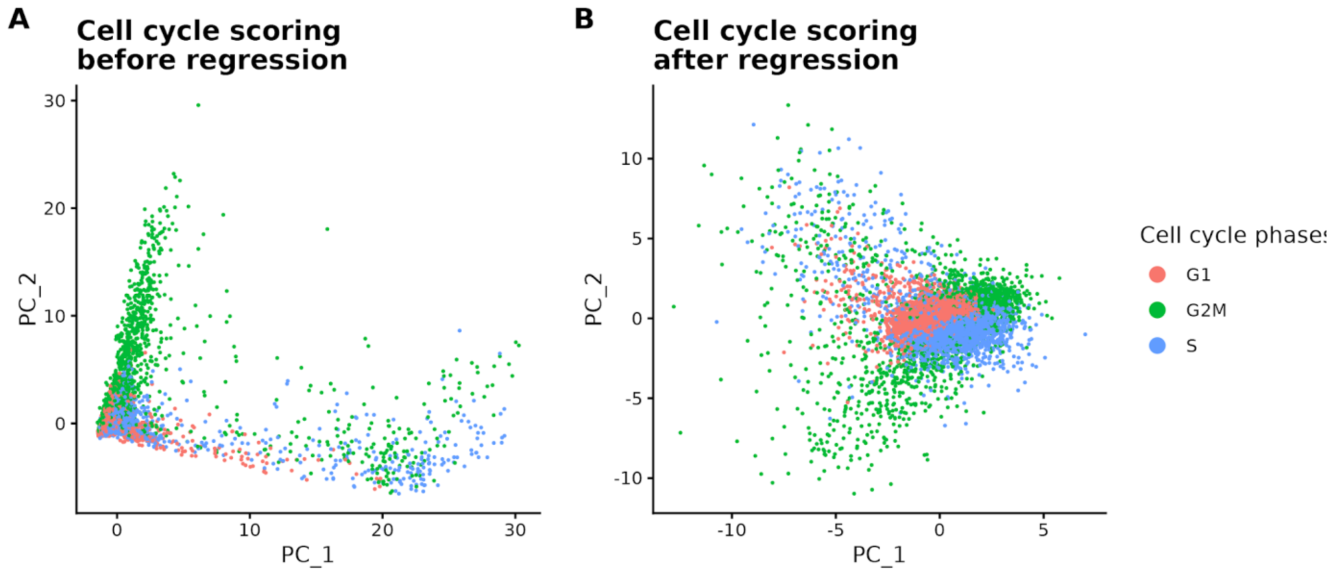


**Figure S3. Cell-cycle scores before and after regression. (A)** PCA of cells before cell-cycle scoring regression. **(B)** PCA of cells after cell-cycle scoring regression. Points are color-coded by cell cycle assignment.

### Figure S4

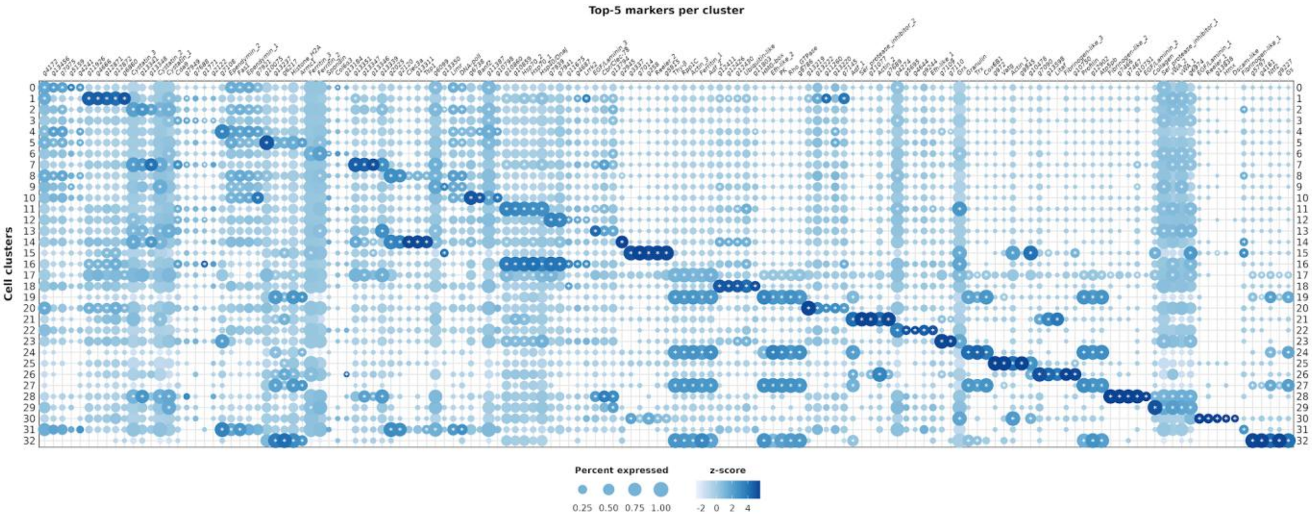



**Figure S4. Transcription levels of the top-5 marker genes per Seurat cluster.** White asterisks within circles denote genes that are significant markers in the corresponding clusters, as returned by the Seurat function ‘FindAllMarkers’. Gene names have been inferred based on InterPro annotation, when available.

### Figure S5

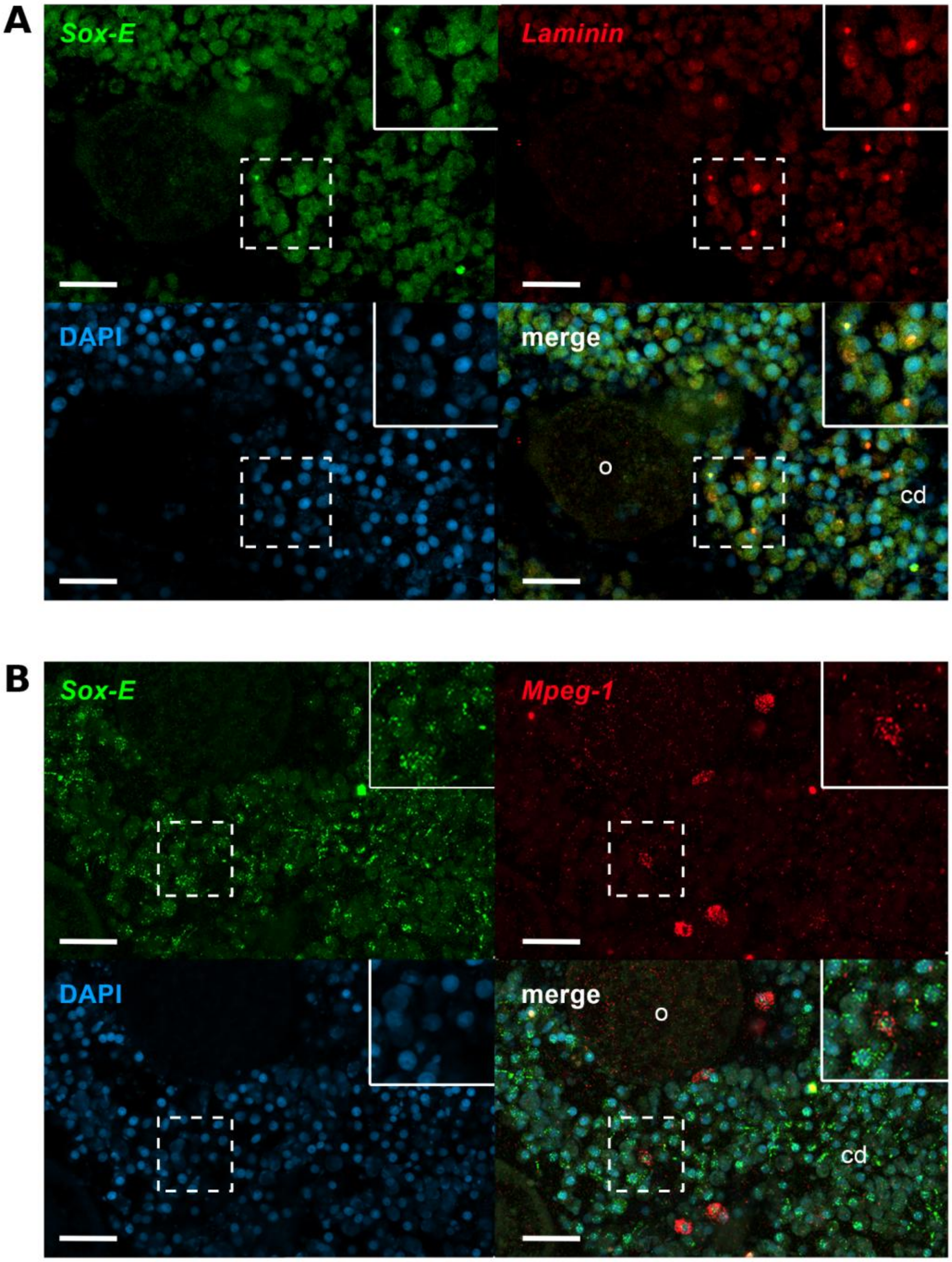


**Figure S5. Multiplexed HCR of *Laminin*/*Mpeg-1* and *Sox-E* in choanocytes. (A)** Confocal images showing multiplexed mRNA *in situ* HCR of *Sox-E* (green) for choanocytes and *Laminin* (red) for accessory cells. **(B)** Confocal images showing multiplexed mRNA *in situ* HCR of *Sox-E* (green) for choanocytes and *Mpeg-1* (red) for myopeptidocyte-like choanocytes. DAPI is shown in blue. Insets show digital magnifications of dashed areas to show co-localization. All images are maximum projections of confocal z-stacks. HCR probe set specifications can be found in **Table S10**. Scale bars: 20 µm. Legend: cd, choanoderm; o, oocyte. Expression data for assessed genes can be found in **Figure 1D**.

### Figure S6

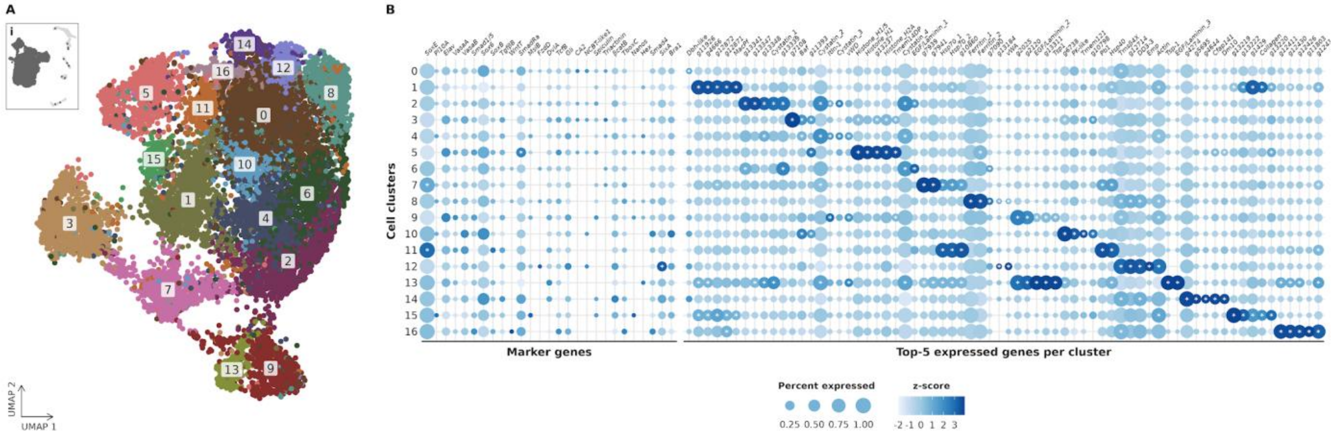



**Figure S6. Reclustering of the low-resolution group of cells from the *Sycon ciliatum* cell atlas.** **(A)** UMAP projection of the reclustered cells from the low-resolution group. Cells are color-coded by clusters. Inset: UMAP projection of the whole *S. ciliatum* single-cell atlas; cells that have been subject to reclustering are highlighted with a darker color. **(B)** Transcription levels of known *S. ciliatum* marker genes and of the top 5 transcribed genes per cluster. Asterisks within dots denote genes that are differentially transcribed (adjusted $p < 0.05$) as per Seurat’s ‘FindAllMarkers’ function. Gene names have been inferred based on InterPro annotation, when available.

### Figure S7

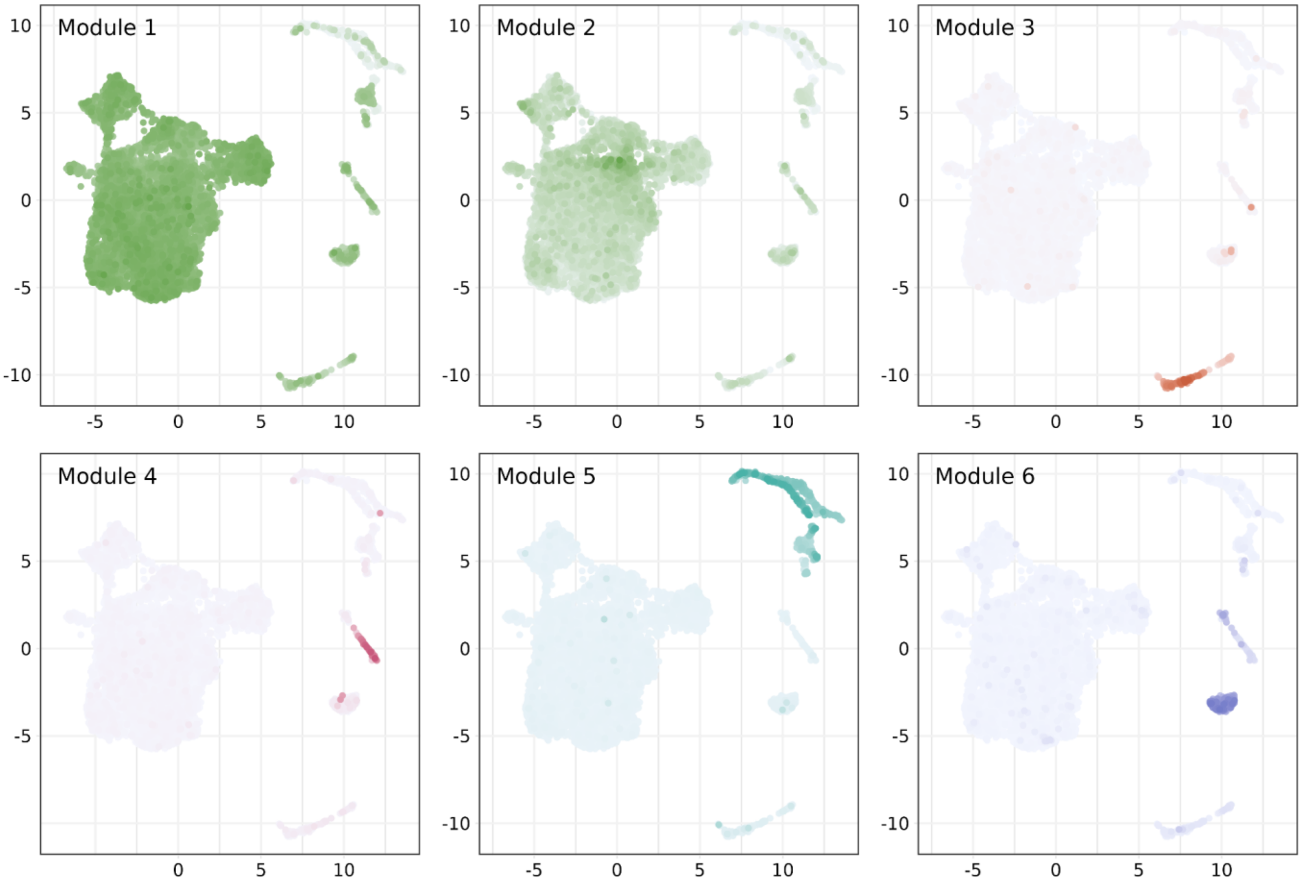


**Figure S7. hdWGCNA co-expression modules in *Sycon ciliatum***. UMAP projections with cells color coded by hdWGCNA module scores (higher the intensity, higher the module signature score). Colors match major cell types associated with each module, as in **Figure 1C–D**.

### Figure S8

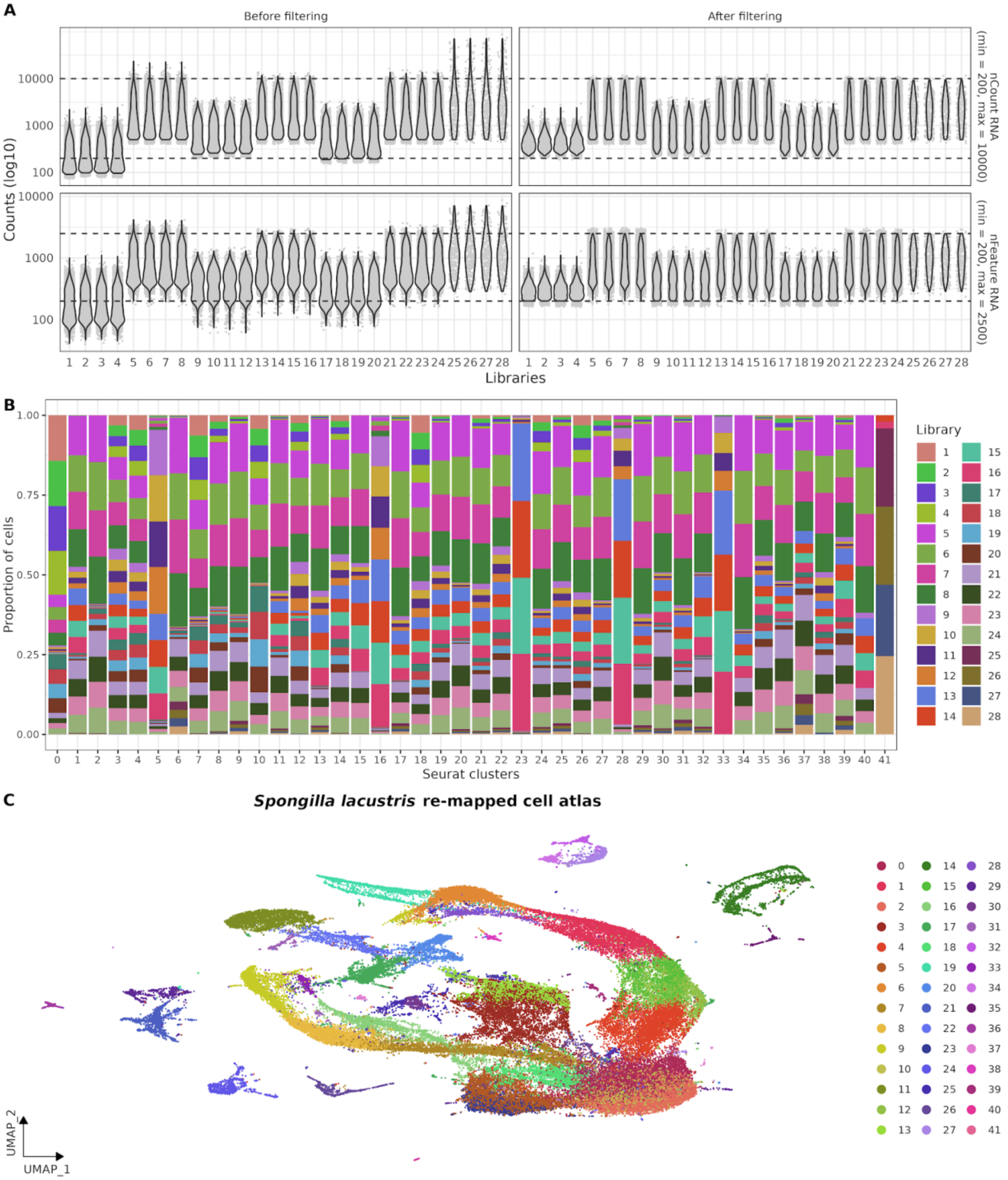


**Figure S8. Processing of the *Spongilla lacustris* single cell atlas**. **(A)** Distribution of nCount and nFeature in the *Spongilla lacustris* single cell atlas mapped against the genome, both before and after filtering. Dashed lines indicate the minimum and maximum values for each metric. **(B)** Library composition of each cell cluster without integration. **(C)** UMAP projection of the single cell atlas of *S. lacustris* with cells color coded by cluster.

### Figure S9

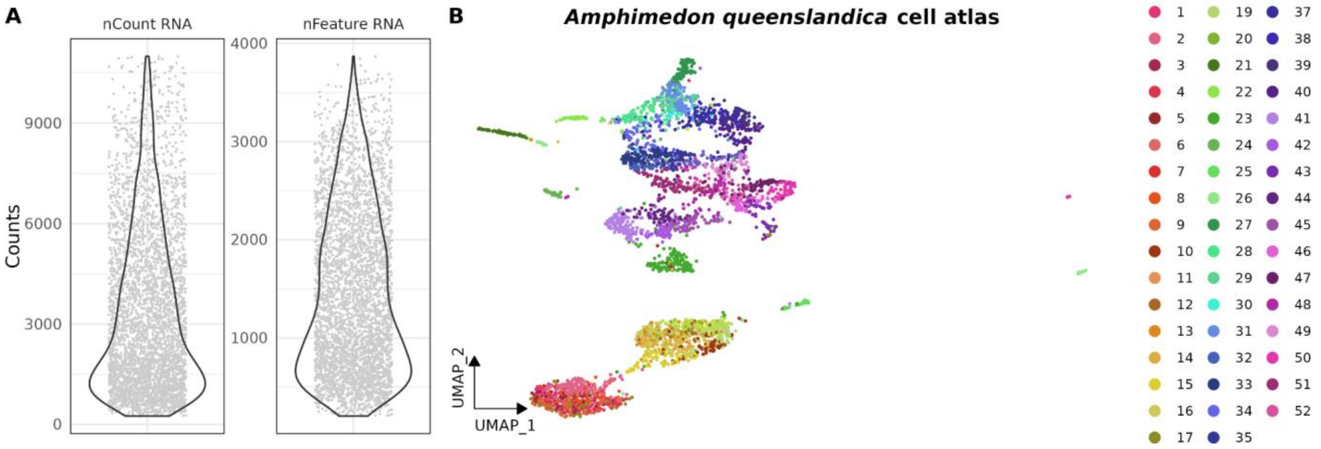



**Figure S9. Processing of the Amphimedon queenslandica single cell atlas. (A)** Distribution of nCount and nFeature in the *Amphimedon queenslandica* single cell atlas. Cells in the source dataset were already filtered for low-quality cells. **(B)** UMAP projection of the single cell atlas of *A. queenslandica* with cells color coded by metacells as assigned in the original publication.

### Figure S10

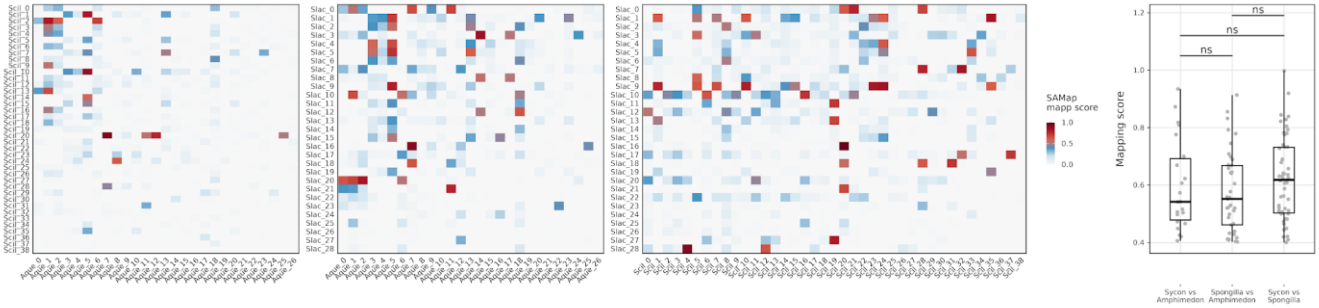


**Figure S10. Pairwise SAMap mapping scores among Porifera single-cell datasets.** Heatmaps of mapping scores as returned by the SAMap pairwise algorithm. Distributions of mapping scores in each pairwise comparison are also plotted as boxplots. Significance levels as returned by a linear mixed-effects model (see main text), with mapping score categories as a fixed effect and mapping cell pairs as crossed random intercepts.

### Figure S11

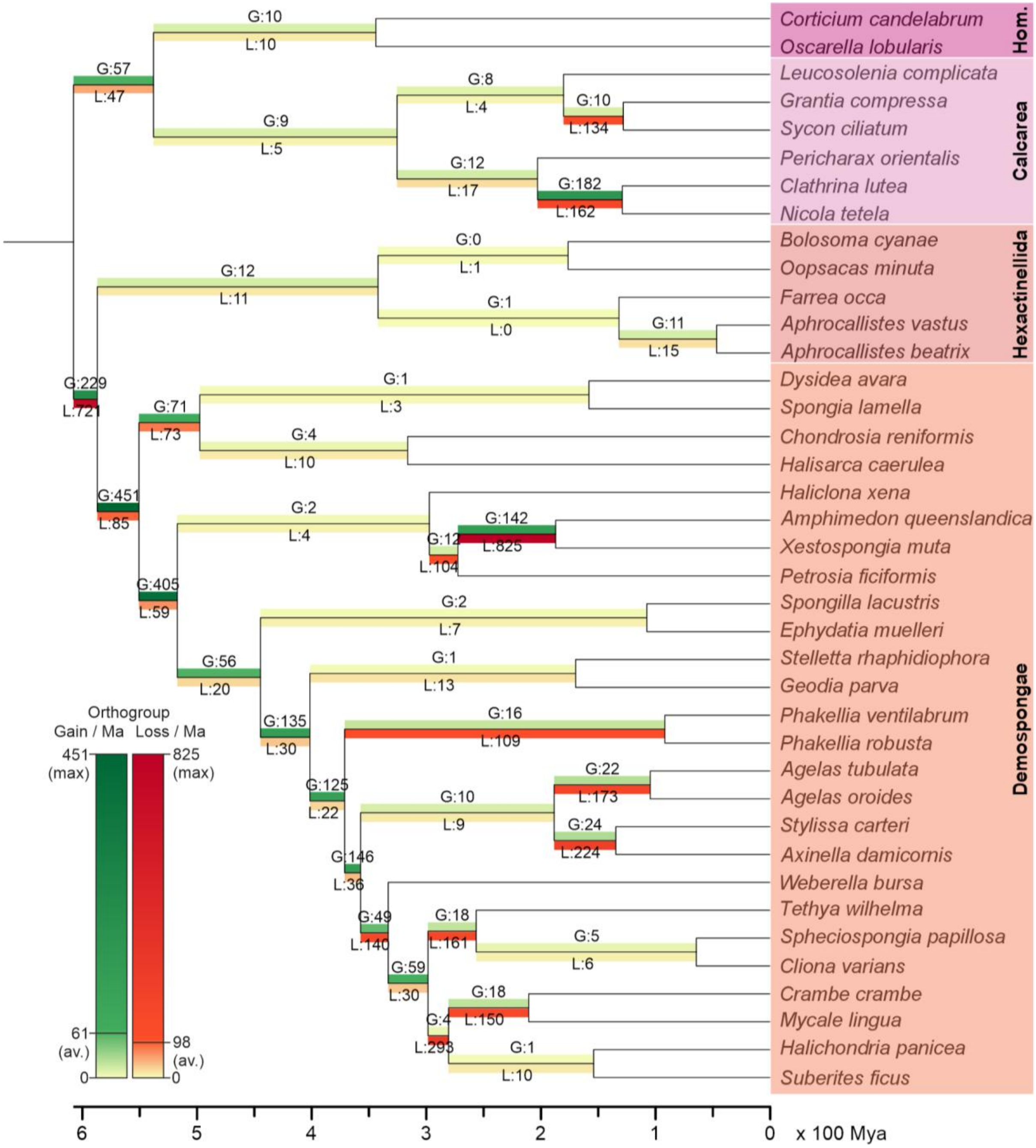


**Figure S11. Rates of orthogroup gain and loss within Porifera**. In this figure the median branch lengths from our time-resolved tree are used to infer rates of innovation and gene loss by combining information about the change in repertoire size (see **Figure 4**). For homology group gain (green), and loss (red) rates a maximum scaled colour bar is presented with the average rate of internal branches set as the visual middle of the colour scale.

### Figure S12

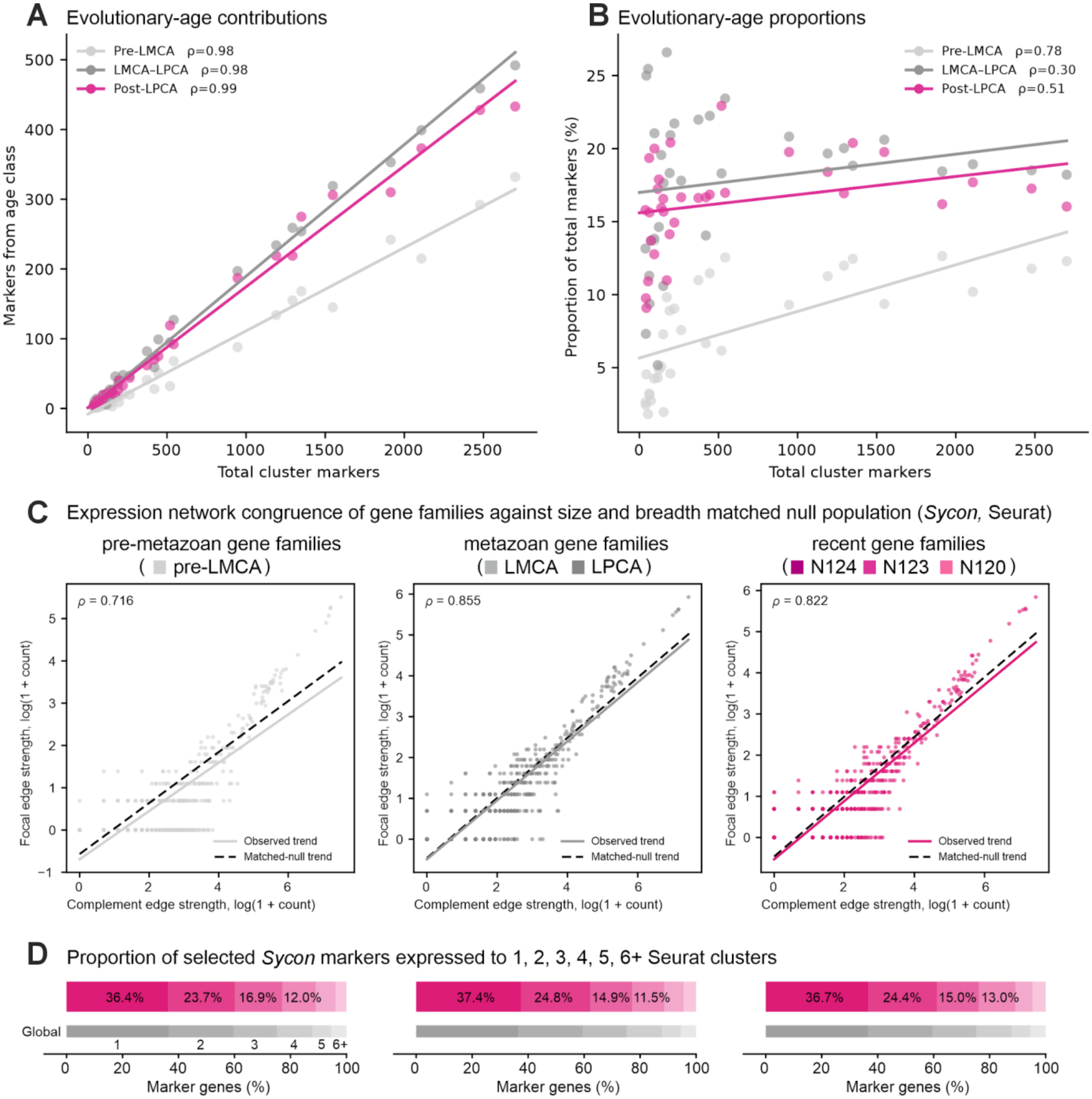



**Figure S12. Relative proportions, expression breadth, and wider gene expression network congruence of orthogroups resolved by evolutionary age.**

### Figure S13

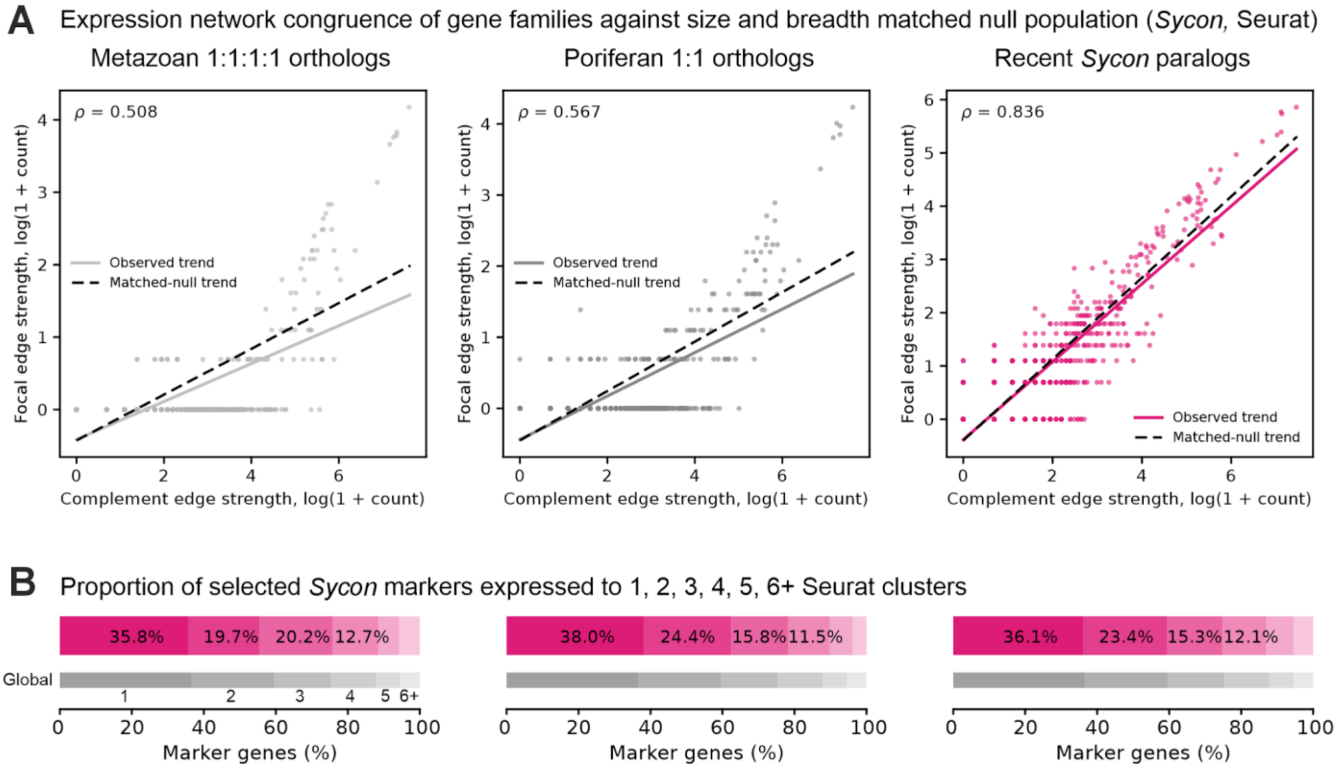



**Figure S13. Conserved copy number relative expression breadth and cluster uniqueness.**

### Figure S14

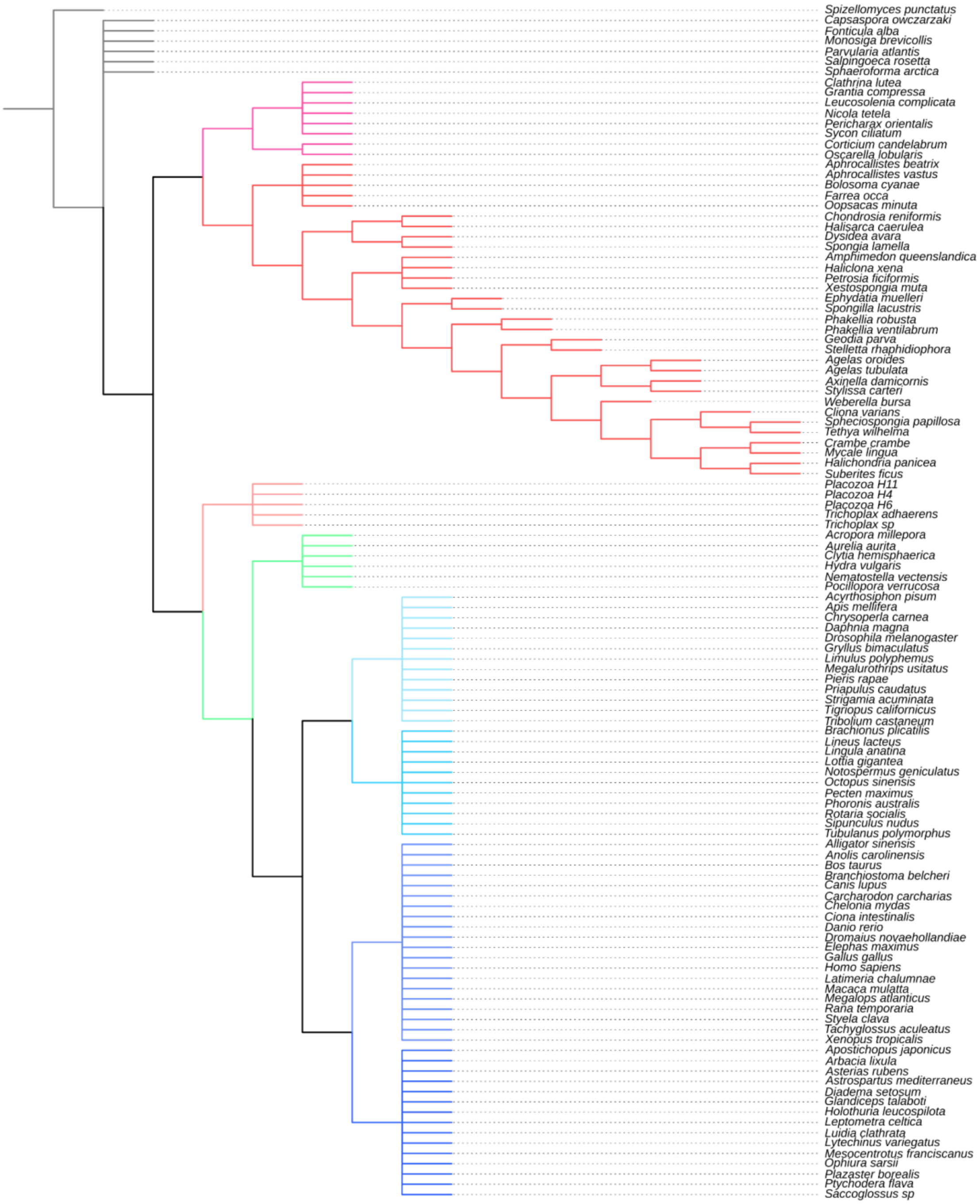


**Figure S14. Phylogenetic constraint used for species-tree inference.** Guide tree specifying the topological constraints applied during final maximum-likelihood species-tree inference in IQ-TREE. Major animal lineages were assigned to separate polytomies, with the topology within Demospongiae constrained to match (**Rossi et al. 2026**), consistent with the topology subsequently used for time calibration.

### Figure S15

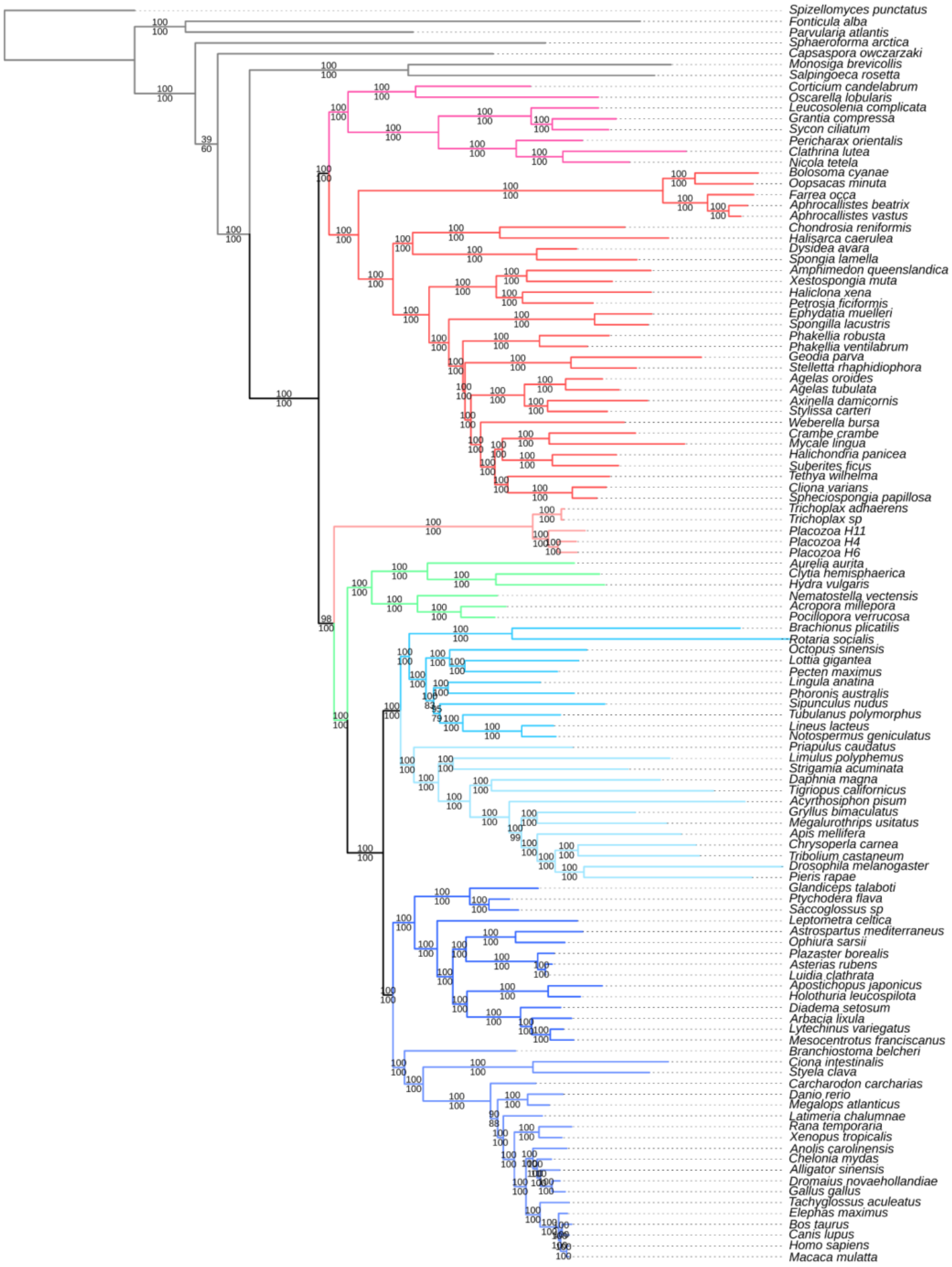



**Figure S15. Species tree used for comparative genomic analyses.** Maximum-likelihood species tree inferred from the concatenated BUSCO alignment in IQ-TREE. Numerical values at internal nodes indicate branch support, with standard ultrafast bootstrap support shown above each branch and ultrafast bootstrap support with BNNI optimisation shown below. Branch lengths represent substitutions per site. Major taxonomic groups are indicated by shading. The topology was subsequently time-calibrated using MCMCTree for analyses of gene-family evolution.

### Figure S16

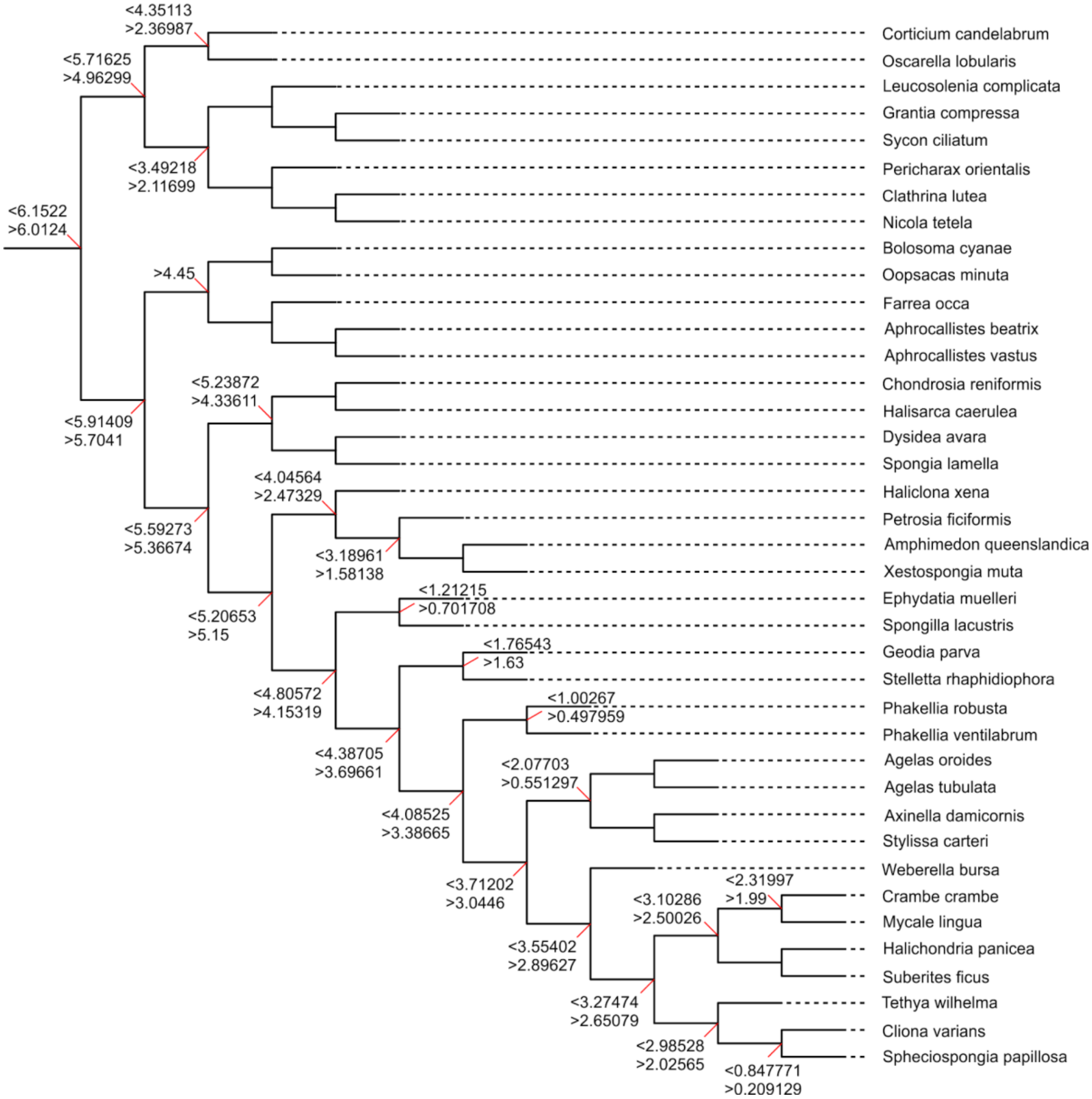


**Figure S16. Calibration placement for time-resolved species-tree inference**. Poriferan species-tree topology showing the placement of temporal calibration constraints used for divergence-time estimation with MCMCTree. Calibrated nodes are indicated by connecting red lines, with labels giving the corresponding minimum and maximum bounded age constraints and were derived from the confidence internals for compatible internal nodes from (**Rossi et al. 2026**).

### Figure S17

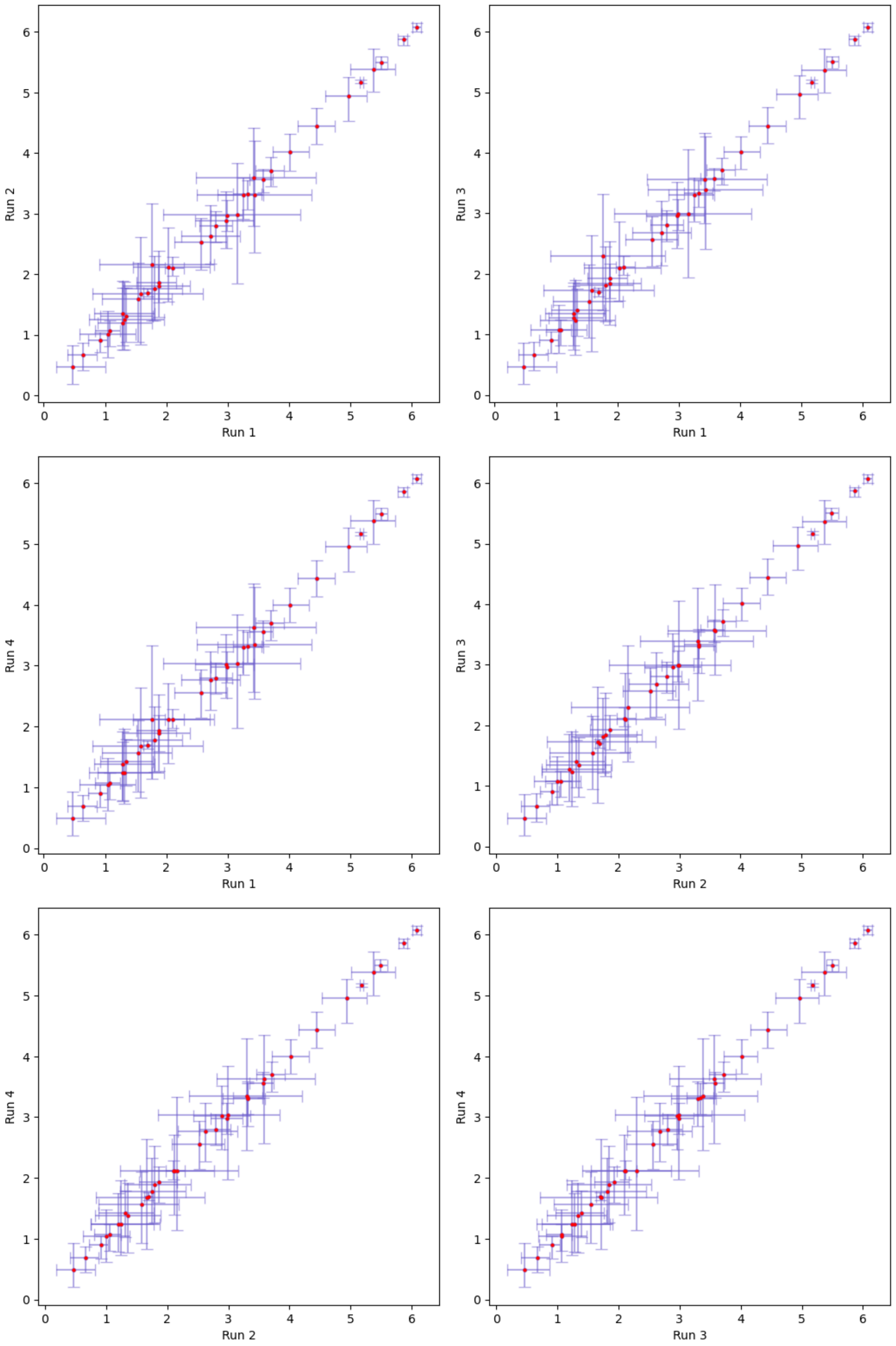


**Figure S17. Time resolved phylogeny run convergence plots.** Median node age (points) and 95% CI intervals (bars) for replicate MCMCTree runs are compared in this figure, all runs show substantial concordance for node ages, axis units in 100 Ma.

### Figure S18

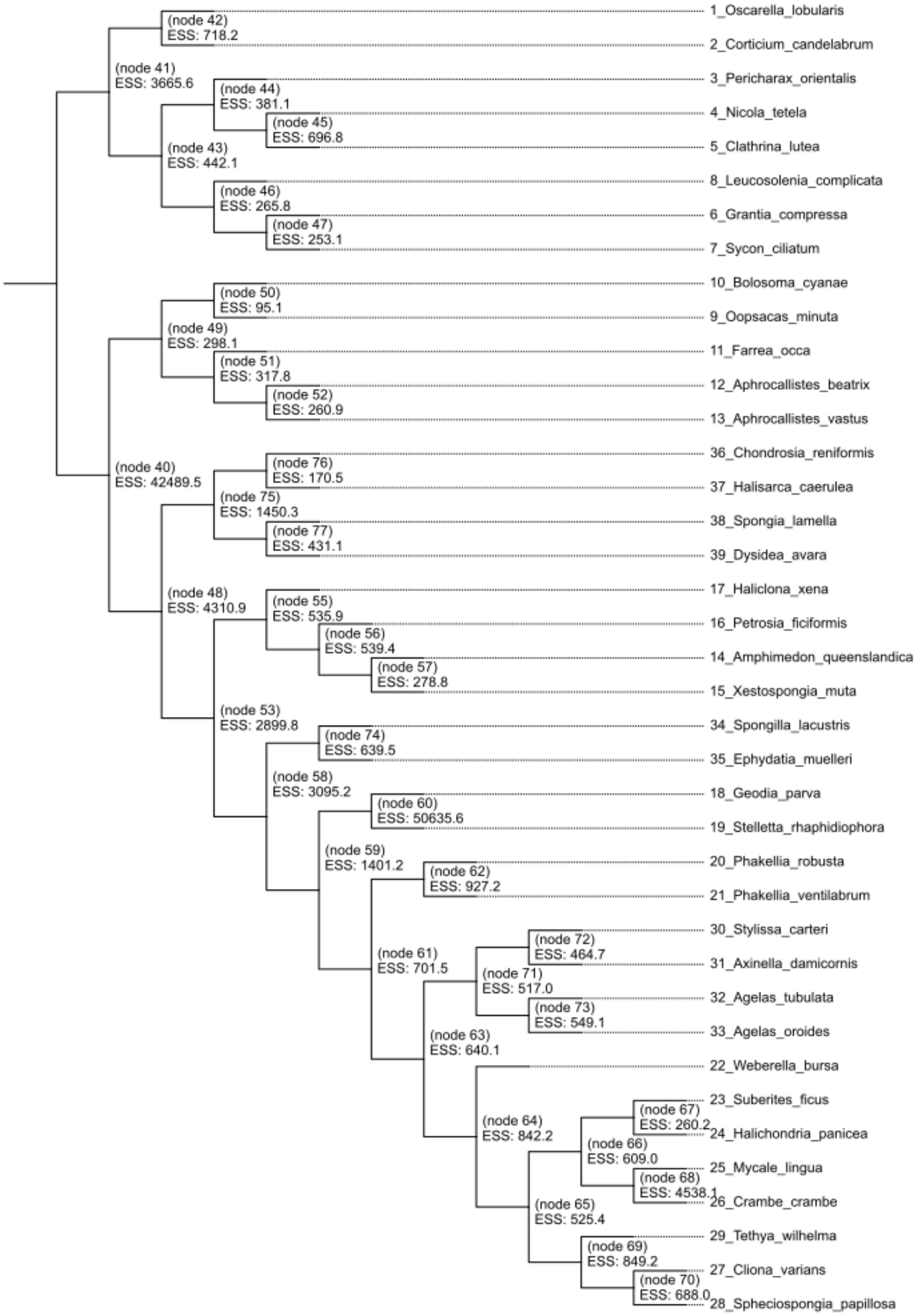


**Figure S18. Time resolved phylogeny ESS for node age estimates.** This figure visualises the effective sample sizes for pooled MCMCTree runs for internal nodes on the poriferan tree; most nodes have sample sizes >200, with only two near tip nodes less than this value.

### Figure S19

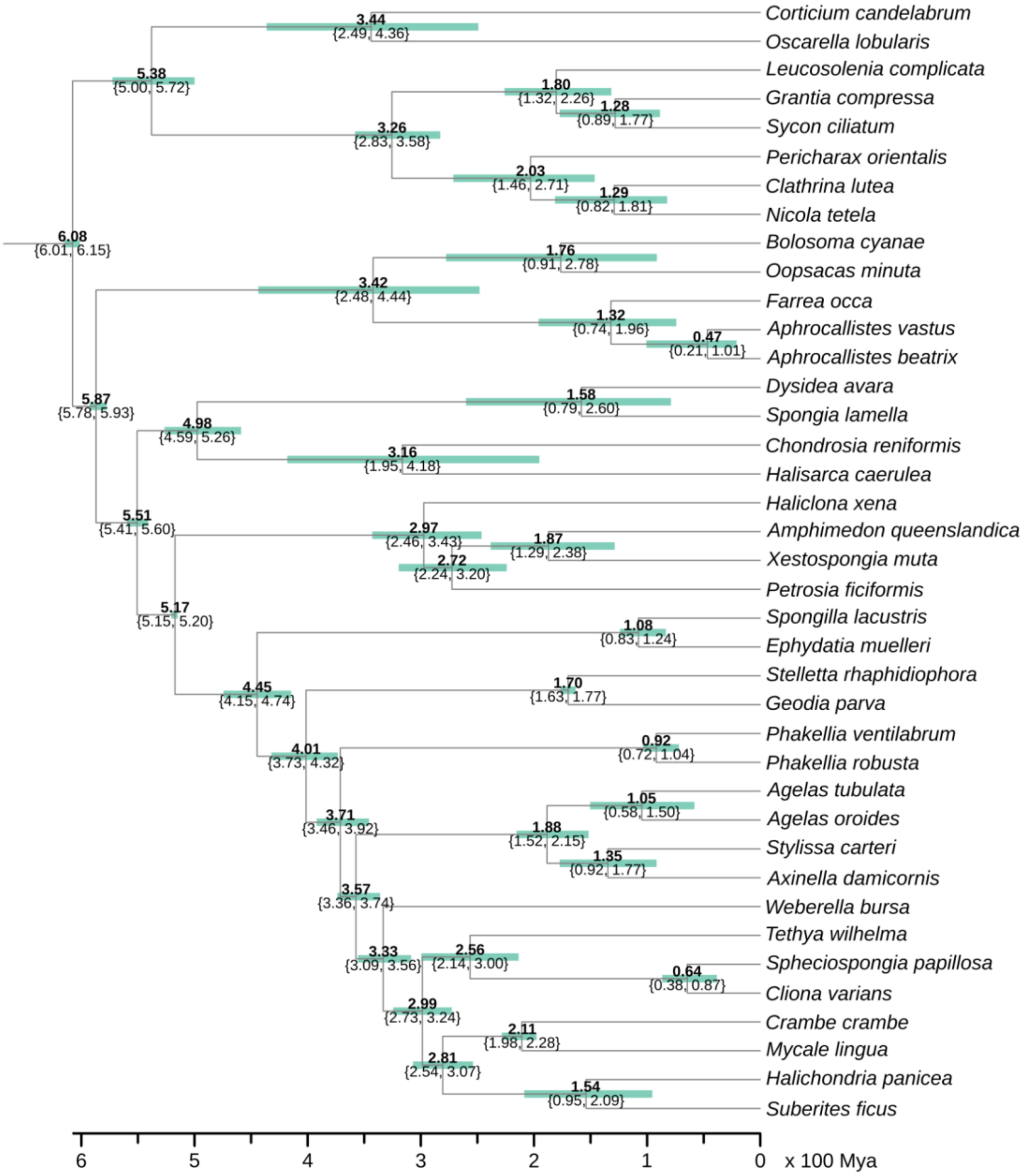


**Figure S19. Time resolved species tree**. A time-resolved poriferan species tree showing median ages (above bar, bold), and 95% confidence intervals (bars, range specified in brackets underneath), the x axis is time before present in 100 x Ma.

### Supplementary Tables

#### Table S1

**Table S1. Chemicals and reagents.** Kits, chemicals and biological material used for this work, with manufacturer and catalogue number where appropriate. Specimens were collected in Plymouth, Devon, UK.

| Reagent or resource | Manufacturer/Source | Catalogue number/Identifier |
| --- | --- | --- |
| **Kits** | | |
| Chromium Next GEM Single Cell 3’ Kit v3.1, 4 rxns | 10X Genomics | 1000268 |
| Chromium Next GEM Chip G Single Cell Kit, 8 rxns | 10X Genomics | |
| Dual Index Kit TT Set A, 96 rxns | 10X Genomics | 1000215 |
| **Chemicals** | | |
| Acetic Acid (glacial) | Sigma-Aldrich | 695092-100ML |
| Bovine Serum Albumin | Roche | 10711454001 |
| Concanavalin A AF488 conjugated | Invitrogen | C11252 |
| DAPI | Invitrogen | 62248 |
| Dimethyl sulfoxide (DMSO), Anhydrous | Molecular Probes | D12345 |
| DRAQ5™ Fluorescent Probe Solution (5 mM) | ThermoFisher | 62251 |
| Glutaraldehyde, 25% aq. soln. | Thermo Scientific | A17876 |
| UltraPure™ Glycerol | Invitrogen | 15514011 |
| HCR amplification buffer | Molecular Instrument | N/A |
| HCR hybridization buffer | Molecular Instrument | N/A |
| HCR probe wash buffer | Molecular Instrument | N/A |
| Methanol 100% | Fisher Chemical | M/3950/17 |
| MOPS buffer solution (1M), pH 7.5 | Thermo Scientific | J61843.AP |
| n-propyl gallate | Sigma-Aldrich | P3130 |
| NaCl (5M), RNase-free | Invitrogen | AM9760G |
| Paraformaldehyde | Sigma-Aldrich | P6148-500G |
| Phosphate Buffered Saline (PBS) 20X | ChemCruz | Sc-362183 |
| Protector RNase Inhibitor | Roche | RNAINH-RO |
| Proteinase K, Molecular Biology Grade | Biolabs | P8107S |
| Tween® 20 | Molecular Biology Grade | H5151 |
| **Main materials** | | |
| Cell strainer, pore size: 40 μm | Sarstedt | 83.3945.040 |

| | | |
|---|---|---|
| Eppendorf® DNA LoBind Tubes (1.5 mL) | Eppendorf | EP0030108418 |
| Eppendorf® DNA LoBind Tubes (2.0 mL) | Eppendorf | EP022431048 |
| **Experimental model(s)** | | |
| *Sycon ciliatum* | Collected in Plymouth, Devon, UK (50°21'51.2"N 4°07'55.1"W) | N/A |

### Table S2

**Table S2. Lists of softwares and custom scripts**. Version, source and role are given for each entry. Custom scripts are grouped by analysis stage, with the corresponding Supplementary Data reference where applicable.

| **Programs** | | | |
|---|---|---|---|
| **Program / Script (Executable / Call name)** | **Version** | **Code source** | **Role** |
| AGAT | 0.8.0 | https://github.com/NBISweden/AGAT | Gff/Gtf manipulation |
| AleRax | 1.4.0 | N/A | Gene tree reconciliation, ancestral state estimation |
| AUGUSTUS (augustus) | 3.5.0 | Genome annotation with AUGUSTUS | Gene prediction |
| BLAST (blastp) | 2.15.0 | BLAST+ Release Notes - BLAST® Help - NCBI Bookshelf | Sequence homology search |
| BMGE (bmge) | 1.12 | N/A | Alignment trimming |
| BRAKER3 | 3.0.8 | GitHub - Gaius-Augustus/BRAKER: BRAKER | Gene prediction |
| BUSCO | 6.0.0 | https://gitlab.com/ezlab/busco/-/releases#6.0.0 | Genome completeness assessment |
| CD-HIT (cd-hit) | 4.8.1 | Releases · weizhongli/cdhit | Sequence clustering and deduplication |
| Cell Ranger | 9.0.0 | https://github.com/10XGenomics/cellranger | Mapping of single-cell RNA-seq reads to the reference genome |
| Count | 25 | N/A | Ancestral state estimation |
| DIAMOND (diamond) | 2.1.11/2.1.24.178 | N/A | Sequence homology search |
| eggNOG-mapper v3 | 3 | GitHub - eggnogdb/eggnog-mapper: Fast genome-wide functional annotation through orthology assignment | Assigning functional annotation to gene families |
| EMBOSS needle (needle) | 6.6.0.0 | N/A | Pairwise alignment |
| fastq-dump | 2.10.0 | N/A | Download raw read data in fastq format |
| hdWGCNA | 0.4.12 | https://github.com/smorabit/hdWGCNA | Weighted gene co-expression network analysis in scRNA-seq data |
| HMMER (hmmer) | 3.3.2 | N/A | Sequence homology search |
| IQ-TREE (iqtree) | 3.0.1 | GitHub - iqtree/iqtree2: IQ-TREE software version 2: phylogenetics by | Phylogenetic inference and tree construction |

| | | | |
|---|---|---|---|
| | | maximum likelihood | |
| lme4 | 2.0-6 | https://github.com/lme4/lme4/ | Mixed effects models |
| MAFFT (fftnsi, linsi) | 7.52 | GitHub - GSLBiotech/mafft: Align multiple amino acid or nucleotide sequences. | Sequence alignment |
| MCL (mcl) | 22-282 | N/A | Sequence clustering |
| MCMCTREE | N/A | N/A | Time resolved phylogeny |
| ModelFinder | (as IQ-TREE) | (as IQ-TREE) | Model selection |
| OrthoFinder | 3.0.1b1 | https://github.com/davidemms/orthofinder | Grouping genes into orthgroups |
| parallel-augustus | 1.0.2 | GitHub - bistace/parallel_augustus: Simple wrapper around Augustus to bring faster restitution times | Parallelization wrapper |
| peaks2utr | 1.4.1 | https://github.com/haessar/peaks2utr | Extend gene models to account for the 3'sequencing bias |
| RapidNJ (rapidnj) | 2.3.2 | https://birc.au.dk/software/rapidnj | Tree construction |
| RepeatMasker | 4.1.6 | RepeatMasker | Mask annotated repeats on the genome |
| SAMap | 3.0.1 | https://github.com/atarashansky/SAMap | Single-cell data integration in distantly related species |
| scVelo | 0.2.5 | https://github.com/theislab/scvelo | RNA velocity analysis in single cell data |
| Seurat | 4.4 | https://github.com/satijalab/seurat | Single-cell data preprocessing and analysis |
| SRA Toolkit (sra-tools) | 3.2.1 | GitHub - ncbi/sra-tools | Sequence data retrieval |
| STAR | 2.7.11b | GitHub - alexdobin/STAR: RNA-seq aligner | Read mapping to the genome |
| TaxonKit | 0.18.0 | Releases · shenwei356/taxonkit | Taxonomic annotation |
| **Custom scripts** | | | |
| **Single cell data processing and analyses** | | | |
| https://github.com/filonico/sycon_singlecell_analysis | All the scripts and codes used for the single-cell analysis of the *Sycon ciliatum* scRNA-seq data are available on GitHub. | | |
| **Proteome preparation**<br>**See Data S1** | | | |
| `NCBI_FISH.sh` | A script which recovers NCBI genomes and proteomes, and optionally performs proteome prediction with the closest AUGUSTUS model, where proteome is absent. | | |
| `build_pooled_proteome.sh` | Compiles proteomes into our standard naming format and generating a translation table. | | |

| | |
|---|---|
| **Species tree generation**<br>**See Data S2-4** | |
| `run_busco.sh` | De-replicates proteomes and runs BUSCO on a folder of proteomes. |
| `busco_matrix.sh` | Builds an occupancy matrix for each species and BUSCO. |
| `build_concat.sh` | Uses the above occupancy matrix to create a gene concatenate for species tree construction. |
| **Time resolved phylogeny**<br>**See Data S7** | |
| `run_mcmctree.sh` | Runs MCMCTREE on a calibrated tree and a phylip concatenate |
| **Filtering orthogroups**<br>**See Data S10, 11** | |
| `tree_aware_orthogroup_metrics.py` | Examines reconciled gene trees for taxon occupancy metrics, produces a tabulation for each reconciled tree. |
| `classify_tree_aware_orthogroups.py` | Use the tabulation of the previous script with a threshold to rule on passing orthogroups. |
| `render_tree_aware_orthogroups.py` | Produces the visualised taxon occupancy filter report. |
| `inspect_taxonomic_anomalies.py` | Examines reconciled gene trees for misplaced or suspect sequences. Typically we examined gene trees to see if they contained groups, in which only a single sequence was found, either as a result of contamination, or orthogroup filtering. |
| **Orthogroup analysis** | |
| `alerax_index_species_nodes.py` | Sums reconciled gene trees from AleRax and infers the node labelling scheme with respect to a species tree. |
| `alerax_sum_events.py` | Sums events from the reconciled gene trees in a folder. |
| `build_joint_alerax_families.py` | Prepares a joint families.txt as input for AleRax for joint estimation. |
| `build_count_family_table.py` | Builds a Count compatible table from passing filtered orthogroups. |
| **Between species orthogroup pairs** | |
| `node_calling_pipeline.sh` | Inspects the node topology of reconciled gene trees and calls key nodes. |
| `extract_evolutionary_relationships.py` | Extracts expression-independent evolutionary relationships from node_call_results.tsv and node_statistics_all.tsv, checking ancestral-lineage topology and copy numbers; outputs evolutionary_relationships.relationships.long.tsv and audit tables. |
| **Marker integration and evolutionary expression analyses** | |
| `analyse_marker_subset_network_gene_lists.py` | Calculates marker-network congruence for a focal gene set versus its complement, using 1,000 exact-breadth-matched repartitions; reads a gene list and joined marker table, and writes network summaries and edge statistics. |
| `analyse_evolutionary_expression_breadth.py` | Joins evolutionary relationships to marker clusters, measures individual and family-union breadth, and tests 10,000 matched marker sets per informative relationship; writes evolutionary_breadth.family_union_null_population.tsv. |
| `analyse_recent_paralog_cluster_pair_enrichment_sycon_order.py` | Tests recent Sycon paralog cluster-pair enrichment with 10,000 breadth-matched matrices; reads evolutionary_breadth.genes.tsv and writes |

| | |
| --- | --- |
| | Sycon_recent_paralog_cluster_pairs.edge_statistics.tsv and family_summary.tsv. |

### Table S3

**Table S3. Known marker genes of *Sycon ciliatum* cell types**. Genes with previously published expression patterns in *S. ciliatum*, with gene ID in the present annotation, reported cell types or tissues of expression, and source reference.

| Gene name | Gene ID | Cell type | Reference |
| --- | --- | --- | --- |
| *AE-like1* | g8503 | All sclerocytes. | Voigt et al., 2017 |
| *βcatA* | g13719 | Medium non-mature oocytes; micromere before inversion; choanocytes; mesohyl. | Leininger et al., 2014 |
| *βcatB* | g4975 | Oocytes; cleaving embryos; maternal cells; choanocytes; mesohyl. | Leininger et al., 2014 |
| *Bra1* | g3032 | Ring micromeres before inversion; weak in oocytes and choanocytes. | Leininger et al., 2014 |
| *Bra2* | g3118 | Oocytes; young embryos; choanocytes. | Leininger et al., 2014 |
| *CA1* | g782 | All sclerocytes. | Voigt et al., 2017 |
| *CA2* | g11209 | All sclerocytes. | Voigt et al., 2017 |
| *Cdx* | g8932 | Oocytes; cleaving embryos; inner cell mass during choanochamber formation. | Fortunato et al., 2014 |
| *Diactinin* | N/A | Diactin sclerocytes. | Voigt et al., 2017 |
| *DvlA* | g949 | Oocyte; cleaving embryos; micromeres; ring under osculum; radial chambers. | Leininger et al., 2014 |
| *DvlB* | N/A | Similar to DvlA, but not in older embryos and only in upper radial canals. | Leininger et al., 2014 |
| *Elav* | g7460 | Oocytes; embryos. | Fortunato et al., 2014 |
| *Eya* | g8356 | Choanocytes of radial channels; embryos. | Fortunato et al., 2014 |
| *FzdA* | N/A | Micromeres. | Leininger et al., 2014 |
| *FzdB* | N/A | Oocytes; cleaving embryos. | Leininger et al., 2014 |
| *FzdC* | g4648 | Oocytes; cleaving embryos; choanocytes; mesohyl. | Leininger et al., 2014 |
| *FzdD* | g3042 | Young embryos; micromeres; choanocytes; mesohyl; ring under osculum. | Leininger et al., 2014 |
| *Gata* | g2248 | Fertilization complex; accessory cells; micromeres; choanocytes. | Leininger et al., 2014 |
| *Gli* | g8905 | Oocytes; micromeres; choanocytes. | Leininger et al., 2014 |
| *Hedgling* | N/A | Oocytes; cleaving embryos; macromeres. | Leininger et al., 2014 |

| | | | |
|---|---|---|---|
| *Hex* | g8162 | Throughout development. | Fortunato et al., 2014 |
| *Hmx* | g9066 | Oocytes; cleaving embryos; oscular sphincter. | Fortunato et al., 2014 |
| *Lrp5/6* | g13476 | Small/medium oocytes; embryos; choanocytes. | Leininger et al., 2014 |
| *MsiA* | g11831 | Oocytes; embryos. | Fortunato et al., 2014 |
| *MsiB* | g12083 | Oocytes; embryos. | Fortunato et al., 2014 |
| *Msx* | g9084 | Oocytes; cleaving embryos; oscular sphincter. | Fortunato et al., 2014 |
| *Nanos* | g3613 | Oocytes, macromeres preinversion, cross cells. | Leininger et al., 2014 |
| *NCBT-like1* | g10087 | All sclerocytes. | Voigt et al., 2017 |
| *NKA* | g8884 | Oocytes; cleaving embryos; cruciform cells; macromeres; sclerocytes. | Fortunato et al., 2014 |
| *NKB* | g6644 | Oocytes; cleaving embryos. | Fortunato et al., 2014 |
| *PaxB* | g3655 | Embryos; choanocytes; mesohyle. | Fortunato et al., 2014 |
| *Pl10A* | g6724 | Oocytes; early cleaving embryos. | Leininger et al., 2014 |
| *Pl10B* | g12152 | Throughout development; choanocytes. | Leininger et al., 2014 |
| *SixA* | g7040 | Embryos; choanocytes of radial channels. | Fortunato et al., 2014 |
| *Smad1/5* | g9893 | Oocytes; embryos; choanocytes. | Leininger et al., 2014 |
| *Smad4* | g11243 | Similar to Smad1/5; maternal cells. | Leininger et al., 2014 |
| *SmadRa* | g9154 | Maternal cells; choanocytes; mesohyl. | Leininger et al., 2014 |
| *Sox6* | g11067 | Choanocytes; pinacocytes; a variety of mesohyle cells (especially in the apical part). | Fortunato et al., 2012 |
| *Sox7* | g5646 | Oocytes; choanocytes. | Fortunato et al., 2012 |
| *SoxB* | g5684 | Oocytes; embryos. | Fortunato et al., 2012 |
| *SoxC* | g1695 | Oocytes; embryos. | Fortunato et al., 2012 |
| *SoxE* | g11976 | Choanocytes; some mesohyle cells (particularly in oscular part). | Fortunato et al., 2012 |
| *SoxF1* | g8388 | Choanocytes; accessory cells. | Fortunato et al., 2012 |
| *SoxF2* | N/A | Spindle shaped cells on the osculum (myocytes). | Fortunato et al., 2012 |
| *Spiculin* | g7906 | All sclerocytes. | Voigt et al., 2017 |

| | | | |
|---|---|---|---|
| *TboxA* | g9948 | Accessory cells; osculum. | Leininger et al., 2014 |
| *TboxB* | N/A | Oocytes. | Leininger et al., 2014 |
| *TboxC* | g10519 | Similar to Bra2; tips of upper radial chambers. | Leininger et al., 2014 |
| *TcfA* | g9 | Throughout development; choanocytes. | Leininger et al., 2014 |
| *TcfB* | g11378 | Throughout development; choanocytes. | Leininger et al., 2014 |
| *TgfβB* | g13016 | Maternal cells; choanocytes in young adults; osculum (rare). | Leininger et al., 2014 |
| *TgfβD* | N/A | Pre and post inversion embryos. | Leininger et al., 2014 |
| *TgfβF* | g8564 | Oocytes; 8-cell embryo; maternal cells; macromeres. | Leininger et al., 2014 |
| *TgfβG* | g2075 | Oocytes; maternal cells. | Leininger et al., 2014 |
| *TgfβN* | g6992 | Osculum; bases of radial chamber. | Leininger et al., 2014 |
| *Triactinin* | g9905 | Triactin sclerocytes. | Voigt et al., 2017 |
| *VasaA* | g3867 | Throughout development. | Leininger et al., 2014 |
| *VasaB* | g9458 | Throughout development; choanocytes. | Leininger et al., 2014 |
| *WntA* | g7201 | Macromeres; band of micromeres. | Leininger et al., 2014 |
| *WntC* | g13150 | Forming choanochambers; endopinacoderm. | Leininger et al., 2014 |
| *WntD* | g4399 | N/A | Leininger et al., 2014 |
| *WntF* | N/A | Maternal cells in embryos; cells next to the entrance of radial chambers. | Leininger et al., 2014 |
| *WntG* | N/A | Next to WntJ. | Leininger et al., 2014 |
| *WntI* | g13140 | Cleaving embryos; many adult cells. | Leininger et al., 2014 |
| *WntJ* | N/A | Large oocytes; cleaving embryos; osculum tip. | Leininger et al., 2014 |
| *WntL* | g13308 | N/A | Leininger et al., 2014 |
| *WntN* | g6996 | Small oocytes. | Leininger et al., 2014 |
| *WntQ* | g13684 | N/A. | Leininger et al., 2014 |
| *WntR* | g7152 | Narrow band of micromeres; mesohyl cells near the osculum. | Leininger et al., 2014 |
| *WntS* | g11232 | N/A | Leininger et al., 2014 |

| | | | |
|---|---|---|---|
| *WntT* | g1969 | N/A | Leininger et al., 2014 |


Leininger, S., Adamski, M., Bergum, B., Guder, C., Liu, J., Laplante, M., ... & Adamska, M. (2014). Developmental gene expression provides clues to relationships between sponge and eumetazoan body plans. Nature communications, 5(1), 3905.

Voigt, O., Adamska, M., Adamski, M., Kittelmann, A., Wencker, L., & Wörheide, G. (2017). Spicule formation in calcareous sponges: Coordinated expression of biomineralization genes and spicule-type specific genes. Scientific Reports, 7(1), 45658.

Fortunato, S. A., Leininger, S., & Adamska, M. (2014). Evolution of the Pax-Six-Eya-Dach network: the calcisponge case study. EvoDevo, 5(1), 23.

Fortunato, S., Adamski, M., Bergum, B., Guder, C., Jordal, S., Leininger, S., ... & Adamska, M. (2012). Genome-wide analysis of the sox family in the calcareous sponge Sycon ciliatum: multiple genes with unique expression patterns. EvoDevo, 3(1), 14.

Fortunato, S. A., Adamski, M., Ramos, O. M., Leininger, S., Liu, J., Ferrier, D. E., & Adamska, M. (2014). Calcisponges have a ParaHox gene and dynamic expression of dispersed NK homeobox genes. Nature, 514(7524), 620-623.

### Table S4

**Table S4. Annotation of the *Sycon ciliatum* single-cell clusters.** Notable marker genes from **Table S3**, and the proposed cell-type annotation, are reported for each cluster. Clusters without a confident assignment are labelled "Uncertain" or "Unknown" (see main text).

| Cluster | Notable expressed genes | Proposed annotation |
|---|---|---|
| 0 | *βcatB; Bra1; Gli; sixA; SmadRB; WntS* | Uncertain |
| 1 | *SoxE* | Choanocytes |
| 2 | *Smad6/7A; SmadRB* | Unknown |
| 3 | *Sox6* | Uncertain |
| 4 | *Bra1; Bra2; Gli* | Uncertain |
| 5 | *Bra1; Bra2; elav; Smad1/5; SmadRA; Sox6; SoxF1; TcfB* | Uncertain |
| 6 | - | Unknown |
| 7 | *gata; SoxE* | Choanocytes |
| 8 | *Gli* | Uncertain |
| 9 | *Pl10B; TcfA* | Uncertain |
| 10 | *Bra1; Gata; msiA; musashi-1; Pl10B* | Uncertain |
| 11 | *SoxE* | Choanocytes |
| 12 | *SoxE* | Uncertain |
| 13 | *SoxE* | Uncertain |
| 14 | - | Unknown |
| 15 | *DvlA; eya; FzdC; FzdD; Gli; msiB; musashi-2; Pl10B; Smad1/5; Smad6/7B; SmadRA; Sox6; Sox7; SoxB; SoxE; TcfB; TgfβA; TgfβB; TgfβE; TgfβF; TgfβG; TgfβN; TgfβP; TgfβR; TgfβV; WntA; WntB; WntC; WntE; WntH; WntI; WntK; WntL; WntM; WntN; WntP; WntR; WntT* | Metabolocytes- and pinacocytes-like early embryos |
| 16 | *Lrp5/6; SoxE* | Choanocytes |
| 17 | *Pl10A; Nanos* | Oocytes/early embryos |
| 18 | - | Unknown |
| 19 | *Pl10A; VasaA; WntQ* | Oocytes/early embryos |
| 20 | *WntS* | Unknown |
| 21 | *msiB; musashi-2; Pl10B; Smad4; SoxE; WntL; WntT* | Myopeptidocyte-like cells |

| | | |
|---|---|---|
| 22 | *calcarin2; SmadRA; TcfA; TgfβM* | Uncertain |
| 23 | *SoxE* | Choanocytes |
| 24 | *elav; Pl10A; VasaA* | Oocytes/early embryos |
| 25 | *βcatA; βcatB; CA1; CA2; calcarin1; calcarin2; calcarin3; calcarin7; calcarin9; DvlA; eya; FzdC; FzdD; Lrp5/6; msiB; musashi-2; Nanos; NCBT; NKA; NKC; NKG; paxB; sciAE-like1; Smad4; Smad6/7B; SmadRA; SmadRB; SoxB; SoxE; Spiculin; TboxC; TcfA; triactinin; WntA; WntC; WntI; WntK; WntR; WntT* | Sclerocytes |
| 26 | *msiB; musashi-2; paxB; Pl10B; SmadRA; SoxE; VasaA; WntT* | Uncertain |
| 27 | *elav; Pl10A; TgfβG; VasaA* | Oocytes/early embryos |
| 28 | *SoxC* | Uncertain |
| 29 | *SoxC; SoxE; WntD; WntS* | Uncertain |
| 30 | *FzdD; msiB; musashi-2; Nanos; NCBT; Smad4; SmadRB; Sox6; SoxB; TboxA; TgfβR* | Accessory cells |
| 31 | *elav; WntB* | Uncertain |
| 32 | *elav; Pl10A; Smad1/5; Smad4; VasaA; VasaB* | Oocytes/early embryos |

### Table S5

**Table S5. Single-cell RNA-seq datasets and genome assemblies used for the SAMap cross-species comparison**. Poriferan and cnidarian species, with taxonomic placement, assembly accession and source, assembly completeness (BUSCO), scRNA-seq reference, sample type, technology and data and annotation sources.

| Species | ID | Phylum | Class | Assembly AccNo | Reference for assembly | BUSCO results (metazoa_odb10) | Assembly source | Reference for scRNA-seq | Sample type | Technology | scRNA-seq source | Cluster annotation source |
|---|---|---|---|---|---|---|---|---|---|---|---|---|
| *Amphimedon queenslandica* | Aque | Porifera | Demospongiae | N/A | Sebé-Pedrós et al., 2018a | C:89.4%[S:84.0%,D:5.5%],F:4.6%,M:6.0%,n:954 | Tanay Lab GitHub | Sebé-Pedrós et al., 2018a | Adults | MARS-seq | NCBI GSE111068 | GitHub |
| *Spongilla alba (lacustris)* | Slac | Porifera | Demospongiae | GCA_949361645.1 | Leys et al., 2025 | C:73.8%[S:73.1%,D:0.7%],F:2.7%,M:23.5%,n:954 | NCBI | Musser et al., 2021 | Adults | 10X | NCBI GSE134912 | GitLab |
| *Nematostella vectensis* | Nvec | Cnidaria | Hexacorallia | ASM20922v1 | Fletcher et al., 2023 | C:93.2%[S:91.5%,D:1.7%],F:5.1%,M:1.7%,n:954 | ENSEMBL | Sebé-Pedrós et al., 2018 | Adults | MARS-seq | Mendeley Data | Source publication |
| *Stylophora pistillata* | Spis | Cnidaria | Hexacorallia | GCF_002571385.2 | See Levy et al., 2021 | C:94.2%[S:93.6%,D:0.6%],F:3.1%,M:2.6%,n:954 | NCBI and ReefGenomics | Levy et al., 2021 | Adults | MARS-seq | Mendeley Data | GitHub |
| *Hydra vulgaris* | Hvul | Cnidaria | Hydrozoa | N/A | Kon-Nanjo et al., 2025 | C:81.4%[S:79.8%,D:1.7%],F:9.5%,M:9.0%,n:954 | Hydra 2.0 Genome Portal | Siebert et al., 2019 | Adults | Drop-seq | Mendeley Data | GitHub |
| *Xenia sp.* | Xesp | Cnidaria | Octocorallia | N/A | Hu et al., 2020 | C:85.8%[S:82.7%,D:3.1%],F:5.7%,M:8.5%,n:954 | Carnegie Science | Hu et al., 2020 | Adults | 10X | Mendeley Data | GitHub |


Fletcher, C., Pereira da Conceicoa, L., Natural History Museum Genome Acquisition Lab, Darwin Tree of Life Barcoding collective, Wellcome Sanger Institute Tree of Life programme, Wellcome Sanger Institute Scientific Operations: DNA Pipelines collective, ... & Darwin Tree of Life Consortium. (2023). The genome sequence of the starlet sea anemone, Nematostella vectensis (Stephenson, 1935). Wellcome Open Research, 8, 79.

Hu, M., Zheng, X., Fan, C. M., & Zheng, Y. (2020). Lineage dynamics of the endosymbiotic cell type in the soft coral Xenia. Nature, 582(7813), 534-538.

Kon-Nanjo, K., Kon, T., Yu, T. C. T. K., Rodriguez-Terrones, D., Falcon, F., Martínez, D. E., ... & Simakov, O. (2025). The dynamic genomes of Hydra and the anciently active repeat complement of animal chromosomes. Genome Biology, 26(1), 186.

Levy, S., Elek, A., Grau-Bové, X., Menéndez-Bravo, S., Iglesias, M., Tanay, A., ... & Sebé-Pedrós, A. (2021). A stony coral cell atlas illuminates the molecular and cellular basis of coral symbiosis, calcification, and immunity. Cell, 184(11), 2973-2987.

Leys, S. P., Hentschel, U., Oatley, G., Sinclair, E., Aunin, E., Gettle, N., ... & Portal, E. A. S. G. D. (2025). The chromosome-level genome sequences of the freshwater sponge, Spongilla lacustris (Linnaeus, 1759) and the chlorophyte cobiont Choricystis sp., and the associated microbial metagenome sequences. Wellcome Open Research, 10, 222.

Musser, J. M., Schippers, K. J., Nickel, M., Mizzon, G., Kohn, A. B., Pape, C., ... & Arendt, D. (2021). Profiling cellular diversity in sponges informs animal cell type and nervous system evolution. Science, 374(6568), 717-723.

Sebé-Pedrós, A., Chomsky, E., Pang, K., Lara-Astiaso, D., Gaiti, F., Mukamel, Z., ... & Tanay, A. (2018). Early metazoan cell type diversity and the evolution of multicellular gene regulation. Nature ecology & evolution, 2(7), 1176-1188.

Sebé-Pedrós, A., Saudemont, B., Chomsky, E., Plessier, F., Mailhé, M. P., Renno, J., ... & Marlow, H. (2018). Cnidarian cell type diversity and regulation revealed by whole-organism single-cell RNA-Seq. Cell, 173(6), 1520-1534.

Siebert, S., Farrell, J. A., Cazet, J. F., Abeykoon, Y., Primack, A. S., Schnitzler, C. E., & Juliano, C. E. (2019). Stem cell differentiation trajectories in Hydra resolved at single-cell resolution. Science, 365(6451), eaav9314.

### Table S6

**Table S6. Estimated homology groups present at key nodes of the metazoan and poriferan species tree.** Number of homology groups inferred as present, gained and lost at selected nodes, from Count and from AleRax under four test sets. These differ in whether gene trees were reconciled individually or jointly, and in the species tree used (whole-tree versus poriferan-only). The number of homology groups in each test is given in parentheses.

| **Node** | **Test set 2** | | | | | | | | | | | |
|---|---|---|---|---|---|---|---|---|---|---|---|---|
| | **AleRax** | | | | | | **Count** | | | | | |
| Test set | Test set 1 | | | Test set 2 | | | Test set 3 | | | Test set 4 | | |
| (homology groups in test) | Individually processed single gene trees, summed events (26,687) | | | Joint processed gene trees, summed events (26,687) | | | Joint processed, using whole species tree (26,687) | | | Joint processed, using poriferan only species tree, keeping minimum groups with >2 species (21,288) | | |
| | number | gained | lost | number | gained | lost | number | gained | lost | number | gained | lost |
| Node joining metazoa and choanoflagellates | 4490 | 758 | 166 | 4490 | - | - | 4105 | 729 | 231 | - | - | - |
| Last metazoan common ancestor | 7905 | 3760 | 345 | 7905 | - | - | 6177 | 2686 | 614 | - | - | - |
| Last poriferan common ancestor | 8506 | 992 | 391 | 8506 | - | - | 6581 | 710 | 306 | 6972 | - | - |
| LCA of Homoscleromorpha and Calcarea | 7770 | 389 | 1125 | 7770 | - | - | 6630 | 375 | 326 | 6004 | 0 | 320 |
| LCA of Hexactinellida and Demospongae | 7369 | 352 | 1489 | 7369 | - | - | 5560 | 475 | 1495 | 6512 | 1791 | 2251 |
| LCA of Homoscleromorpha | 6116 | 308 | 1962 | 6116 | - | - | 6060 | 567 | 1137 | 6004 | 0 | 439 |
| LCA of Calcarea | 7661 | 1081 | 1190 | 7661 | - | - | 6980 | 375 | 326 | 7681 | 2963 | 1725 |
| LCA of Hexactinellida | 5666 | 1548 | 3246 | 5666 | - | - | 5611 | 2263 | 2211 | 5647 | 2786 | 3651 |

### Table S7

**Table S7. Differences in gene family repertoire evolution for selected Gene Ontology terms.** Kruskal–Wallis tests of gene copy number per orthogroup among sponge groups. $p$ values are shown with Benjamini–Hochberg-adjusted $q$ values across families.

| GO | Description | copies kruskal p | copies kruskal q BH across families |
|---|---|---|---|
| GO:0003700 | DNA-binding transcription factor activity | 0.00 | 0.01 |
| GO:0007163 | establishment or maintenance of cell polarity | 0.32 | 0.40 |
| GO:0007267 | cell-cell signaling | 0.01 | 0.03 |
| GO:0010608 | post-transcriptional regulation of gene expression | 0.05 | 0.10 |
| GO:0040029 | epigenetic regulation of gene expression | 0.81 | 0.81 |
| GO:0007155 | cell adhesion | 0.33 | 0.40 |

### Table S8

**Table S8. Protein domains investigated for copy-number differences among sponge classes**. PFAM domains (or custom HMMs) grouped by functional category. Columns show the significance and direction of differences between Calcarea and Demospongiae, whether Hexactinellida are significantly reduced, and the proteome-level copy and family statistics. The last columns give the inferred expansion type (e.g. calcarean root, progressive). "n.s." is not significant, "N/A" means not testable or not recovered, and "no passing reconciled orthogroups" means no orthogroup passed filtering. * indicates a reduction in at least two other sponge groups, based on total proteome counts.

| **Category** | **PFAM domain** | **Short name** | **Comment** | **Significant difference between calcareans and Demospongae** (increase ↑ in calcareans, ↓ increase in demosponges) | | | | **Hexactinellids significantly reduced*** |
|---|---|---|---|---|---|---|---|---|
| | | | | **Proteome** | **Copies** | **Familes** | **Expansion type** | |
| **Cell signalling** | PF00110 | wnt | Wnt | 0.00222 | 0.0621 | 0.0621 | Calcarean root | Yes |
| | PF00688 | TGF_beta_GS | TGF-beta propeptide | N/A | - | - | - | N/A |
| | PF08515 | TGF_beta_GS | TGF-beta type-I receptor GS domain | N/A | - | - | - | N/A |
| | PF00019 | TGF_beta | TGF_beta | n.s. | - | - | - | Yes |
| | PF00066 | Notch | Protein kinase domain - receptor Ser/Thr kinase | N/A | - | - | - | N/A |
| | PF07684 | NODP | NODP domain | N/A | - | - | - | N/A |
| | PF00503 | G-alpha | G-alpha | 0.00734 | 0.0632 | 0.0142 | Calcarean root | n.s. |

| | | | | | | | | |
|---|---|---|---|---|---|---|---|---|
| | PF01392 | Fz | Fz / Frizzled-family domain | 0.0125 | 0.082 | n.s. | Calcarean root | Yes |
| | PF01534 | Frizzled | Frizzled/Smoothened cysteine-rich domain | 0.00071 | 0.00131 | 0.00464 | Calcarean root | Yes |
| | PF00167 | FGF | Fibroblast growth factor | N/A | - | - | - | N/A |
| | PF01414 | DSL | DSL domain - Delta/Serrate/LAG-2 ligand | 0.0228 | no passing reconciled orthogroups | no passing reconciled orthogroups | - | n.s. |
| | PF00610 | DEP | DEP - Dishevelled signalling domain | n.s. | - | - | - | Yes |
| | PF00028 | Cadherin | Cadherin | n.s. | - | - | - | n.s. |
| | PF01064 | Activin_recp | Activin receptor extracellular domain | N/A | - | - | - | N/A |
| | PF00003 | 7tm_3 | 7TM_3 | n.s. | - | - | - | Yes |
| | PF00002 | 7tm_2 | 7TM_2 / secretin-family GPCR | n.s. | - | - | - | n.s. |
| | PF00001 | 7tm_1 | 7TM_1 / rhodopsin-family GPCR | 0.0388 | n.s. | 0.0167 | Progressive | Yes |
| | PF00786 | PBD | | 0.0217 | 0.000682 | 0.0142 | Calcarean root | Yes |
| **Epigenetic regulation** | PF02146 | Sir2 | Sir2 - NAD-dependent deacetylase/sirtuin | n.s. | - | - | - | n.s. |

| | | | | | | | | |
|---|---|---|---|---|---|---|---|---|
| | PF00856 | SET | SET - histone lysine methyltransferase SET domain | n.s. | - | - | - | n.s. |
| | PF21549 | PRDM2_PR | PR domain zinc finger protein 2 | N/A | - | - | - | N/A |
| | PF01429 | MBD | MBD - methyl-CpG-binding domain | n.s. | - | - | - | Yes |
| | PF00850 | Hist_deacetyl | Hist_deacetyl - histone deacetylase | n.s. | - | - | - | n.s. |
| | PF00385 | Chromo | Chromodomain | n.s. | - | - | - | n.s. |
| | PF00651 | BTB | BTB/POZ - transcriptional corepressor recruitment | 0.00995 | 0.00466 | 0.00465 | Progressive | Yes |
| **Extracellular matrix** | PF00093 | VWC | von Willebrand factor type C (vWC) | N/A | - | - | | N/A |
| | PF02412 | TSP_3 | Thrombospondin type 3 repeat | n.s. * | - | - | | n.s. |
| | PF00090 | TSP_1 | Thrombospondin type 1 repeat | n.s. * | - | - | | n.s. |
| | PF00055 | Laminin_N | Laminin N-terminal domain | n.s. | - | - | | n.s. |

| | | | | | | | | |
|---|---|---|---|---|---|---|---|---|
| | PF02210 | Laminin_G_2 | Laminin-related domain | 0.00312 | n.s. | n.s. | | Yes |
| | PF00054 | Laminin_G_1 | Laminin G domain | 0.00274 | n.s. | n.s. | | Yes |
| | PF00053 | Laminin_EGF | Laminin EGF-like domain | N/A | - | - | | N/A |
| | PF00041 | fn3 | Fibronectin type III (FN3) | 0.005 | 0.00122 | 0.00149 | Progressive | Yes |
| | PF00040 | fn2 | Fibronectin type II | N/A | - | - | | N/A |
| | PF00039 | fn1 | Fibronectin type I | N/A | - | - | | N/A |
| | PF01391 | Collagen | Collagen triple-helix repeat | N/A | - | - | | N/A |
| | PF01410 | COLFI | Collagen C-terminal / fibrillar collagen-associated region | n.s. | - | - | | n.s. |
| | PF00630 | Filamin | Filamin | 0.0146 | no passing reconciled orthogroups | no passing reconciled orthogroups | - | Yes |
| **Kinases** | PF00069 | Pkinase | Pkinase | n.s. | - | - | | Yes |
| | PF07714 | PK_Tyr_Ser-Thr | PK_Tyr_Ser-Thr | n.s. | - | - | | Yes |
| **mRNA turnover** | PF03159 | XRN_N | XRN1/XRN2 catalytic exonuclease family; 5′→3′ degradation of | n.s. | - | - | | n.s. |

| | | | | | | | | |
|---|---|---|---|---|---|---|---|---|
| | | | decapped transcripts. | | | | | |
| | PF17846 | XRN_M | Helical catalytic-core domain unique to XRN1 family. | n.s. | - | - | | n.s. |
| | PF01139 | RtcB | Nuclear exosome-associated exonuclease. | n.s. | - | - | | n.s. |
| | PF00773 | RNB | Core catalytic fold of the exosome ring. | 0.0101 | 0.0344 | 0.00132 | Progressive | Yes |
| | PF00929 | RNase_T | RNase II / RRP44 / DIS3 family 3′→5′ exonucleases. | n.s. | - | - | | n.s. |
| | PF01398 | PIN | Endoribonuclease domain in DIS3/RRP44 and several RNA-decay proteins. | n.s. | - | - | | n.s. |
| | PF04028 | DUF374 | CCR4 deadenylase catalytic domain (EEP family). | N/A | - | - | | N/A |
| | PF11995 | DUF3490 | PAN2 deadenylase catalytic domain. | N/A | - | - | | N/A |
| | PF09455 | DCP2 | mRNA decapping enzyme DCP2 (Nudix decapping enzyme). | n.s. | - | - | | n.s. |

| | | | | | | | | |
|---|---|---|---|---|---|---|---|---|
| | PF01984 | CAF1 | CCR4–NOT deadenylase catalytic domain. | n.s. | - | - | | n.s. |
| | PF00013 | KH_1 | KH domain binds RNA, and can function in RNA recognition | 0.00418 | 0.00556 | 0.232 | Calcarean root | n.s. |
| **Phosphatases** | PF00102 | Y_phosphatase | Y_phosphatase | n.s. | - | - | | n.s. |
| | PF00481 | PP2Cc | PP2C | n.s. | - | - | | Yes |
| **Transcription factors** | PF01422 | zf-NF-X1 | NF-X1-type zinc-finger domain | N/A | - | - | | N/A |
| | PF02891 | zf-MIZ | MIZ-type zinc-finger domain | n.s. | - | - | | n.s. |
| | PF10601 | zf-LITAF-like | LITAF-like zinc-binding domain | n.s. | - | - | | Increased |
| | PF00642 | zf-CCCH | CCCH-type zinc-finger domain | N/A | - | - | | N/A |
| | Miscellaneous | zf-C4 (custom HMM) | Nuclear-receptor C4 zinc-finger DNA-binding domain; custom HMM | n.s. | - | - | | n.s. |
| | PF01530 | zf-C2HC | C2HC-type zinc-finger domain | n.s. | - | - | | n.s. |
| | PF00096 | zf-C2H2 | C2H2-type zinc-finger domain | N/A | - | - | | N/A |

| | | | | | | | | |
|---|---|---|---|---|---|---|---|---|
| | PF02892 | zf-BED | BED-type zinc-finger domain | n.s. | - | - | | n.s. |
| | PF01167 | Tub | Tubby C-terminal DNA-binding domain | n.s. | - | - | | n.s. |
| | PF01166 | TSC22 | TSC22/dip/bun family leucine zipper domain | N/A | - | - | | N/A |
| | Thyroid_Hormone_Receptor-like | THR-like (custom HMM) | Thyroid hormone receptor-like nuclear receptor domain; custom HMM | n.s. | - | - | | Yes |
| | PF05485 | THAP | THAP zinc-dependent DNA-binding domain | n.s. | - | - | | n.s. |
| | PF03529 | TF_Otx | Otx-type transcription factor domain | N/A | - | - | | N/A |
| | PF03299 | TF_AP-2 | Transcription factor AP-2 domain | N/A | - | - | | N/A |
| | PF01285 | TEA | TEA/ATTS DNA-binding domain | 0.0015 | 0.000637 | n.s. | Calcarean root | n.s. |
| | PF00907 | T-box | T-box DNA-binding domain | n.s. | - | - | | Yes |
| | PF02864 | STAT_bind | STAT DNA-binding domain | 0.0432 | n.s. | n.s. | | n.s. |

| | | | | | | | | |
|---|---|---|---|---|---|---|---|---|
| | PF00319 | SRF-TF | SRF-type/MADS-box DNA-binding domain | 0.0055 | n.s. | n.s. | | n.s. |
| | Steroidogenic_Factor-like | SF-like (custom HMM) | Steroidogenic factor-like nuclear receptor domain; custom HMM | n.s. | - | - | | n.s. |
| | PF01342 | SAND | SAND DNA-binding domain | n.s. | - | - | | Yes |
| | PF00853 | Runt | Runt DNA-binding domain | 0.0154 | n.s. | n.s. | | n.s. |
| | PF00554 | RHD | Rel homology domain (RHD) | 0.00011 | no passing reconciled orthogroups | no passing reconciled orthogroups | | Yes |
| | PF02257 | RFX_DNA_bind | RFX DNA-binding domain | n.s. | - | - | | n.s. |
| | PF00157 | Pou | POU-specific domain | n.s. | - | - | | Yes |
| | PF02229 | PC4 | PC4 transcriptional coactivator domain | n.s. | - | - | | n.s. |
| | PF00292 | PAX | Paired-box (PAX) DNA-binding domain | n.s. | - | - | | n.s. |
| | PF00870 | P53 | p53 DNA-binding domain | 0.0092 | 0.0153 | 0.0942 | Calcarean root | n.s. |
| | PF10491 | Nrf1_DNA-bind | Nrf1 DNA-binding domain | >0.0001 | 0.0000387 | n.s. | Calcarean root | Yes |

| | | | | | | | | |
|---|---|---|---|---|---|---|---|---|
| | Nerve_Growth_Factor_IB-like | NGFIB-like (custom HMM) | NGFIB/Nur77-like nuclear receptor domain; custom HMM | n.s. | - | - | | n.s. |
| | NFYC | NFYC (custom HMM) | NF-YC DNA-binding/transcription factor domain; custom HMM | n.s. | - | - | | n.s. |
| | NFYB | NFYB (custom HMM) | NF-YB DNA-binding/transcription factor domain; custom HMM | n.s. | - | - | | n.s. |
| | PF05224 | NDT80_PhoG | NDT80/PhoG-like DNA-binding domain | n.s. | - | - | | n.s. |
| | PF15065 | NCU-G1 | NCU-G1 domain | n.s. | - | - | | n.s. |
| | PF00249 | Myb_DNA-bind | Myb DNA-binding domain | n.s. | - | - | | n.s. |
| | PF03165 | MH1 | MH1 DNA-binding domain | 0.00726 | 0.000706 | 0.000256 | Calcarean root | n.s. |
| | PF01429 | MBD | Methyl-CpG-binding domain (MBD) | n.s. | - | - | | Yes |
| | PF09738 | LRRFIP | LRRFIP DNA-binding domain | n.s. | - | - | | n.s. |
| | PF00605 | IRF | Interferon regulatory factor (IRF) DNA-binding domain | 0.00044 | n.s. | 0.0116 | widespread, root possibly | n.s. |

| | | | | | | | | |
|---|---|---|---|---|---|---|---|---|
| | PF05225 | HTH_psq | Pipsqueak-type helix-turn-helix domain | n.s. | - | - | | n.s. |
| | PF00447 | HSF_DNA-bind | Heat-shock factor DNA-binding domain | n.s. | - | - | | n.s. |
| | PF05044 | HPD | Homeobox prospero-like DNA-binding domain (HPD) | N/A | - | - | | N/A |
| | PF00046 | Homeobox | Homeobox DNA-binding domain | 0.00039 | no passing reconciled orthogroups | no passing reconciled orthogroups | | n.s. |
| | HMGA | HMGA (custom HMM) | HMGA DNA-binding domain; custom HMM | N/A | - | - | | N/A |
| | PF00505 | HMG_box | HMG-box DNA-binding domain | 0.0017 | n.s. | 0.015 | Calcarean root | Yes |
| | PF00010 | HLH | Helix-loop-helix (HLH) DNA-binding domain | 0.0083 | 0.0853 | 0.925 | Calcarean root | Yes |
| | PF02946 | GTF2I | GTF2I repeat/domain | N/A | - | - | | N/A |
| | PF03615 | GCM | GCM DNA-binding domain | N/A | - | - | | N/A |
| | PF07842 | GCFC | GC-rich sequence DNA-binding factor (GCFC) domain | n.s. | - | - | | n.s. |

| | | | | | | | | |
|---|---|---|---|---|---|---|---|---|
| | PF00320 | GATA | GATA-type zinc-finger domain | n.s. | - | - | | n.s. |
| | PF09237 | GAGA | GAGA-binding zinc-finger domain | N/A | - | - | | N/A |
| | PF00250 | Fork_head | Forkhead DNA-binding domain | n.s. | - | - | | Yes |
| | PF00178 | Ets | ETS DNA-binding domain | 0.0044 | 0.0137 | 0.00659 | Calcarean root | Yes |
| | Estrogen_Receptor-like | ESR-like (custom HMM) | Estrogen receptor-like nuclear receptor domain; custom HMM | n.s. | - | - | | Yes |
| | PF02319 | E2F_TDP | E2F/DP DNA-binding domain | N/A | - | - | | N/A |
| | PF00751 | DM | DM DNA-binding domain | n.s. * | - | - | | n.s. |
| | DACH | DACH (custom HMM) | DACH DNA-binding domain; custom HMM | N/A | - | - | | N/A |
| | PF02376 | CUT | CUT DNA-binding domain | n.s. * | - | - | | n.s. |
| | PF00859 | CTF_NFI | CTF/NFI DNA-binding domain | N/A | - | - | | N/A |
| | PF16019 | CSRNP_N | CSRNP N-terminal domain | N/A | - | - | | N/A |

| | | | | | | | | |
|---|---|---|---|---|---|---|---|---|
| | PF00313 | CSD | Cold-shock DNA-binding domain (CSD) | n.s. | - | - | | n.s. |
| | PF04516 | CP2 | CP2 transcription factor domain | n.s. | - | - | | n.s. |
| | Transcription_factor_COE | COE (custom HMM) | COE/EBF transcription factor DNA-binding domain; custom HMM | N/A | - | - | | N/A |
| | PF03859 | CG-1 | CG-1 DNA-binding domain | n.s. | - | - | | n.s. |
| | PF02045 | CBFB_NFYA | CBF-beta/NF-YA domain | n.s. | - | - | | n.s. |
| | PF02312 | CBF_beta | CBF-beta domain | n.s. | - | - | | n.s. |
| | TF_bZIP | bZIP (custom HMM) | Basic leucine-zipper (bZIP) DNA-binding domain; custom HMM | 0.009 | 0.0593 | n.s. | Calcarean root | n.s. |
| | PF09270 | BTD | CSL transcription factor beta-trefoil domain (BTD) | n.s. | - | - | | n.s. |
| | PF00651 | BTB | BTB/POZ domain; ZBTB-family-associated | 0.00995 | 0.00466 | 0.00465 | root and progressive | Yes |
| | PF01388 | ARID | ARID DNA-binding domain | n.s. | - | - | | n.s. |

| | | | | | | | | |
|---|---|---|---|---|---|---|---|---|
| | PF05110 | AF-4 | AF-4 domain | N/A | - | - | | N/A |
| **Ubiquitination** | PF00097 | zf-C3HC4 | RING finger C3HC4 | N/A | - | - | | N/A |
| | PF00179 | UQ_con | Ubiquitin-conjugating / E2 catalytic domain | n.s. | - | - | | n.s. |
| | PF00646 | F-box | F-box | N/A | - | - | | N/A |
| **Transporters** | PF01490 | Aa_trans | amino acid transporter | 0.00308 | 0.00232 | 0.0476 | Calcarean root | n.s. |
| | PF01459 | Porin_3 | Eukaryotic porin | 0.00019 | 0.000906 | n.s. | Calcarean root | n.s. |

### Table S9

**Table S9. Gene copy-number conservation and cell-cluster expression breadth**. Marker genes are genes identified as markers of at least one *S. lacustris* cell cluster. Family-level analyses include only multi-copy relationships containing at least two marker genes. Expected family union breadth was estimated from real *S. lacustris* marker genes matched exactly to the individual marker breadths of the constituent paralogues. Positive Δ breadth indicates greater-than-expected partitioning of paralog expression among cell clusters, whereas negative values indicate greater-than-expected overlap. BH *q* values are Benjamini–Hochberg-adjusted population-level tests. Because substantially fewer *S. lacustris* genes were recovered as markers, fewer relationships were informative for family-level analyses; absolute marker-recovery rates should therefore not be interpreted as direct biological differences between the species.

| Evolutionary population | Relationships | Genes | Marker genes, n (%) | Mean individual marker breadth | Informative families | Observed family union breadth | Expected family union breadth | Δ breadth | BH *q* |
|---|---|---|---|---|---|---|---|---|---|
| **Metazoan 1:1:1:1** | 266 | 266 | 31 (11.7) | 2.55 | - | - | - | - | - |
| **Porifera 1:1** | 402 | 402 | 48 (11.9) | 2.65 | - | - | - | - | - |
| **Porifera 1:many -** (Sycon single, *Spongilla* many) | 475 | 1,146 | 162 (14.1) | 2.85 | 22 | **6.23** | 6.28 | −0.06 | .924 |
| **Porifera many:1 -** (Sycon many, *Spongilla* single) | 75 | 75 | 8 (10.7) | 3.00 | - | - | - | - | - |
| **Porifera many:many** | 107 | 333 | 49 (14.7) | 2.80 | 11 | **6.09** | 5.99 | +0.10 | .683 |
| **Recent *Sycon* paralogues** | 2,915 | 8,755 | 1,091 (12.5) | 2.96 | 170 | **6.48** | 6.32 | **+0.15** | $\mathbf{1.10 \times 10^{-4}}$ |

### Table S10

**Table S10. HCR probes and amplifiers**. Genes targeted by mRNA *in situ* HCR, with gene ID and name, expected cell type, NCBI protein and mRNA accessions, the Seurat clusters in which each gene is a marker, and the amplifier (hairpin set) used.

| Gene ID | Gene name | Expected cell type | NCBI protein | NCBI mRNA | Seurat clusters | Amplifier |
|---|---|---|---|---|---|---|
| g11976 | *SoxE* | Choanocytes | XP_065189331.1 | XM_065333259.1 | 1; 7; 11; 16; 21; 23; 25 | B5 |
| g4312 | *Mpeg1* | Myopeptidocyes-like choanocytes | XP_065195200.1 | XM_065339128.1 | 21; 26 | B2 |
| g7679 | *Laminin* | Accessory cells | XP_065181086.1 | XM_065325014.1 | 30 | B2 |
| g7906 | *Spiculin* | Sclerocytes-like choanocytes | SIP56244.1 | N/A | 25 | B2 |
| g11545 | *Granulin* | Oocytes/early-embryos | XP_065188571.1 | XM_065332499.1 | 17; 19; 24; 27; 32 | B4 |
| g6996 | *WntN* | Metabolocytes-like early embryos | XP_065179495.1 | XM_065323423.1 | 15 | B2 |

### Table S11

**Table S11. Taxon set used in the comparative genomics analysis**.

| Species name | Accession / resource folder | Source | NCBI Taxonomy ID | AUGUSTUS model where proteins predicted | Number protein sequences | BUSCO missing % | Lineage information | | | |
| --- | --- | --- | --- | --- | --- | --- | --- | --- | --- | --- |
| *Branchiostoma belcheri* | GCF_001625305.1 | Refseq | 7741 | - | 34675 | 0.1 | Bilateria | Deuterostomia | Chordata | Cephalochordata |
| *Alligator sinensis* | GCF_000455745.1 | Refseq | 38654 | - | 43105 | 0.9 | Bilateria | Deuterostomia | Chordata | Craniata |
| *Anolis carolinensis* | GCF_000090745.1 | Refseq | 28377 | - | 34826 | 4.5 | Bilateria | Deuterostomia | Chordata | Craniata |
| *Bos taurus* | GCF_002263795.2 | Refseq | 9913 | - | 63628 | 0 | Bilateria | Deuterostomia | Chordata | Craniata |
| *Canis lupus* | GCF_000002285.5 | Refseq | 9615 | - | 62347 | 1 | Bilateria | Deuterostomia | Chordata | Craniata |
| *Carcharodon carcharias* | GCF_017639515.1 | Refseq | 13397 | - | 44456 | 0.3 | Bilateria | Deuterostomia | Chordata | Craniata |
| *Chelonia mydas* | GCF_015237465.2 | Refseq | 8469 | - | 71110 | 0 | Bilateria | Deuterostomia | Chordata | Craniata |
| *Danio rerio* | GCF_000002035.5 | Refseq | 7955 | - | 46451 | 0 | Bilateria | Deuterostomia | Chordata | Craniata |
| *Dromaius novaehollandiae* | GCF_003342905.1 | Refseq | 8790 | - | 31311 | 0.1 | Bilateria | Deuterostomia | Chordata | Craniata |
| *Elephas maximus* | GCF_024166365.1 | Refseq | 99487 | - | 53692 | 0 | Bilateria | Deuterostomia | Chordata | Craniata |
| *Gallus gallus* | GCF_016699485.2 | Refseq | 9031 | - | 68683 | 0.4 | Bilateria | Deuterostomia | Chordata | Craniata |
| *Homo sapiens* | GCF_009914755.1 | Refseq | 9606 | - | 129717 | 0 | Bilateria | Deuterostomia | Chordata | Craniata |
| *Latimeria chalumnae* | GCF_000225785.1 | Refseq | 7897 | - | 34251 | 0.6 | Bilateria | Deuterostomia | Chordata | Craniata |
| *Macaca mulatta* | GCF_003339765.1 | Refseq | 9544 | - | 67976 | 0.1 | Bilateria | Deuterostomia | Chordata | Craniata |
| *Megalops atlanticus* | GCA_019176425.1 | Genbank | 7932 | - | 23905 | 1.5 | Bilateria | Deuterostomia | Chordata | Craniata |
| *Rana temporaria* | GCF_905171775.1 | Refseq | 8407 | - | 41969 | 0.7 | Bilateria | Deuterostomia | Chordata | Craniata |
| *Tachyglossus aculeatus* | GCF_015852505.1 | Refseq | 9261 | - | 33269 | 0.7 | Bilateria | Deuterostomia | Chordata | Craniata |
| *Xenopus tropicalis* | GCF_000004195.4 | Refseq | 8364 | - | 45093 | 0.4 | Bilateria | Deuterostomia | Chordata | Craniata |
| *Ciona intestinalis* | GCF_000224145.3 | Refseq | 7719 | - | 21096 | 2.4 | Bilateria | Deuterostomia | Chordata | Tunicata |
| *Styela clava* | GCF_013122585.1 | Refseq | 7725 | - | 27445 | 3.6 | Bilateria | Deuterostomia | Chordata | Tunicata |
| *Asterias rubens* | GCA_902459465.2 | Genbank | 7604 | *Leptasterias sp* | 24505 | 2.8 | Bilateria | Deuterostomia | Echinodermata | Eleutherozoa |
| *Astrospartus mediterraneus* | GCA_964277075.1 | Genbank | 691888 | *Leptasterias sp* | 43901 | 30.1 | Bilateria | Deuterostomia | Echinodermata | Eleutherozoa |

| | | | | | | | | | | |
|---|---|---|---|---|---|---|---|---|---|---|
| *Luidia clathrata* | GCF_902459465.1 | Refseq | 133437 | - | 24049 | 0.4 | Bilateria | Deuterostomia | Echinodermata | Eleutherozoa |
| *Ophiura sarsii* | GCA_043643665.1 | Genbank | 2692762 | *Leptasterias sp* | 56115 | 8.6 | Bilateria | Deuterostomia | Echinodermata | Eleutherozoa |
| *Plazaster borealis* | GCA_021014325.1 | Genbank | 466999 | *Leptasterias sp* | 33668 | 2.7 | Bilateria | Deuterostomia | Echinodermata | Eleutherozoa |
| *Apostichopus japonicus* | GCA_037975245.1 | Genbank | 307972 | *Strongylocentrotus purpuratus* | 24756 | 7.6 | Bilateria | Deuterostomia | Echinodermata | Eleutherozoa |
| *Arbacia lixula* | GCA_963669155.1 | Genbank | 7640 | *Strongylocentrotus purpuratus* | 32191 | 1.3 | Bilateria | Deuterostomia | Echinodermata | Eleutherozoa |
| *Diadema setosum* | GCA_964275005.1 | Genbank | 31175 | *Strongylocentrotus purpuratus* | 43301 | 1.8 | Bilateria | Deuterostomia | Echinodermata | Eleutherozoa |
| *Holothuria leucospilota* | GCA_029531755.1 | Genbank | 206669 | - | 33857 | 3.6 | Bilateria | Deuterostomia | Echinodermata | Eleutherozoa |
| *Lytechinus variegatus* | GCF_018143015.1 | Refseq | 7654 | - | 33682 | 0.1 | Bilateria | Deuterostomia | Echinodermata | Eleutherozoa |
| *Mesocentrotus franciscanus* | GCA_037976565.1 | Genbank | 1328066 | *Strongylocentrotus purpuratus* | 36712 | 3.6 | Bilateria | Deuterostomia | Echinodermata | Eleutherozoa |
| *Leptometra celtica* | GCA_964341645.1 | Genbank | 1320720 | *Strongylocentrotus purpuratus* | 15049 | 17.6 | Bilateria | Deuterostomia | Echinodermata | Pelmatozoa |
| *Saccoglossus sp* | GCA_040954625.2 | Genbank | 10222 | - | 29334 | 1.6 | Bilateria | Deuterostomia | Hemichordata | Enteropneusta |
| *Ptychodera flava* | GCA_041260155.1 | Refseq | 63121 | - | 50798 | 0.1 | Bilateria | Deuterostomia | Hemichordata | Enteropneusta |
| *Glandiceps talaboti* | GCA_964340395.1 | Genbank | 1443217 | *Ptychodera flava* | 22407 | 27.5 | Bilateria | Deuterostomia | Hemichordata | Enteropneusta |
| *Acyrthosiphon pisum* | GCF_005508785.2 | Refseq | 7029 | - | 27907 | 3.9 | Bilateria | Protostomia | Ecdysozoa | Panarthropoda |
| *Apis mellifera* | GCF_003254395.2 | Refseq | 7460 | - | 23471 | 1.2 | Bilateria | Protostomia | Ecdysozoa | Panarthropoda |
| *Chrysoperla carnea* | GCF_905475395.1 | Refseq | 189513 | - | 17649 | 2.4 | Bilateria | Protostomia | Ecdysozoa | Panarthropoda |
| *Daphnia magna* | GCF_020631705.1 | Refseq | 35525 | - | 28221 | 1.8 | Bilateria | Protostomia | Ecdysozoa | Panarthropoda |
| *Drosophila melanogaster* | GCA_000001215.4 | Refseq | 7227 | - | 13986 | 3.1 | Bilateria | Protostomia | Ecdysozoa | Panarthropoda |
| *Gryllus bimaculatus* | GCA_017312745.1 | Genbank | 6999 | - | 17871 | 4.2 | Bilateria | Protostomia | Ecdysozoa | Panarthropoda |
| *Limulus polyphemus* | GCA_047678235.1 | Genbank | 6850 | *Bombus impatiens1* | 77982 | 34.4 | Bilateria | Protostomia | Ecdysozoa | Panarthropoda |
| *Megalurothrips usitatus* | GCA_026979955.1 | Genbank | 439358 | - | 11617 | 11 | Bilateria | Protostomia | Ecdysozoa | Panarthropoda |
| *Pieris rapae* | GCF_905147795.1 | Refseq | 64459 | - | 20497 | 2.8 | Bilateria | Protostomia | Ecdysozoa | Panarthropoda |
| *Strigamia acuminata* | GCA_949358305.1 | Genbank | 1255758 | tribolium2012 | 29222 | 25.1 | Bilateria | Protostomia | Ecdysozoa | Panarthropoda |
| *Tigriopus californicus* | GCA_007210705.1 | Refseq | 6832 | - | 21516 | 3 | Bilateria | Protostomia | Ecdysozoa | Panarthropoda |
| *Tribolium castaneum* | GCF_000002335.3 | Refseq | 7070 | - | 22610 | 1 | Bilateria | Protostomia | Ecdysozoa | Panarthropoda |
| *Priapulus caudatus* | GCF_000485595.1 | Refseq | 37621 | - | 20692 | 3.7 | Bilateria | Protostomia | Ecdysozoa | Scalidophora |

| | | | | | | | | | | |
|---|---|---|---|---|---|---|---|---|---|---|
| *Brachionus plicatilis* | GCA_003710015.1 | Genbank | 10195 | - | 52286 | 6 | Bilateria | Protostomia | Spiralia | Gnathifera |
| *Rotaria socialis* | GCA_905331485.1 | Genbank | 392032 | - | 33327 | 2.7 | Bilateria | Protostomia | Spiralia | Gnathifera |
| *Sipunculus nudus* | GCA_026874595.1 | Genbank | 6446 | *Notospermus geniculatus* | 45638 | 39.6 | Bilateria | Protostomia | Spiralia | Lophotrochozoa |
| *Lingula anatina* | GCF_001039355.2 | Refseq | 7574 | - | 41392 | 0.3 | Bilateria | Protostomia | Spiralia | Lophotrochozoa |
| *Lottia gigantea* | GCA_000327385.1 | Refseq | 225164 | - | 23818 | 2.8 | Bilateria | Protostomia | Spiralia | Lophotrochozoa |
| *Octopus sinensis* | GCA_006345805.1 | Refseq | 2607531 | - | 36112 | 0.4 | Bilateria | Protostomia | Spiralia | Lophotrochozoa |
| *Pecten maximus* | GCF_902652985.1 | Refseq | 6579 | - | 39918 | 0.4 | Bilateria | Protostomia | Spiralia | Lophotrochozoa |
| *Lineus lacteus* | GCA_965152395.1 | Genbank | 947578 | *Notospermus geniculatus* | 24898 | 3.4 | Bilateria | Protostomia | Spiralia | Lophotrochozoa |
| *Notospermus geniculatus* | GCA_002633025.1 | Genbank | 416868 | *Notospermus geniculatus* | 50147 | 5.1 | Bilateria | Protostomia | Spiralia | Lophotrochozoa |
| *Tubulanus polymorphus* | GCA_964204645.2 | Refseq | 672921 | - | 23245 | 0.3 | Bilateria | Protostomia | Spiralia | Lophotrochozoa |
| *Phoronis australis* | GCA_002633005.1 | Genbank | 115415 | *Notospermus geniculatus* | 19001 | 14.6 | Bilateria | Protostomia | Spiralia | Lophotrochozoa |
| *Nematostella vectensis* | GCF_932526225.1 | Refseq | 45351 | - | 32370 | 2.1 | Cnidaria | Anthozoa | Hexacorallia | Actiniaria |
| *Acropora millepora* | GCF_013753865.1 | Refseq | 45264 | - | 41860 | 2.2 | Cnidaria | Anthozoa | Hexacorallia | Scleractinia |
| *Pocillopora verrucosa* | GCF_036669915.1 | Refseq | 203993 | - | 37406 | 1.8 | Cnidaria | Anthozoa | Hexacorallia | Scleractinia |
| *Hydra vulgaris* | GCF_038396675.1 | Refseq | 6087 | - | 33388 | 4.6 | Cnidaria | Hydrozoa | Hydroidolina | Anthoathecata |
| *Clytia hemisphaerica* | GCF_902728285.1 | Refseq | 252671 | - | 26999 | 4.9 | Cnidaria | Hydrozoa | Hydroidolina | Leptothecata |
| *Aurelia aurita* | GCA_004194395.1 | Genbank | 2496131 | *Aurelia aurita* | 25212 | 15.9 | Cnidaria | Scyphozoa | Semaeostomeae | Ulmaridae |
| *Monosiga brevicollis* | GCF_000002865.3 | Refseq | 431895 | - | 9202 | 32.3 | Opisthokonta | Choanoflagellata | - | - |
| *Salpingoeca rosetta* | GCF_000188695.1 | Refseq | 946362 | - | 11618 | 24.6 | Opisthokonta | Choanoflagellata | - | - |
| *Capsaspora owczarzaki* | GCF_000151315.2 | Refseq | 595528 | - | 8621 | 19.8 | Opisthokonta | Filasterea | - | - |
| *Spizellomyces punctatus* | GCA_000182565.2 | Refseq | 645134 | - | 8950 | 24.1 | Opisthokonta | Fungi | - | - |
| *Sphaeroforma arctica* | GCF_001186125.1 | Refseq | 667725 | - | 18213 | 34.4 | Opisthokonta | Ichthyosporea | - | - |
| *Fonticula alba* | GCF_000388065.1 | Refseq | 691883 | - | 5901 | 53.4 | Opisthokonta | Rotosphaerida | - | - |
| *Parvularia atlantis* | Transcriptome | EukProt | 1993908 | - | 22303 | 29.8 | Opisthokonta | Rotosphaerida | - | - |
| *Placozoa H4* | Genome | Tessler 2022 | 3043704 | *Trichoplax adhaerens* | 12330 | 5.5 | Placozoa | Uniplacotomia | Hoilungea | Hoilungea |

| | | | | | | | | | | |
|---|---|---|---|---|---|---|---|---|---|---|
| *Placozoa H6* | Genome | Tessler 2022 | 3043704 | *Trichoplax adhaerens* | 11763 | 10.1 | Placozoa | Uniplacotomia | Hoilungea | Hoilungea |
| *Trichoplax adhaerens* | GCF_000150275.1 | Refseq | 10228 | - | 11304 | 5.8 | Placozoa | Uniplacotomia | Trichoplacea | Trichoplacidae |
| *Trichoplax sp* | GCA_003344405.1 | Genbank | 10228 | - | 11304 | 3 | Placozoa | Uniplacotomia | Trichoplacea | Trichoplacidae |
| *Placozoa H11* | Genome | Tessler 2022 | 401701 | *Trichoplax adhaerens* | 9606 | 20.2 | Placozoa | - | - | - |
| *Grantia compressa* | Transcriptome | - | 196260 | - | 33948 | 11.6 | Porifera | Calcarea | Calcaronea | Leucosolenida |
| *Leucosolenia complicata* | Transcriptome | - | 433461 | - | 92106 | 7.4 | Porifera | Calcarea | Calcaronea | Leucosolenida |
| *Sycon ciliatum* | GCF_964019385.1 | Refseq | 27933 | - | 25112 | 9.2 | Porifera | Calcarea | Calcaronea | Leucosolenida |
| *Clathrina lutea* | GCA_028571005.1 | Genbank | 2020472 | *Amphimedon queenslandica* | 125439 | 49.4 | Porifera | Calcarea | Calcinea | Clathrinida |
| *Nicola tetela* | GCA_028565695.1 | Genbank | 1853779 | *Amphimedon queenslandica* | 87177 | 45.1 | Porifera | Calcarea | Calcinea | Clathrinida |
| *Pericharax orientalis* | Transcriptome | - | 2027427 | - | 23918 | 37.5 | Porifera | Calcarea | Calcinea | Clathrinida |
| *Agelas oroides* | GCA_949130485.1 | Genbank | 72715 | *Amphimedon queenslandica* | 30499 | 44.8 | Porifera | Demospongiae | Heteroscleromorpha | Agelasida |
| *Agelas tubulata* | GCA_964245335.1 | Genbank | 333315 | *Amphimedon queenslandica* | 116336 | 39.9 | Porifera | Demospongiae | Heteroscleromorpha | Agelasida |
| *Stylissa carteri* | Transcriptome | - | 279588 | - | 46287 | 29.8 | Porifera | Demospongiae | Heteroscleromorpha | Axinellida |
| *Phakellia ventilabrum* | GCA_964276595.1 | Genbank | 942649 | *Amphimedon queenslandica* | 26523 | 38.1 | Porifera | Demospongiae | Heteroscleromorpha | Axinellida |
| *Axinella damicornis* | GCA_963931865.1 | Genbank | 72671 | *Amphimedon queenslandica* | 103539 | 44.9 | Porifera | Demospongiae | Heteroscleromorpha | Axinellida |
| *Phakellia robusta* | GCA_964264905.1 | Genbank | 2738514 | *Amphimedon queenslandica* | 23381 | 45.8 | Porifera | Demospongiae | Heteroscleromorpha | Axinellida |
| *Cliona varians* | GCA_978019905.1 | Genbank | 297654 | *Amphimedon queenslandica* | 28114 | 26.9 | Porifera | Demospongiae | Heteroscleromorpha | Clionaida |
| *Spheciospongia papillosa* | GCA_982375275.1 | Genbank | 3133104 | *Amphimedon queenslandica* | 54142 | 19.6 | Porifera | Demospongiae | Heteroscleromorpha | Clionaida |
| *Haliclona xena* | GCA_964277205.1 | Genbank | 177572 | *Amphimedon queenslandica* | 14675 | 22.6 | Porifera | Demospongiae | Heteroscleromorpha | Haplosclerida |
| *Amphimedon queenslandica* | GCA_016292275.1 | Genbank | 400682 | *Amphimedon queenslandica* | 23632 | 17.4 | Porifera | Demospongiae | Heteroscleromorpha | Haplosclerida |
| *Petrosia ficiformis* | Transcriptome | - | 68564 | - | 37953 | 14.4 | Porifera | Demospongiae | Heteroscleromorpha | Haplosclerida |

| | | | | | | | | | | |
|---|---|---|---|---|---|---|---|---|---|---|
| *Xestospongia muta* | GCA_963693285.1 | Genbank | 178552 | *Amphimedon queenslandica* | 19001 | 22 | Porifera | Demospongiae | Heteroscleromorpha | Haplosclerida |
| *Crambe crambe* | GCA_963924555.1 | Genbank | 3722 | *Amphimedon queenslandica* | 22882 | 25.4 | Porifera | Demospongiae | Heteroscleromorpha | Poecilosclerida |
| *Mycale lingua* | GCA_977013855.1 | Genbank | 698783 | *Amphimedon queenslandica* | 81077 | 37.1 | Porifera | Demospongiae | Heteroscleromorpha | Poecilosclerida |
| *Weberella bursa* | GCA_965644515.1 | Genbank | 1391061 | *Amphimedon queenslandica* | 17945 | 34.4 | Porifera | Demospongiae | Heteroscleromorpha | Polymastiida |
| *Ephydatia muelleri* | GCA_013339895.1 | Genbank | 6052 | *Amphimedon queenslandica* | 50384 | 46.4 | Porifera | Demospongiae | Heteroscleromorpha | Spongillida |
| *Spongilla lacustris* | GCA_949361645.1 | Genbank | 6055 | *Amphimedon queenslandica* | 31171 | 50.3 | Porifera | Demospongiae | Heteroscleromorpha | Spongillida |
| *Halichondria panicea* | GCF_963675165.1 | Refseq | 6063 | - | 25989 | 6.4 | Porifera | Demospongiae | Heteroscleromorpha | Suberitida |
| *Suberites ficus* | GCA_977118375.1 | Genbank | 86007 | *Amphimedon queenslandica* | 16773 | 20.4 | Porifera | Demospongiae | Heteroscleromorpha | Suberitida |
| *Tethya wilhelma* | GCA_964030475.1 | Genbank | 463344 | *Amphimedon queenslandica* | 24008 | 23.4 | Porifera | Demospongiae | Heteroscleromorpha | Tethyida |
| *Stelletta rhaphidiophora* | GCA_965196945.1 | Genbank | 1006808 | *Amphimedon queenslandica* | 18858 | 33.3 | Porifera | Demospongiae | Heteroscleromorpha | Tetractinellida |
| *Geodia parva* | GCA_964274955.1 | Genbank | 1390724 | *Amphimedon queenslandica* | 62276 | 44 | Porifera | Demospongiae | Heteroscleromorpha | Tetractinellida |
| *Dysidea avara* | GCF_963678975.1 | Refseq | 196820 | - | 38780 | 6 | Porifera | Demospongiae | Keratosa | Dictyoceratida |
| *Spongia lamella* | GCA_963930835.2 | Genbank | 3062688 | *Amphimedon queenslandica* | 14829 | 56.8 | Porifera | Demospongiae | Keratosa | Dictyoceratida |
| *Chondrosia reniformis* | Transcriptome | - | 68574 | - | 37589 | 6 | Porifera | Demospongiae | Verongimorpha | Chondrillida |
| *Halisarca caerulea* | GCA_963170055.1 | Genbank | 858189 | *Amphimedon queenslandica* | 23551 | 43.6 | Porifera | Demospongiae | Verongimorpha | Chondrillida |
| *Aphrocallistes vastus* | Transcriptome | - | 83887 | - | 19835 | 12.9 | Porifera | Hexactinellida | Hexasterophora | Hexactinosida |
| *Aphrocallistes beatrix* | GCA_963281255.1 | Genbank | 398365 | *Amphimedon queenslandica* | 16301 | 24.9 | Porifera | Hexactinellida | Hexasterophora | Hexactinosida |
| *Farrea occa* | GCA_057556815.1 | Genbank | 97977 | *Amphimedon queenslandica* | 21958 | 21.7 | Porifera | Hexactinellida | Hexasterophora | Hexactinosida |
| *Bolosoma cyanae* | GCA_964258925.1 | Genbank | 3014158 | *Amphimedon queenslandica* | 15058 | 24.4 | Porifera | Hexactinellida | Hexasterophora | Lyssacinosida |
| *Oopsacas minuta* | GCA_024704765.1 | Genbank | 111878 | - | 16264 | 14.7 | Porifera | Hexactinellida | Hexasterophora | Lyssacinosida |

| | | | | | | | | | | |
|---|---|---|---|---|---|---|---|---|---|---|
| *Oscarella lobularis* | GCA_947507585.1 | Genbank | 121494 | *Amphimedon queenslandica* | 27362 | 32.1 | Porifera | Homoscleromorpha | Homosclerophorida | Oscarellidae |
| *Corticium candelabrum* | GCF_963422355.1 | Refseq | 121492 | - | 25281 | 4.3 | Porifera | Homoscleromorpha | Homosclerophorida | Plakinidae |
